# Treatment heterogeneity and the limits of selective closed-loop neural stimulation: a simulation study

**DOI:** 10.64898/2026.12.10.772983

**Authors:** Faraz Shamim, Raziya Akhtar Hussain, Rohan Gurung, Durgadatta Bhattarai

## Abstract

When a closed-loop stimulator detects more events than its budget allows, it must choose which to stimulate. We studied this choice, and the failure of calibrated selective rules after a change in the sensing pathway, in a stochastic Wilson–Cowan-type model and in the Epileptor, simulating paired stimulated and unstimulated continuations of every event. In a confirmatory study with five contrasts fixed in an internally frozen protocol, ranking events by learned benefit rather than learned severity shortened Wilson–Cowan events by 0.055 to 0.127 model seconds, which is small relative to the 0.535 model-second average effect of stimulation; with the a priori Epileptor controller the direction reversed. After a 25 ms sensing delay, a Learn-then-Test abstention gate calibrated under nominal conditions lengthened events by 0.152 model seconds (99% CI 0.019 to 0.286). Two sets of exploratory experiments, each specified before it ran but after the confirmatory results were known, gave three further results. In the Wilson–Cowan model, more than 90% of the variance of benefit lay between parameter regimes, and within regimes learned targeting was equivalent to random selection (difference 0.004, 90% CI −0.004 to 0.012; margin ±0.05). In the Epileptor most of the variance lay within regimes, and with one of the two controllers learned within-regime targeting shortened events relative to within-regime random selection. Assigned target phase and sensing delay changed the sign of the average effect of an amplitude-modulated controller, but pulse trains with delivered input fixed by design were harmful at all eight assigned phases. After a sensing delay, a sequential monitor of delivered input detected a 25 ms delay quickly but rarely detected a 10 ms delay, a monitor of treated outcomes detected both in many streams but only after hundreds of events, and suspending stimulation at an alarm reduced the excess duration; on fresh nominal data every monitor’s false-alarm rate exceeded its calibration target. All evidence is from simulation.

## 1 Introduction

Closed-loop stimulation delivers an intervention when a detector identifies a pathological pattern of neural activity. Closed-loop optogenetic stimulation can shorten spontaneous seizures in mouse models of temporal-lobe epilepsy [1,2] and interrupt thalamocortical seizures after cortical injury [3]. Closed-loop electrical stimulation serves similar aims in rodents [4], and responsive or adaptive stimulation is used in patients [5–7]. Zaaimi and colleagues demonstrated closed-loop optogenetic control of cortical dynamics with excitatory opsins and released the population model on which part of the present study is built [8]; Grosenick and colleagues review the broader field [9].

Stimulation is rarely free. Light delivery heats tissue and can change firing independently of opsin activation [10,11], implanted devices have energy budgets, and continuous stimulation carries side effects that motivate responsive designs [4,6]. When a detector flags more events than the budget allows, the system must decide which to stimulate. An intuitive rule is to prioritize the events predicted to be most severe if left alone. That rule answers a prognostic question (how long will this event last untreated?), whereas allocation depends on a causal one (how much will stimulation shorten it?) [12]. Under a capacity limit, the expected-outcome-optimal rule treats the units with the largest conditional benefit [13–16], and work in marketing and clinical medicine has shown that targeting high-risk units can be inferior to targeting high-benefit units [17–21].

What remains open for neural stimulation is empirical: in a given dynamical system and controller, how is an event’s untreated severity related to its responsiveness, and at what level (between animals or states, or between events in one state) does responsiveness vary? The effect of closed-loop stimulation depends on the phase and state at which it is delivered [22–24]; in models, the success of stimulation depends on the state at delivery [25,26], and feedback delay can turn suppression into amplification [27]. The effectiveness of responsive neurostimulation has been reported to vary with seizure-risk state [28]. These studies ask whether and when to stimulate a detected event. In a targeted, non-systematic search we found no study that asks which detected events should receive stimulation under a budget.

A second question arises once a selective rule is in place. Conformal inference for treatment effects [29], risk-controlling procedures such as Learn-then-Test (LTT) [30,31] and policy learning with abstention [32] can calibrate a rule so that, with stated probability, the events it selects benefit on average. Their guarantees assume that calibration and deployment data are exchangeable. In a closed-loop system the relation between what the sensor reports and what stimulation does can change after calibration, for example through a delay in the sensing pathway. A change in the conditional relation between the observed features and outcomes, without a change in the distribution of the features, is a form of dataset shift that monitoring of the features alone cannot detect [33].

We studied both questions in two models of pathological population activity [34,35]: a stochastic Wilson–Cowan-type excitatory–inhibitory rate model with a phase-targeting feedback controller derived from the model released by Zaaimi et al. [8,36], and the Epileptor [37] in its form in The Virtual Brain (TVB) [38], with two controllers. For every simulated event we generated paired continuations with and without stimulation on common random numbers (Fig. 1), so that each event’s benefit could be estimated directly. The evidence has three tiers that we keep separate throughout: a confirmatory study with five prespecified contrasts, and two sets of exploratory experiments, each specified in its own protocol before it ran but after the confirmatory results were known. We report the confirmatory primary contrasts first and then, in the order of the Results, where the heterogeneity lies and how controller timing shapes the effect (exploratory), how a calibrated rule fails after a sensing delay (confirmatory study, including secondary analyses), and how quickly that failure can be detected (exploratory). All results are properties of the simulated models; none bears directly on biological or clinical efficacy.

**Figure 1.**
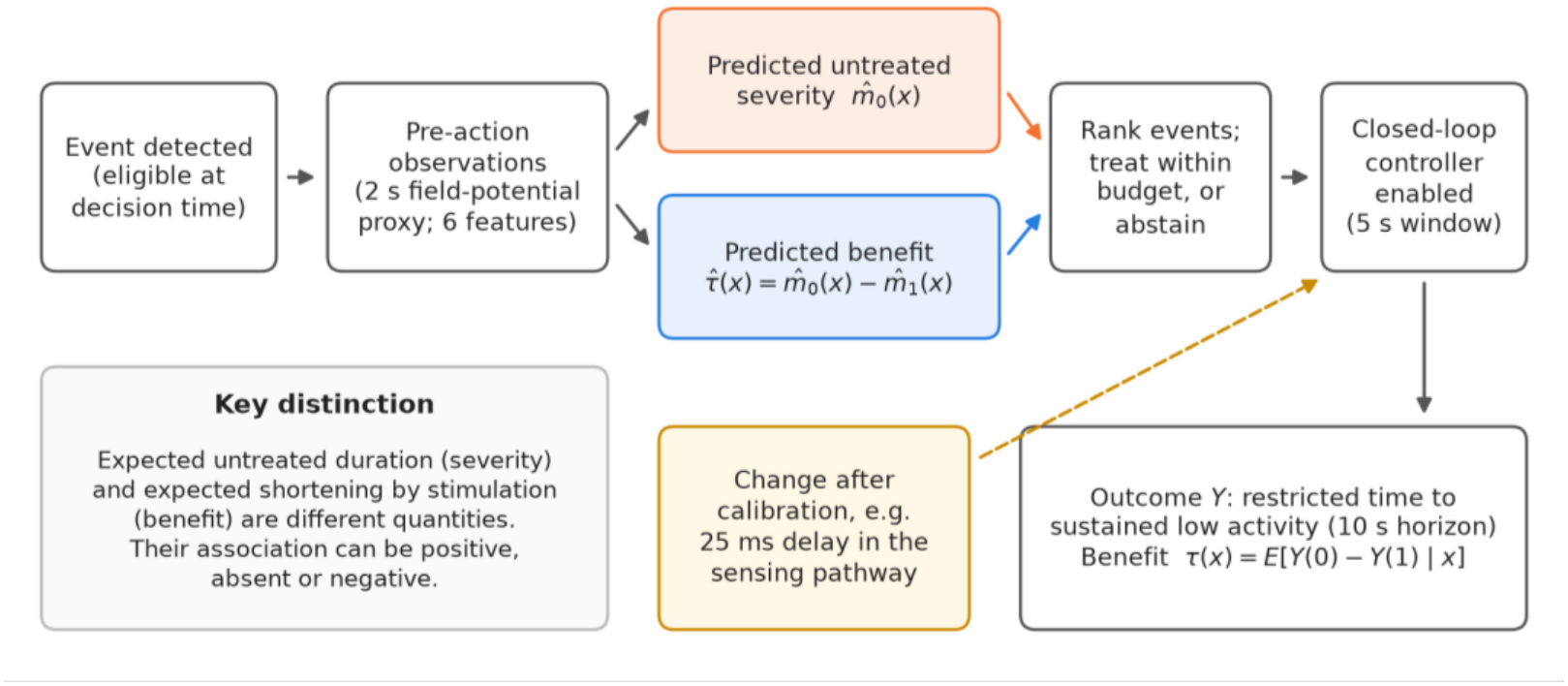
Allocation problem and study design (conceptual schematic; no data). When an event is detected, the system observes 2 s of the field-potential proxy and summarizes it as six features. A learner trained on randomized data predicts the untreated outcome, *m̂*_0_(*x*) (severity), and the benefit of stimulation, τ̂(*x*) = *m̂*_0_(*x*) − *m̂*_1_(*x*). A policy ranks events by one of these scores and stimulates within a budget, or abstains when a calibrated gate does not certify benefit. The outcome *Y* is the restricted time to sustained low activity within 10 s, and benefit is *τ*(*x*) = *E*[*Y*(0) − *Y*(1) ∣ *x*] for the full pre-action state *x*, which the features summarize. Severity and benefit are different quantities whose association can take either sign. The dashed path marks a change after calibration, such as a delay in the sensing pathway, that alters the effect of stimulation.

## 2 Methods

### 2.1 Study design and evidence status

#### Confirmatory study

A protocol (OPTO-V3-EXT-20261116) fixed hypotheses, estimands, five primary contrasts, multiplicity control, seeds, data splits, stopping rules and an Epileptor numerical adequacy gate before any confirmatory run. The evidence for the freeze date comes only from project files under the authors’ control; the protocol was not deposited in a public registry and has no third-party timestamp (Supplementary Note S1). Earlier development versions and four development runs informed the design and are treated as development evidence. We developed the framing around the severity–benefit association after the results were known and label the analyses introduced for it as post hoc. We follow the ADEMP structure for reporting simulation studies [39].

#### Exploratory extensions

After external critiques of earlier versions of this manuscript we ran two sets of simulation experiments. The first (X1–X9) was fixed in protocol OPTO-V4-EXT-20261210, whose SHA-256 digest was embedded in a private Kaggle kernel run on 9 December 2026 at 21:39 UTC. The second (Y1–Y5) was fixed in protocol OPTO-V5-EXT-20261210, registered the same way on 10 December 2026 at 11:39 UTC; it was designed after the first extension’s results were known, and some of its choices (cells, an equivalence margin) used them (Supplementary Note S4). These timestamps are recorded by the platform, but the kernels are private and on the authors’ account, so they are not public registrations. Each protocol designated five key tests, Holm-adjusted within that protocol. Neither extension alters or re-tests P1–P5, and all their results are exploratory.

#### Units of analysis

The inferential unit is a cohort: an independently seeded replication with its own parameter regimes, training, calibration and evaluation data. Study-level estimates are means of cohort-level contrasts. The confirmatory study ran 20 Wilson–Cowan (WC) cohorts and 12 for each Epileptor controller, each with 1024 training, 256 calibration and 256 test parameter regimes contributing four pre-action histories. Parameter regimes are numerical populations, loosely analogous to animals or recording sessions; they are not fitted to any animal.

### 2.2 Simulated systems

#### Wilson–Cowan-type model

The excitatory (*E*) and inhibitory (*I*) population rates follow

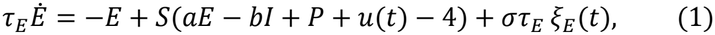

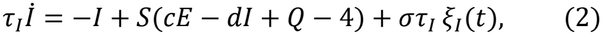

with logistic *S*, *d* = 0, white noise *ξ*, and coupling constants, time constants, external inputs and noise intensity drawn per regime around *a* = 17, *b* = 10, *c* = 40, *τ_E_* = 26.4 ms and *τ_I_* = 12 ms (Supplementary Methods S1). This is a Wilson–Cowan-type rate model without the refractory term of the 1972 equations [36]; the project’s development records state that it reproduces the model code released with Zaaimi et al. [8], and we did not re-verify this. The recorded signal is a field-potential proxy, 0.5*E* − 0.4*I*, high-pass filtered at 5 Hz. The confirmatory controller convolves this signal with a 2001-tap kernel tuned to 20 Hz at a target phase of *π*, rectifies it above a threshold and delivers a non-negative input *u*(*t*) to the excitatory population (gain 3, instantaneous cap 3, integrated-input cap 6 model units) for 5 s. We call it the amplitude controller, because the size of its input follows the filtered signal. Stimulation is phase-targeted excitatory drive, not inhibitory silencing. Detected events are episodes of high population activity with a 20 Hz component; we call them pathological by analogy, not because they reproduce seizure dynamics. The system is integrated by Euler–Maruyama at ℎ = 1 ms [40]; because this step is not converged, we treat the 1 ms map as the defined system and report refined-step replications (Section 3.6).

#### Epileptor

We implemented the six-variable Epileptor in its TVB 2.10 form [37,38,41], with regime-level variation in *x*_0_, *r*, *I*_ext2_, *τ*_2_ and two noise intensities, integrated by stochastic Heun with two sub-steps per controller sample. One controller sample is 0.1 model time units, and 1000 samples are called one second-equivalent (s-eq); s-eq are not physiological seconds and are not comparable with WC model seconds. The controller structure is reused, with actuation entering as an inhibitory current *I*_1_ = −0.1 *u*(*t*). Controller A (target phase *π*) was fixed a priori. Controller B (phase 0) was chosen after a six-cell development scan (Supplementary Results S1) and is reported as secondary.

### 2.3 Events, endpoint and benefit

An event is eligible if, at the decision time (5 s into a simulated history), activity exceeds a threshold (*E* + *I* ≥ 0.1 in WC; *x*_1_ ≥ −0.9 in the Epileptor). The endpoint *Y* is the restricted time, within a 10 s follow-up, until activity stays below that threshold for 251 consecutive samples; shorter is better. It is a model-internal return to a low-activity state, not seizure termination as defined clinically or electrographically. The 10 s horizon truncates most WC events: in the regenerated confirmatory cohorts, 70.6% of untreated futures were still active at 10 s, and 53.6% at 40 s (Section 3.2). The WC endpoint therefore largely records whether an event ends within the horizon, and the measurable benefit of long events is capped. Activity burden (integrated supra-threshold activity), active time and recurrence after the low state were saved for every continuation and are reported descriptively.

For each eligible pre-action history *x* we simulated continuations with the controller never enabled (*Y*(0)) and enabled (*Y*(1)), using identical future noise in both arms. Benefit is *τ*(*x*) = *E*[*Y*(0) − *Y*(1) ∣ *x*], with the expectation over future noise; positive values mean that stimulation shortens the event. Here *x* is the full simulator state, including the regime parameters; learners see only features of the preceding signal. Each test history has two independent banks of paired futures: bank P (32 futures in WC, 16 in the Epileptor) evaluates policies and bank C defines privileged reference rankings. Common random numbers make the paired difference a low-variance estimate of *τ*(*x*); they do not define an individual-level counterfactual in any biological sense.

### 2.4 Learners, rankings and allocation

Learners see six features of the last 2 s before the decision: log RMS amplitude, log total power, relative power in 5–15 Hz and 15–30 Hz, spectral centroid, and 20 ms-lag autocorrelation. Each training history receives one outcome, from an arm assigned with probability 0.5. A T-learner [42] fits *m̂*_0_ and *m̂*_1_ with gradient-boosted trees (GBM; primary) or ridge regression [43,44], a fixed hyperparameter grid and regime-grouped cross-validation. The severity ranking orders events by *m̂*_0_(*x*) and the benefit ranking by τ̂(*x*); both use the same fitted *m̂*_0_. Secondary rankings (S- and DR-learners [45,46], a treated-outcome ranking by −*m̂*_1_, privileged references from bank C and a permuted-assignment control) are described in Supplementary Methods S2. These are standard meta-learners for heterogeneous effects; forest-based and loss-based alternatives exist but were not used [47,48]. Under count matching a policy treats the top half (*q* = 0.5) of eligible test histories; under input matching it treats histories in rank order until the cumulative delivered input reaches half of the always-enable total. Input matching uses each history’s realized input and is a retrospective construction for comparing rankings, not a deployable budget. Delivered input is integrated model input, not optical power, energy or heat. Random allocation of the same fraction is the common comparator [49,50].

### 2.5 Abstention gates and changes after calibration

Gates may treat fewer events than the budget allows: a point gate (τ̂ > 0), a bootstrap gate (10th percentile of τ̂ over 200 regime-resampled refits > 0), isotonic recalibration, a conservative per-arm conformal gate and an LTT gate [31] (Supplementary Methods S3). The LTT gate divides calibration histories into five quantile slices of τ̂ and, from the highest slice down, tests with one-sided *t* tests on regime sums of augmented inverse-probability-weighted pseudo-outcomes whether each slice’s mean benefit is positive, continuing while *p* ≤ 0.10. Under exchangeability, and up to the *t* approximation, the probability that any certified slice has non-positive mean benefit is at most 0.10. The guarantee concerns slice means in the calibration distribution, not individual events or shifted deployments. We also evaluated LTT with a per-event novelty filter (split-conformal Mahalanobis *p* < 0.01 on the six features withholds stimulation) and LTT recertified on 256 labelled regimes from the changed system.

Each WC cohort was evaluated on nine changed populations of 128 test regimes: observation noise, sensing delay of 10 or 25 ms, 10% missing samples, sensor gain 0.75 or 1.25, actuator gain 0.75, increased excitatory input and time constants multiplied by 1.1. The delay is applied to the sensed signal at all times, including before the decision. All gates and learners were frozen from nominal data. A change to sensing or actuation alters the treatment delivered, and hence *Y*(1), but not *Y*(0).

### 2.6 Primary contrasts and statistical analysis

The five primary contrasts (Table 1) were tested with Holm’s procedure [51] at family-wise *α* = 0.05, with two-sided 99% *t* intervals across cohorts and sign-flip *p* values as a check. The protocol fixed a practical scale of 0.25 model s: a contrast whose 99% interval lies within ±0.25 is classified as practically equivalent to zero, one whose interval lies entirely beyond −0.25 as practically relevant, and any other as indeterminate [52,53]. The scale is not derived from physiology; it equals about 47% of the WC average stimulation effect and about the size of the privileged benefit reference gain (0.246 model s), so the WC contrasts were likely to be classified as equivalent by construction. We do not interpret it for the Epileptor, whose units differ. Secondary analyses are descriptive with 95% intervals. P1–P3 describe a learning procedure at a given training size rather than a fixed rule [49]. Three reporting rules depart from the protocol (Supplementary Note S1).

**Table 1.** Prespecified primary contrasts (confirmatory). Each contrast is the first policy minus the second in mean restricted duration, so negative values favour the first policy. Means of cohort contrasts with 99% *t* intervals across cohorts, Monte Carlo standard errors (SE) across cohorts and Holm-adjusted *p* values. Units are model seconds (WC) or second-equivalents (Epileptor, s-eq). Classification follows the protocol’s ±0.25 rule; for P4 the rule is computed but not interpreted.

| ID | Contrast (population, cohorts) | Mean (99% CI) | SE | Holm *p* | Classification |
|---|---|---|---|---|---|
| P1 | Benefit − severity ranking, GBM, 256 training regimes, count-matched (WC, 20) | −0.055 (−0.097, −0.012) | 0.0148 | 0.0031 | equivalent |
| P2 | As P1, input-matched (WC, 20) | −0.127 (−0.165, −0.089) | 0.0134 | 3.7×10<sup>−8</sup> | equivalent |
| P3 | As P1, *n* = 1024 (WC, 20) | −0.123 (−0.150, −0.096) | 0.0095 | 2.9×10<sup>−10</sup> | equivalent |
| P4 | As P1 (Epileptor controller A, 12) | +0.023 (+0.021, +0.025) | 0.0007 | 1.6×10<sup>−11</sup> | not interpreted |
| P5 | LTT gate − never stimulate (WC, 25 ms delay, 20) | +0.152 (+0.019, +0.286) | 0.0467 | 0.0041 | harm; size relative to 0.25 not established |

### 2.7 Exploratory experiments

Both extensions reuse the confirmatory random-number tree, embed the confirmatory simulator unchanged (its package digest is checked when each kernel is built) and add outputs: burden and recurrence at several horizons, delivered input in the first 250, 500 and 1000 ms, and the delivered phase. For the confirmatory settings the extended simulator reproduced the confirmatory branch outcomes bit for bit. Designs, sizes and seeds are in Supplementary Notes S3 and S4.

#### Severity–benefit association and its level

For history-level quantities *u*, *v* we used the symmetric cross-bank covariance Ĉ(*u*, *v*) = 1⁄2 [cov(*u^P^*, *v^C^*) + cov(*u^C^*, *v^P^*)], which estimates the covariance of true history means because Monte Carlo noise is independent between banks. From it we computed the association *κ* = Ĉ(*y*_0_, *τ*), the slope *β* = *κ*/Ĉ(*y*_0_, *y*_0_) and the disattenuated correlation *ρ*, where *y*_0_ is the untreated duration and *τ* = *y*_0_ − *y*_1_. Each covariance was split into a within-regime component *W* (after demeaning within regimes) and a between-regime component *B* = *T* − *W*. The within-regime share of the variance of benefit is *W*(*τ*, *τ*)/*T*(*τ*, *τ*), computed from cohort means; with *n* histories per regime the uncorrected within component is expected to be (*n* − 1)/*n* of its population value, so shares from four histories per regime are biased low by up to a quarter. Horizons of 10, 20 and 40 s were obtained by extending every confirmatory future with new random numbers (X1, 20 regenerated cohorts).

#### Allocation within regimes

A within-regime rule treats, in each regime, the histories whose descending score rank *r* (from 0) satisfies (*r* + 0.5)/*n_r_* < *q*; it is compared with random selection of the same number of histories per regime. A between-regime rule treats whole regimes by mean score. The first extension tested the within-regime learned rule against random with a point-null test (K1; X2, 12 cohorts, 16 histories per regime); a non-rejection there is not evidence of equivalence. The second extension therefore ran a two one-sided tests equivalence analysis [52,53] on 12 fresh WC cohorts (L5; Y5, 64 test regimes × 16 histories), with a margin of ±0.05 model s chosen after the first extension (it equals the convergence tolerance below and about 10% of the average stimulation effect), and repeated the analysis in the Epileptor with both controllers (12 cohorts each; a ±0.01 s-eq margin reported descriptively).

#### Controller timing: assigned phase, delivered phase and phase concentration

We distinguish the *assigned* target phase of the controller (*jπ*/4, *j* = 0, … ,7), the *delivered* phase at which input actually arrived, and the uncertainty of the latter. Delivered phase is the input-weighted circular mean of the Hilbert phase of the band-passed (12–28 Hz) undelayed field, pooled over histories; its resultant length *R* (0 to 1) measures how concentrated delivery was, and a low *R* means a delivered phase that is poorly defined. Variation between cohorts gives the intervals. The first extension crossed assigned phase with gain (1.5, 3, 6) for the amplitude controller in both models and varied the WC sensing delay from 5 to 50 ms (X5, X6; 10 cohorts each). Because the amplitude controller’s input depends on the state, delivered input varied with phase; we therefore regressed *β* on the cosine and sine of delivered phase and on log delivered input across cells within each cohort and tested the phase coefficients jointly across cohorts with Hotelling’s *T*^2^ (K3). Adjustment for input in a regression is not experimental control. The second extension therefore fixed input by design (Y1, 10 cohorts). A pulse controller triggered a 10 ms pulse of amplitude 3 at each local maximum of the same phase detector’s output, with a 25 ms refractory period, until a fixed number of pulses (20 or 40, delivered input 0.6 or 1.2 model units) had been given, with no amplitude gate. Every stimulated history received exactly the intended input. We tested the harmonic dependence of average benefit (L1) and of *β* (L2) on delivered phase across the eight phase cells at 40 pulses.

#### Monitoring after a sensing delay

The first extension scored *batches*: sets of 25 or 100 events drawn with replacement from a cohort’s eligible test histories under a given delay, each event observed in its randomized arm on one future (X5). Six monitors (the confirmatory novelty filter, a feature energy distance, delivered input in the first 250 and 500 ms among treated events, the residual of treated outcomes from the nominal outcome model, and an augmented inverse-probability-weighted effect estimate) alarmed outside the central 95% of 500 nominal batches. The second extension (Y3, 10 cohorts) evaluated monitors as a deployed system would run them: event by event, under a deployed policy that treats events whose learned benefit exceeds a threshold set on calibration data (treated fraction *q* ∈ {0.25,0.5,1}). Each monitor fed a standardized per-event statistic to a CUSUM chart (reference value 0.5) whose threshold was the 95th percentile of the maximum over 500 nominal calibration streams of 1000 events, resampled from 256 calibration regimes per cohort. Monitors were S1, novelty; S2, feature Mahalanobis distance; S3, delivered input in the first 250 ms of treated events; S4, treated-outcome residual; and S5, the error between delivered and intended phase in the first 250 ms. S5 is an idealized baseline: it assumes that the undelayed field can be time-stamped against the stimulation command, which a real system with an unknown sensing delay may not be able to do. Test streams (500 per cohort and scenario, from 1024 fresh test regimes) were nominal (1000 events), abrupt (200 nominal events then 2000 at a 10 or 25 ms delay) or gradual (200 nominal, then 200 events each at 5, 10, 15 and 20 ms, then 1200 at 25 ms). We recorded false alarms, detection and its delay in events, treated events before the alarm, and the cumulative excess duration ∑(*y*_1_ − *y*_0_) over treated post-change events, without monitoring and with all stimulation suspended from the alarm onward.

#### Numerical convergence

Coupled step ladders shared one Brownian path. The first extension repeated the whole pipeline (eligibility, features, learners, evaluation) from 1 to 1/16 ms in WC (X3, 12 cohorts) and from 2 to 16 Heun sub-steps in the Epileptor (X4, 10 cohorts). The second extension ran nine mechanism cells (amplitude controller at three phases and three delays, pulse controller at two phases and one delay) from 1 to 1/16 ms (Y2, 12 cohorts). A quantity converged at a level if the 95% interval of its difference from the finest level lay within ±0.05 model s (WC) or ±0.01 s-eq (Epileptor). Agreement with the finest level does not show that the finest level is itself converged.

#### Audit of the certification rule

For three settings (WC nominal; WC with a 25 ms delay throughout calibration and deployment; Epileptor A) the LTT calibration was repeated on 200 independent calibration sets, and certified slices were checked against near-exact slice benefits from 8192 reference histories (X7).

#### Key tests

Each extension’s five key tests were Holm-adjusted together at family-wise *α* = 0.05 (Table 3). Only these *p* values are multiplicity-adjusted. All confidence intervals in the extensions, including those in Table 3, are marginal 95% *t* intervals across cohorts (90% for the equivalence test) without adjustment, and all other extension results are descriptive.

**Table 2.** Abstention gates in the Wilson–Cowan model (confirmatory study; secondary analyses) (GBM, 256 training regimes, 20 cohorts). Duration change is relative to never stimulating, with 95% *t* intervals; negative values mean shorter events. Harmful counts cohorts whose selected events had negative mean bank-P benefit, out of cohorts that selected any event. Full results for all populations are in Supplementary Table S12.

|  | Nominal |  |  | 25 ms sensing delay |  |  |
| Gate | Coverage | Duration change | Harmful | Coverage | Duration change | Harmful |
|---|---|---|---|---|---|---|
| Always | 1.000 | −0.535 (−0.566, −0.503) | 0/20 | 1.000 | +1.177 (+1.082, +1.272) | 20/20 |
| Point | 0.678 | −0.376 (−0.412, −0.341) | 0/20 | 0.664 | +0.778 (+0.656, +0.901) | 20/20 |
| Bootstrap q10 | 0.184 | −0.129 (−0.164, −0.094) | 0/20 | 0.180 | +0.215 (+0.156, +0.274) | 20/20 |
| Isotonic | 0.774 | −0.427 (−0.503, −0.352) | 0/20 | 0.771 | +0.904 (+0.715, +1.093) | 20/20 |
| LTT | 0.109 | −0.082 (−0.135, −0.028) | 0/8 | 0.104 | +0.152 (+0.055, +0.250) | 8/8 |
| LTT recertified | – | – | – | 0.000 | 0.000 | 0/0 |

**Table 3.** Key tests of the two exploratory extensions. Each extension’s five tests form one Holm family at family-wise *α* = 0.05; only the Holm *p* values are multiplicity-adjusted. Estimates are means of cohort-level statistics with marginal 95% *t* intervals (90% for L5), not adjusted for multiplicity. Durations in model seconds; negative policy contrasts favour the first policy. Both extensions were specified before they ran but after the confirmatory results were known; the second also after the first extension’s results.

| Key | Statistic (experiment, cohorts) | Estimate (marginal CI) | Holm *p* | Rejected |
|---|---|---|---|---|
| *First extension (protocol OPTO-V4-EXT-20261210)* |  |  |  |  |
| K1 | Within-regime learned-benefit rule − within-regime random, *q* = 0.5, 10 s (X2, 12) | +0.0008 (−0.0060, 0.0076) | 0.79 | no |
| K2 | Disattenuated *ρ*(*y*<sub>0</sub>, *τ*) at 40 s (X1, 20) | −0.079 (−0.104, −0.054) | 4.7×10<sup>−6</sup> | yes |
| K3 | Delivered-phase terms in a model of *β* given phase and log input, amplitude controller, Hotelling *T*<sup>2</sup> (X5, 10) | *T*<sup>2</sup> = 479.9; *F*<sub>2,8</sub> = 213.3 | 3.4×10<sup>−7</sup> | yes |
| K4 | Average benefit at 50 ms minus 25 ms delay (X5, 10) | +0.204 (0.175, 0.234) | 2.9×10<sup>−7</sup> | yes |
| K5 | Benefit-per-input threshold rule − calibrated random, budget 50%, 10 s (X1, 20) | −0.073 (−0.089, −0.057) | 6.2×10<sup>−8</sup> | yes |
| *Second extension (protocol OPTO-V5-EXT-20261210)* |  |  |  |  |
| L1 | Delivered-phase terms in average benefit, pulse controller, input fixed at 1.2, Hotelling *T*<sup>2</sup> (Y1, 10) | *T*<sup>2</sup> = 870.7; *F*<sub>2,8</sub> = 387.0 | 4.8×10<sup>−8</sup> | yes |
| L2 | As L1 for the slope *β* (Y1, 10) | *T*<sup>2</sup> = 898.7; *F*<sub>2,8</sub> = 399.4 | 4.8×10<sup>−8</sup> | yes |
| L3 | Average benefit at 25 ms delay, step 1/16 ms (Y2, 12) | −0.434 (−0.503, −0.366) | 5.1×10<sup>−7</sup> | yes |
| L4 | Excess duration with suspension at S4 alarm − without monitoring, *q* = 0.5, abrupt 10 ms (Y3, 10) | −329.9 (−551.2, −108.6) | 0.0082 | yes |
| L5 | Within-regime learned rule − within-regime random, *q* = 0.5; equivalence margin ±0.05 (Y5, 12) | +0.004 (−0.004, 0.012) | 5.5×10<sup>−7</sup> | yes (equivalent) |

### 2.8 Computation and verification

All simulations and analyses ran in private Kaggle CPU kernels (Python 3.13, NumPy/Numba, scikit-learn [44]). Each kernel embeds a hashed copy of the analysis packages and reads earlier outputs only from Kaggle’s read-only input mount. The run registries list one run of each confirmatory kernel and one production run of each extension kernel, with no cohort replacement; two extension kernels were pushed twice with identical source and seeds, and only the second output was used (Supplementary Note S4).

## 3 Results

### 3.1 Confirmatory contrasts

The 20 WC cohorts contained 36,749 eligible training, 9,274 calibration and 9,066 test histories, with no numerical failures. In the nominal test population, mean restricted duration was 8.109 model s with the controller never enabled and 7.574 model s with it always enabled: an average benefit of 0.535 model s (95% CI 0.503 to 0.566). Average benefit was 0.074 s-eq (0.070 to 0.077) with Epileptor controller A and 0.576 s-eq (0.555 to 0.598) with controller B. Stimulation shortened the restricted duration without reducing every measure of activity: in WC, always-on stimulation increased activity burden from 7.688 to 8.320 and the fraction of continuations with recurrence from 0.278 to 0.333 (Supplementary Table S13). Both Epileptor configurations passed the prespecified adequacy gate (Supplementary Results S1).

All five primary null hypotheses were rejected after Holm adjustment (Table 1; Fig. 2). In the WC model, ranking by learned benefit produced shorter events than ranking by learned severity by 0.055 model s with 256 training regimes and count matching (P1), 0.127 model s with input matching (P2), and 0.123 model s with 1024 training regimes (P3). All three 99% intervals lie within the ±0.25 equivalence region. The differences are statistically clear but small relative to the 0.535 model s average effect of stimulation. With Epileptor controller A the direction reversed: severity ranking produced shorter events than benefit ranking by 0.023 s-eq (P4). In that configuration benefit varied little between events and its predictions carried almost no information (benefit ranking 0.002 s-eq better than random; calibration slope 0.005), so P4 shows mainly that benefit could not be learned at this level of heterogeneity. Under a 25 ms sensing delay, the LTT gate calibrated on nominal data lengthened events by 0.152 model s relative to never stimulating (P5). In 12 of the 20 cohorts the gate selected nothing and the contrast was exactly zero, so P5 rests on eight cohorts; the exact sign-flip *p* value of 2/2^8^ = 0.0078 is the smallest attainable with eight nonzero contrasts.

**Figure 2.**
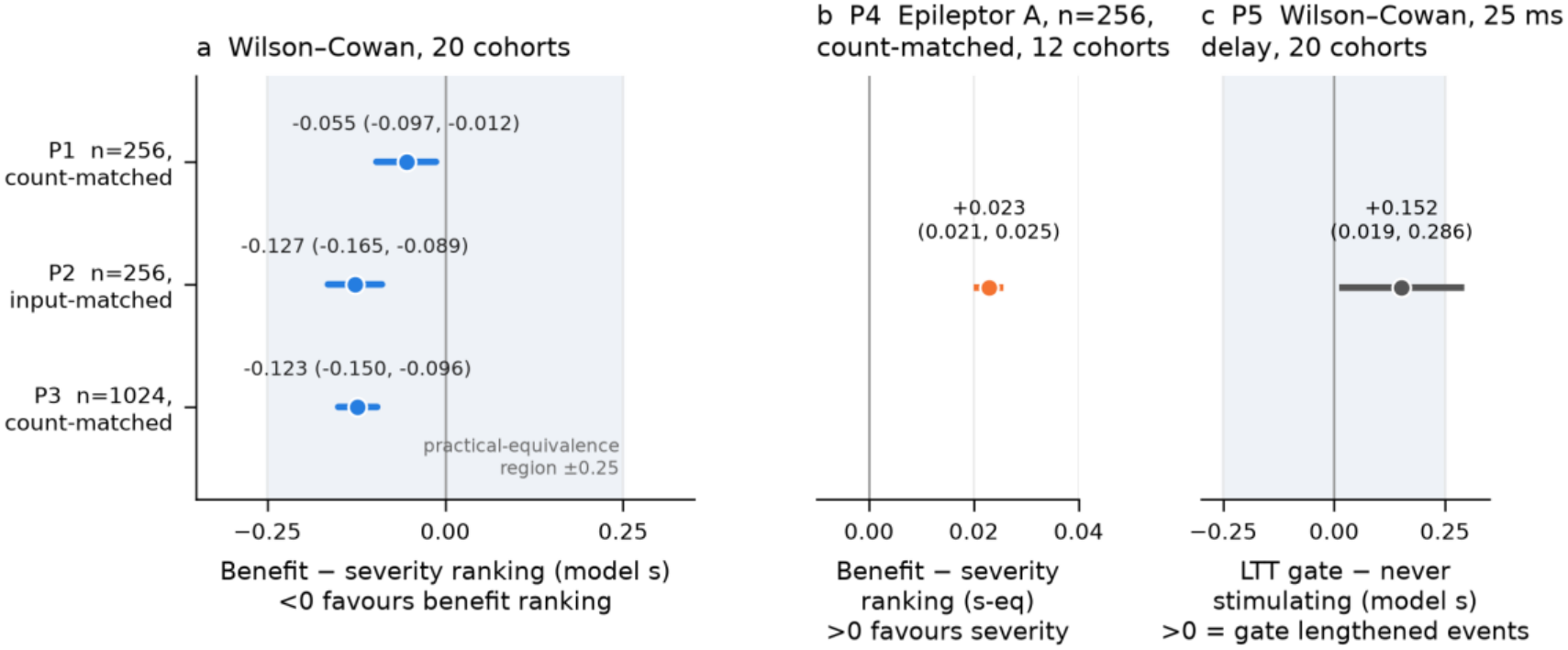
Prespecified primary contrasts (confirmatory). Points are means of cohort-level contrasts and bars are 99% *t* intervals across cohorts; numbers give the mean and interval. (a) Wilson–Cowan model, benefit ranking minus severity ranking in mean restricted duration (negative favours benefit ranking), for 256 training regimes with count matching (P1) or input matching (P2), and 1024 training regimes with count matching (P3). The shaded band is the prespecified ±0.25 model s practical-equivalence region. (b) The same contrast in the Epileptor with a priori controller A (P4), in second-equivalents; positive values favour severity ranking. The equivalence band is omitted because it was defined in WC units. (c) Duration with the Learn-then-Test gate minus duration with stimulation never enabled, in the WC model under a 25 ms sensing delay (P5); positive values mean the gate lengthened events.

Comparisons with random allocation (secondary) help interpret the primary contrasts (Supplementary Fig. S2; Tables S4 and S5). A privileged ranking by estimated untreated duration was worse than random by 0.165 model s (95% CI 0.150 to 0.179) in WC, so within the 10 s horizon the events that would last longest tended to respond least. The same held for Epileptor controller B (−0.147 s-eq), whereas for controller A privileged severity ranking improved on random by 0.027 s-eq. Learned severity rankings showed the same pattern: learned severity ranking was worse than random in WC (−0.032, 95% CI −0.058 to −0.006) and Epileptor B (−0.172), and better in Epileptor A (+0.025). Learned gains were small. Benefit ranking improved on random by 0.023 model s (95% CI 0.0005 to 0.045) at 256 training regimes and 0.076 model s at 1024, against a privileged benefit reference of 0.246 model s; predicted benefit was poorly calibrated (slopes 0.07 and 0.18), and ranking by the predicted treated outcome alone did at least as well in WC (0.053 versus 0.023 at 256 regimes). Outcome–input frontiers, learning curves, the refined-step replication and the Epileptor B allocation results are in Supplementary Results S2 and Supplementary Fig. S3.

### 3.2 Where the heterogeneity lies: between regimes in the Wilson–Cowan model, within regimes in the Epileptor

#### The negative association depends on the horizon

Extending the WC horizon lowered the fraction of untreated futures still active from 0.706 at 10 s to 0.536 at 40 s and raised the average benefit from 0.535 to 1.389 model s (X1). The disattenuated correlation between untreated duration and benefit was −0.127 (95% CI −0.162 to −0.093) at 10 s and −0.079 (−0.104 to −0.054) at 40 s (K2; Fig. 3b). By the protocol’s rules it persisted at 40 s and was attenuated (*ρ*_40_ − *ρ*_10_ = +0.048, 0.020 to 0.077). In fresh cohorts (X2) the 40 s interval included zero (−0.070, −0.155 to 0.015). The privileged severity ranking remained worse than random at 40 s (by 0.267 model s, 0.221 to 0.314), and benefit models fitted to 40 s outcomes beat severity models by 0.253 model s (0.187 to 0.319). Removing histories whose untreated and treated futures were all still active at 10 s made the 10 s correlation positive (+0.054, 0.022 to 0.087); because that analysis conditions on outcomes, it cannot separate truncation from a real difference between long and short events. The size of the association reported in the confirmatory study is therefore specific to the restricted 10 s endpoint and depends substantially on events that outlast the horizon. At 40 s, with less censoring, the correlation is weaker, but severity ranking is still worse than random, so the negative association is not purely a product of the 10 s truncation.

**Figure 3.**
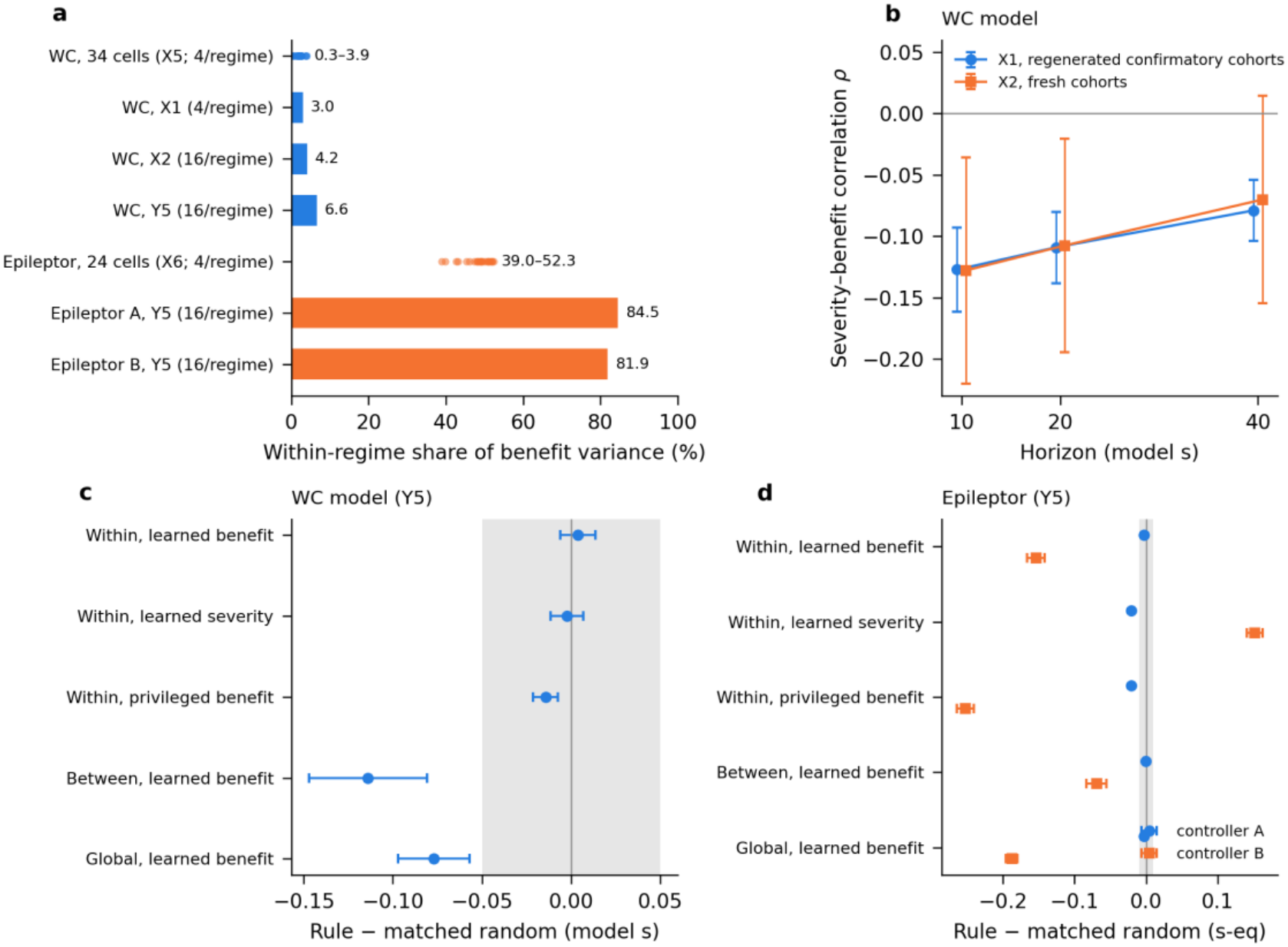
Where heterogeneity in benefit lies (exploratory). (a) Within-regime share of the variance of benefit, *W*(*τ*, *τ*)/*T*(*τ*, *τ*): dots are the phase, gain and delay cells of the first extension (X5, X6; four histories per regime, so shares are biased low by up to a quarter, range printed at right), and bars are the horizon cohorts at 10 s (X1, X2) and the Y5 cohorts (16 histories per regime). (b) Disattenuated correlation between untreated duration and benefit at 10, 20 and 40 s horizons (WC; X1, 20 regenerated cohorts; X2, 12 fresh cohorts). (c, d) Duration under within-regime, between-regime and global allocation rules at *q* = 0.5 minus matched random allocation, for learned benefit, learned severity and privileged benefit scores; negative is better. (c) WC (Y5, 12 cohorts), with the ±0.05 model s equivalence margin shaded; (d) Epileptor controllers A and B (Y5, 12 cohorts each), with the ±0.01 s-eq descriptive margin. Bars are 95% *t* intervals across cohorts.

#### In the Wilson–Cowan model the heterogeneity lies between regimes

Across the 34 phase, gain and delay cells of the first extension, the within-regime share of the variance of benefit was 0.3% to 3.9% (four histories per regime; Fig. 3a). With 16 histories per regime it was 4.2% (X2) and 6.6% (Y5), and 7.9% in X2 at the 40 s horizon (Supplementary Table S20). These shares are not corrected for the downward bias of the within component; multiplying by *n*/(*n* − 1) would raise the Y5 value to about 7.1%. The between-regime covariance of untreated duration and benefit was negative (−0.250, 95% CI −0.342 to −0.158, in Y5), whereas the within-regime covariance was small and positive (+0.055, 0.029 to 0.081): within a regime, events that would last longer benefited slightly more. The learned benefit score carried no detectable information about benefit within regimes (within-regime covariance −0.005, −0.019 to 0.008, against 0.165 in total). The within-regime learned rule did not differ from within-regime random selection in the first extension (K1: +0.0008, −0.0060 to 0.0076; not rejected), and in fresh cohorts it was equivalent to it within ±0.05 model s (L5: +0.004, 90% CI −0.004 to 0.012; *p*_TOST_ < 10^−6^; Fig. 3c). Even a privileged within-regime ranking gained only 0.014 model s (0.007 to 0.021), whereas ranking whole regimes by mean learned benefit beat random by 0.114 model s (0.081 to 0.147). In the tested WC conditions, then, the allocation gains came from choosing between parameter regimes, loosely analogous to choosing between animals or sessions, not between events within a regime. This equivalence holds for the WC model, its feature set and learners, and the 10 s endpoint; it does not show that within-regime targeting is useless in general.

#### In the Epileptor much of the heterogeneity lies within regimes

The within-regime share was 39% to 52% across the 24 Epileptor phase–gain cells (four histories per regime), and 85% (controller A) and 82% (controller B) in the Y5 cohorts with 16 histories per regime. With controller B, the within-regime learned rule shortened events relative to within-regime random selection by 0.154 s-eq (95% CI 0.142 to 0.166), and a privileged within-regime ranking by 0.253; a within-regime severity rule lengthened them by 0.152 (Fig. 3d). With controller A, whose average effect was small (0.075 s-eq), the within-regime learned rule gained 0.003 s-eq (0.002 to 0.005), within the ±0.01 margin. The level at which heterogeneity lies, and hence whether event-level targeting can help, therefore differed between the two models and, in the Epileptor, between controllers.

### 3.3 Controller timing shapes the effect, but delivered phase alone does not set its sign

#### Amplitude controller

Across 24 combinations of assigned phase and gain in the WC model, the amplitude controller shortened events in only five cells, all with assigned phase 3*π*/4 or *π*, and lengthened them in 18, by up to 1.096 model s (Fig. 4a). The severity–benefit slope *β* ranged from −0.073 to +0.532, negative or near zero in the beneficial cells and positive in the harmful ones. Delivered input also varied with phase, from 0.80 to 4.83 model units across the 24 cells; the most harmful cells received the most input, although one harmful cell received less input (0.80) than any beneficial cell. After adjustment for log delivered input in a regression, the delivered-phase coefficients remained jointly significant (K3; Table 3). A 25 ms delay moved the delivered phase from 2.55 to 0.46 rad, the average benefit from +0.539 to −1.078 model s and the delivered input from 1.18 to 3.89 model units (Fig. 4c). The effect of each delay was predicted from the phase cells at its delivered phase with a mean absolute error of 0.098 model s, against 1.427 for a constant prediction, and harm partly recovered from 25 to 50 ms (K4: +0.204 model s). In the Epileptor, benefit also varied with delivered phase (Fig. 4f). With the amplitude controller, phase and delivered input changed together, so these results do not separate them.

**Figure 4.**
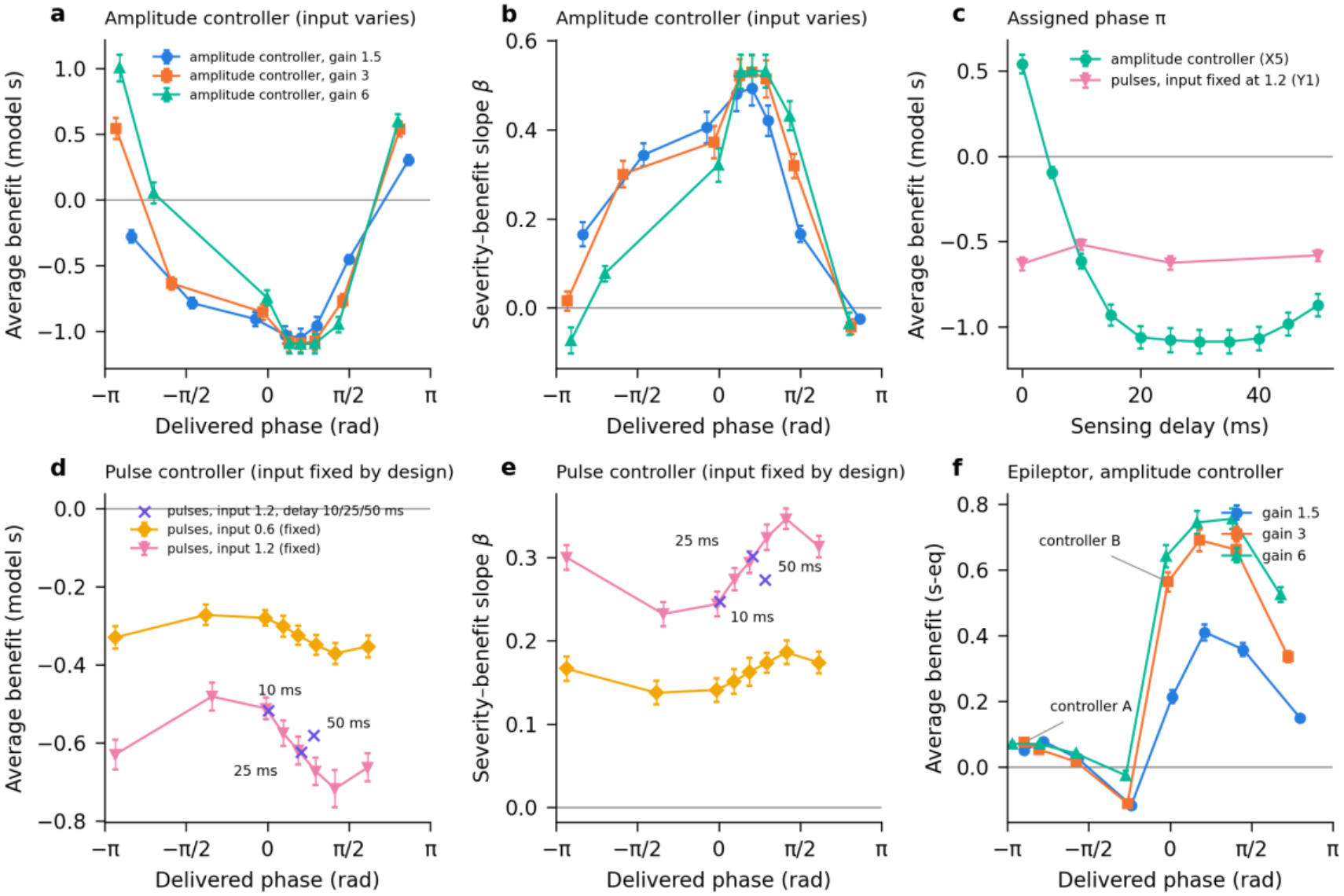
Controller timing (exploratory). (a, b) Amplitude controller in the WC model (X5, 10 cohorts): average benefit (positive means stimulation shortened events) and severity–benefit slope *β* against delivered phase for eight assigned phases at three gains; delivered input varies between cells. (c) Average benefit against sensing delay at the confirmatory phase and gain for the amplitude controller (X5) and the pulse controller (Y1, 40 pulses). (d, e) Pulse controller with delivered input fixed by design (Y1, 10 cohorts): average benefit and *β* against delivered phase for 20 pulses (input 0.6) and 40 pulses (input 1.2); crosses mark 40-pulse cells with 10, 25 and 50 ms sensing delay. The amplitude controller in the same cohorts (input 1.167) had an average benefit of +0.552 model s, above the plotted range. (f) Epileptor amplitude controller (X6, 10 cohorts): average benefit against delivered phase at three gains, with controllers A and B marked. Points are means over cohorts with 95% *t* intervals; delivered phase is the circular mean over cohorts, and its concentration *R* is listed in Supplementary Table S23.

#### Pulse controller with input fixed by design

With delivered input fixed at 1.2 model units, about the same as the beneficial amplitude controller in the same cohorts (1.167), pulse trains lengthened events at every one of the eight assigned phases (Fig. 4d). Average benefit ranged from −0.482 model s (assigned phase 3*π*/4) to −0.718 (3*π*/2); with 20 pulses it ranged from −0.273 to −0.371. The amplitude controller in the same cohorts shortened events by 0.552 model s (0.492 to 0.613). Delivered phase still modulated the size of the harm: the harmonic dependence of average benefit on delivered phase was clear (L1: *T*^2^ = 870.7), but its range across phases was 0.236 model s (0.216 to 0.257), and no phase cell was beneficial. The slope *β* was positive in every pulse cell (0.232 to 0.346) and also varied with phase (L2). That positive slope is what a ceiling would produce: an event already lasting beyond the horizon without stimulation cannot be measurably lengthened by it. Phase concentration varied: *R* ranged from 0.26 to 0.81 across pulse cells, against 0.84 for the amplitude controller, so in the least concentrated cells the delivered phase was poorly defined. A sensing delay changed pulse outcomes much less than amplitude outcomes (10 ms minus no delay: +0.112 model s, 0.095 to 0.129; 25 ms: +0.005, −0.004 to 0.015), and the phase cells predicted the delay cells better than a constant (mean absolute error 0.034 versus 0.058 model s).

Together, these results indicate that in the WC model the beneficial effect of the confirmatory controller is not a property of delivered phase or delivered amount alone. At matched input and similar delivered phase, the state-dependent amplitude controller helped and the fixed pulse train harmed. The large sign changes with assigned phase and delay occurred in a controller whose input grew with the state, and phase at fixed input changed only the size of the harm. We did not test which property of the amplitude controller’s input (its timing relative to the event, its dependence on the state, or its waveform) is responsible.

#### The timing effects survive finer integration steps

At 1/16 ms the average benefit under a 25 ms delay was −0.434 model s (−0.503 to −0.366; L3), against +0.657 without delay; the delay contrast shrank from −1.586 model s at 1 ms to −1.091 (−1.196 to −0.986) at 1/16 ms but kept its sign. The contrast between the most beneficial and a harmful amplitude cell was 2.105 model s at 1 ms and 1.899 at 1/16 ms, and both pulse cells remained harmful at 1/16 ms (−0.270 and −0.253 model s).

### 3.4 A calibrated abstention gate fails after a sensing delay

In the nominal WC test population, the LTT gate certified on average 0.55 of five slices, only 8 of 20 cohorts treated any events, and coverage was 10.9% (Fig. 5a; Table 2). None of the eight selecting cohorts had a net-harmful selected set; this check has little power (two-sided 95% Clopper–Pearson upper bound 0.168 for 0 of 20 [54]) and uses estimated test-set means rather than the calibration slice means to which the guarantee refers. The gates gave up most of the benefit of stimulation: durations fell by 0.535 model s with always-on stimulation, 0.376 with the point gate, 0.129 with the bootstrap gate and 0.082 with LTT; the conformal gate abstained on every event. Epileptor results are in Supplementary Results S3.

**Figure 5.**
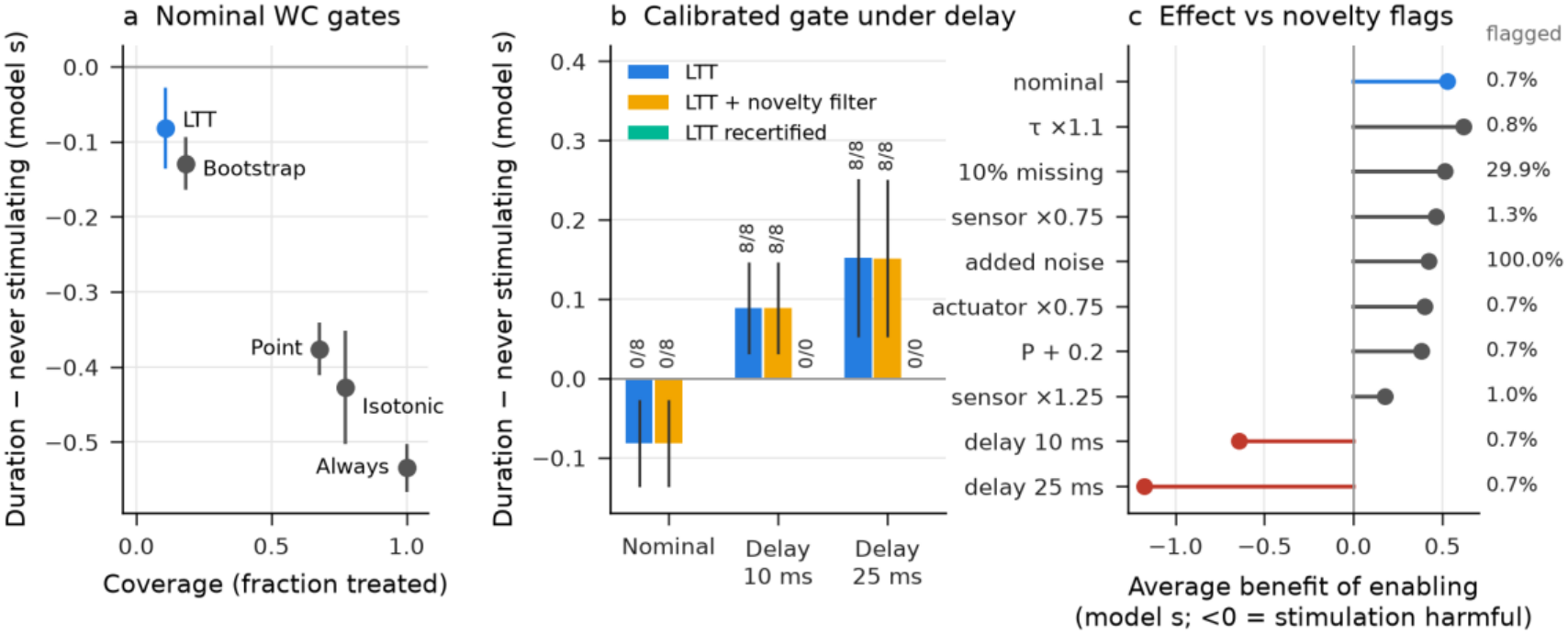
Calibrated abstention under nominal conditions and after a change in the sensing pathway (confirmatory study; secondary analyses) (Wilson–Cowan model, GBM, 256 training regimes, 20 cohorts). (a) Duration relative to never stimulating against coverage (fraction of eligible events treated) for each gate under nominal conditions; bars are 95% *t* intervals across cohorts. (b) Duration relative to never stimulating for the LTT gate, LTT with a novelty filter and LTT recertified on labelled delayed data, under nominal conditions and 10 or 25 ms sensing delay. Numbers above bars give cohorts with a net-harmful selected set over cohorts that selected any event; 0/0 means the gate selected nothing. (c) Average benefit of always stimulating (never minus always duration) in each population, with the percentage of histories flagged by the novelty filter at right. “Nominal” is the size-matched nominal subsample.

A sensing delay made stimulation harmful on average: average benefit fell from +0.535 model s to −0.644 at 10 ms and −1.177 at 25 ms (Fig. 5c). The gates, calibrated on nominal data, kept treating their highest-ranked events. LTT coverage barely changed (0.104 at 25 ms), every LTT cohort that selected events had a net-harmful selected set (8 of 8 at both delays), and the point and bootstrap gates had net-harmful selections in all 20 cohorts. Benefit ranking also became worse than severity ranking under delay (+0.337 model s, 95% CI 0.267 to 0.406, at 25 ms).

The novelty filter flagged 0.71% of histories under the 25 ms delay, against 0.73% in the size-matched nominal population, although it flagged all histories with added observation noise. The six features summarize a 2 s window and are nearly unchanged by a 25 ms time shift of a stationary signal. In this simulation, therefore, the monitors of pre-stimulation features that we tested (this novelty filter, and the feature monitors in Section 3.5) did not detect the delay beyond what their false-alarm rates would produce; its consequences became observable only once stimulation started, in delivered input and in treated outcomes. Recertifying LTT on labelled data from the delayed system certified no slice in any cohort, so the recertified gate abstained completely. Failing to certify benefit is not the same as detecting harm: the same result would follow if stimulation had merely become ineffective [55]. Net-harmful selections also occurred, usually in a minority of cohorts, under changes that left average benefit positive, most often a 25% increase in sensor gain (LTT 3 of 7 selecting cohorts; Supplementary Table S12).

### 3.5 Detecting the failure after deployment

#### Batches

In batches of 100 randomized events, the novelty filter and the feature energy distance alarmed at about their 5% false-alarm rate under every delay (25 ms: 1.7% and 5.1%; Fig. 6a). Delivered input in the first 250 or 500 ms detected delays of 15 ms or more almost always (25 ms: 100%) but barely detected a 10 ms delay (9.8% and 7.7%), at which stimulation was already harmful. The treated-outcome residual detected the 10 ms delay in 79% of batches (66.8 to 91.7%) and the 25 ms delay in 98%; with batches of 25 events it detected the 10 ms delay in only 27%.

**Figure 6.**
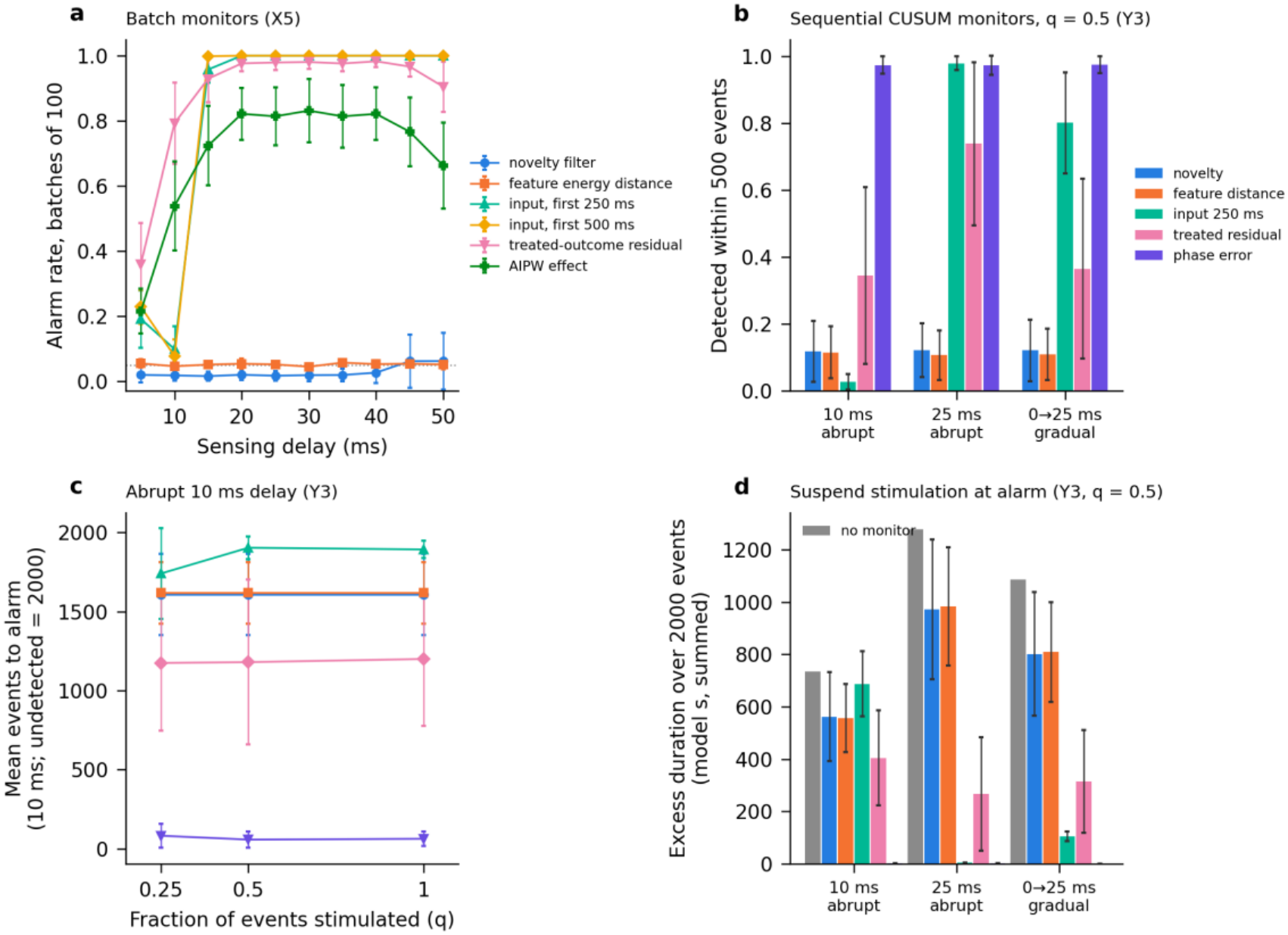
Detecting a sensing delay after deployment (exploratory; WC model). (a) Alarm rate in batches of 100 randomized events against sensing delay for six batch monitors with limits set at a 5% false-alarm rate (dotted line) from nominal batches (X5, 10 cohorts). (b) Fraction of sequential streams in which each CUSUM monitor alarmed within 500 events after the change, for abrupt 10 and 25 ms delays and gradual drift (policy treating half of events; Y3, 10 cohorts); nominal false-alarm rates are given in the text and Supplementary Table S24. S5 is an idealized baseline that assumes the undelayed field can be time-stamped. (c) Mean detection delay in events (undetected streams counted as 2000) against the treated fraction *q* for the abrupt 10 ms delay. (d) Cumulative excess duration over 2000 post-change events (model seconds summed over treated events, per stream) without monitoring and with all stimulation suspended from each monitor’s alarm onward; colours follow (b), grey bars show no monitoring, and the S5 bars are close to zero. Bars are 95% *t* intervals across cohorts.

#### Sequential monitoring under a deployed policy

Under the policy treating half of events, the feature monitors (S1, S2) alarmed in about a third of delayed streams whatever the delay, against about a quarter of nominal streams of half the length, so their alarms are consistent with false alarms (Fig. 6b; Supplementary Table S24). The input monitor (S3) detected an abrupt 25 ms delay in 97.8% of streams within 500 events, with a median delay of 6.4 events after the change, but detected an abrupt 10 ms delay in only 8.8% of streams over 2000 events. Under the gradual drift it alarmed within 500 events in 80% of streams, typically once the delay reached 15 ms (median 453 events). The treated-outcome residual (S4) detected an abrupt 10 ms delay in 55.7% of streams (34.4% within 500 events; median 687 events among detected streams), and the abrupt 25 ms delay in 90.2% (median 327 events). The idealized phase-error monitor (S5) detected every scenario in about 97% of streams within a median of 3 to 12 events.

Over 2000 post-change events at a 10 ms delay, the policy without monitoring accumulated 734.7 model s of excess duration per stream. Suspending all stimulation at an S4 alarm reduced this by 329.9 model s (95% CI 108.6 to 551.2; L4) to 404.8, and at an S5 alarm to 2.0 (Fig. 6d). For the 25 ms delay, suspension at an S3 alarm reduced 1278.6 model s to 5.0. Treating fewer events reduced harm roughly in proportion to the treated fraction but did not speed detection in events: with *q* = 0.25, harm without monitoring was 442.7 model s and S4 detected the 10 ms delay in 60.6% of streams with a similar median delay (682 events) (Fig. 6c).

The monitors were not well calibrated on fresh data. Their thresholds were set for a 5% false-alarm probability over 1000 nominal events, but on nominal test streams the observed probability was 7.3% for S4, 11.4% for S3, 12.1% for S5, and 24% and 25% for the two feature monitors. Calibration streams resampled 256 calibration regimes per cohort, which probably understates the variability of fresh regimes. A false alarm that suspends stimulation forgoes benefit: 12.9 model s per stream for S4 and 43.7 for S1, against 339.6 model s of benefit per stream under nominal conditions. These monitors are simulated detectors with stated operating characteristics, not a validated safety system.

### 3.6 Robustness

#### Numerical convergence

The WC model is not step-converged at the confirmatory 1 ms step (Supplementary Fig. S5; Tables S15 and S25). Relative to 1/16 ms, the 1 ms system had a lower average benefit (0.508 versus 0.636 model s), a shorter untreated duration (8.31 versus 9.31 model s) and a smaller learned-benefit advantage over severity ranking (−0.054 versus −0.136). On the mechanism ladder, average benefit in the confirmatory cell met the ±0.05 model s criterion against 1/16 ms from 1/4 ms, and in most other cells from 1/8 ms; under the 25 ms delay and at the harmful phase it met it only at 1/16 ms, and the untreated duration met it at no coarser level. Eligibility at different levels agreed for 81.8% of histories. Every contrast kept its sign at every level, and the differences ran in the direction of larger effects at finer steps. In the Epileptor, the average benefit and privileged contrasts met the criterion at the confirmatory two sub-steps for both controllers, as did the learned ranking contrast for controller A; for controller B it did not at any level tested, although its differences were small (−0.019 s-eq at two sub-steps).

#### Observed certification error remained below the nominal level in the tested settings

Across 200 calibration draws per setting, the certification rule never certified a slice whose true benefit was not positive in the nominal WC setting or in Epileptor A (0/200; Clopper–Pearson upper bound 1.8%). With a 25 ms delay present during both calibration and deployment it erred in 2 of 200 draws (1.0%, 0.1 to 3.6%). Variants that ignored regime clustering, used sign-flip tests or fixed slice edges from training scores gave the same or lower error rates (Supplementary Table S16). The rule was conservative: in the nominal WC setting it certified any slice in only 35.5% of draws. These results concern three exchangeable settings and do not prove that the procedure is sound in general; they are consistent with attributing the P5 failure to the change after calibration.

#### Endpoints and a prospective budget

Rankings that optimized duration or recurrence worsened the other, and a prospective rule ranking by predicted benefit per unit of predicted input kept to a budget set on calibration data and beat budget-matched random treatment (K5: −0.073 model s) but not a threshold on benefit alone (Supplementary Results S4; Tables S17 and S18). Regenerating the confirmatory cohorts reproduced all 9,066 eligible test histories bit for bit, and a second implementation of the WC task written from the specification matched 97.5% to 100% of branch durations (Supplementary Note S3).

## 4 Discussion

We asked when heterogeneity in the response to stimulation justifies prioritizing events by predicted benefit rather than predicted severity, and how calibrated selective rules behave when the sensing–actuation relation changes. In the confirmatory study, including its secondary comparisons with random allocation, the answer to the first question depended on the configuration. Where severity and responsiveness were negatively associated (WC, Epileptor B), severity ranking did worse than random and benefit ranking better; where they were positively associated (Epileptor A), the reverse held. In WC and with Epileptor controller A the learned gains were small relative to the effect of stimulation; with the development-selected controller B, benefit ranking improved on random by 0.146 s-eq at 256 training regimes, against an average effect of 0.576 s-eq (Supplementary Results S2). For the second question, a gate calibrated to control, approximately and under exchangeability, the rate of certifying non-beneficial slices kept stimulating after a sensing delay made stimulation harmful, and a feature-based novelty filter did not detect it.

### The level of heterogeneity determines what targeting can do

The exploratory experiments locate the WC heterogeneity between parameter regimes. Within a regime, the learned score carried no detectable information about benefit, and learned within-regime targeting was equivalent to random selection within a narrow margin. In this model the confirmatory allocation gains came from choosing between simulated systems, loosely analogous to choosing between animals or sessions; if real animals differ in the same way, an experimenter working within one animal could not exploit this source of gain. The Epileptor shows that this is not general: there, most of the variance of benefit lay within regimes, and with controller B learned within-regime targeting captured most of the privileged within-regime gain (0.154 of 0.253 s-eq). Whether event-level targeting is worthwhile therefore cannot be assumed: in these two models it depended on the model and controller. In an experimental preparation it could be estimated directly, by randomizing stimulation across detected events within animals and partitioning the variance of benefit within and between animals, provided that enough events per animal can be randomized: with few events per animal the within-animal component is biased downward, as it was here with four histories per regime. Such an analysis would indicate which kind of targeting could gain anything.

### Controller timing matters, but not through delivered phase alone

The first extension suggested that delivered phase governs the sign of the effect and of the association, with delivered input adjusted for in a regression. Fixing input by design did not support that reading. Pulse trains with the same total input as the beneficial amplitude controller were harmful at every phase; phase changed the size of the harm by about a third but never its sign. Of the two controllers tested, the large sign reversals with assigned phase and delay occurred only in the amplitude controller, whose input depends on the state, and they persisted at finer integration steps. The results are consistent with the benefit of the confirmatory controller depending on how its input is distributed over the event, not only on where it lands in the cycle. They also illustrate what regression adjustment for delivered input can and cannot show: the phase dependence of the severity–benefit slope that remained after adjustment (K3) was confirmed at fixed input (L2), but the sign changes that accompanied it in the amplitude controller were not, because at fixed input the slope was positive at every phase. The positive severity–benefit slope in harmful cells is consistent with a ceiling effect of the 10 s horizon, and the horizon also limits how far the association in the confirmatory study can be generalized. Earlier modelling has shown that feedback delay can turn suppression into amplification [27]; our results add that, in this model, the same delivered phase can help or harm depending on how the controller delivers its input.

### Calibration, monitoring and what each protects against

The LTT gate behaved consistently with its guarantee: no net-harmful selections were observed under nominal conditions, at a large cost in coverage, and the guarantee gave no protection after the change. The audit found observed error below the nominal level in the three exchangeable settings tested, which is consistent with attributing P5 to the change after calibration rather than to the procedure. The sensing delay is a concrete closed-loop instance of conditional shift [33]: it changes when stimulation lands, reverses its average effect and leaves the pre-stimulation features almost unchanged. Sequential monitors of delivered input and treated outcomes could detect it, and suspending stimulation at the alarm reduced the accumulated harm, but their performance depended on what the change did. An input monitor was fast when the delay altered the delivered input (25 ms) and nearly blind when it did not (10 ms); an outcome monitor detected both but needed hundreds of events; and an idealized monitor of the error between delivered and intended phase, which a deployed system could build only if it could measure its own sensing latency, detected the change within a few events. On fresh nominal data every monitor exceeded its false-alarm target, so the thresholds would need recalibration on more diverse data. A fixed sensing latency can in principle be measured when a system is installed; changes that are harder to measure, such as the shifts in sensor gain that also produced net-harmful selections here (Supplementary Table S12), may matter more in practice. We simulated such shifts only as fixed alterations, not as drifts. Continued randomization of a small fraction of events during deployment would allow outcome monitoring and periodic recertification; in animal or clinical use, withholding or delivering stimulation at random would itself need ethical justification and approval.

### Limitations

All evidence comes from two simulated models; neither was fitted to recordings, parameter regimes are numerical populations rather than animals, and model seconds and second-equivalents are not physiological time. Actuation is an abstract input, not an opsin or light model. Public recordings of closed-loop stimulation could constrain model assumptions such as the distribution of event durations or the phase response, but an earlier audit found no accessible dataset with randomized event-level stimulation, and we did not repeat it; no external validation was attempted. The WC model is not step-converged at 1 ms, and agreement between the two finest steps does not establish convergence of the finest. The endpoint is a restricted model-internal return to low activity; the 10 s horizon truncated most WC continuations, the severity–benefit association depends on it, and stimulation that shortened events increased integrated activity and recurrence. Controller B was chosen using development data. The equivalence result concerns one model, feature set, learner family and endpoint, with a margin chosen after the first extension. The pulse controller is one alternative waveform; it fixes total input but differs from the amplitude controller in more than one respect. The monitor scenarios are a single change type at a few magnitudes; their thresholds did not hold their nominal false-alarm rate on fresh data, and S5 assumes a measurement that may be unavailable. The LTT guarantee is approximate and concerns slice means; P5 rests on eight selecting cohorts. The severity–benefit framing, the treated-outcome comparison, the secondary outcomes and every extension experiment were developed after the confirmatory results were known; the extension protocols are timestamped only by private kernel runs, and the confirmatory protocol by none. All verification, including a second implementation of the WC task, was internal.

## 5 Conclusions

In two simulated models of pathological population activity, whether stimulation should be directed to the most severe events depended on the system and the controller, and, except with the development-selected Epileptor controller B, learned benefit ranking gained little relative to the effect of stimulation. A calibrated abstention gate avoided net-harmful selections under nominal conditions while treating few events, and failed under a sensing delay that the pre-stimulation features it used did not reveal. Exploratory experiments identified evidence consistent with three explanations: in the Wilson–Cowan model the heterogeneity lay between parameter regimes rather than between events, whereas in the Epileptor it lay largely within them; the effect of stimulation depended on controller timing and on how the input was delivered, not on delivered phase alone; and monitors of delivered input or treated outcomes, unlike monitors of pre-stimulation features, could detect a harmful sensing delay, at a cost in false alarms and delay. These results motivate within-animal randomized estimation of stimulation benefit and of its within- and between-animal variance, measurement of delivered input and timing, and, where it can be ethically justified, continued randomization for monitoring in closed-loop experiments. They do not justify deploying any allocation or monitoring rule, and they make no claim about biological or clinical efficacy.

## Declarations

### Ethics

No animals, human participants or human data were used. All results come from computer simulation.

### Data and code availability

Simulation and analysis code, the frozen protocol and deviations record, kernel receipts, per-cohort result tables, the results ledger, verification outputs and figure data are available at https://github.com/faraz-shamim/closed-loop-optogenetics.

