## Supplementary files for "Treatment heterogeneity and the limits of selective closed-loop neural stimulation: a simulation study"


#### Supplementary Methods

##### Methods S1. Simulated systems

**Wilson–Cowan-type model.** With $S(v) = 1/(1 + e^{-v})$, the rates evolve as

$$\tau_E \dot{E} = -E + S(aE - bI + P + u(t) - 4) + \sigma\tau_E\, \xi_E(t),$$

$$\tau_I \dot{I} = -I + S(cE - dI + Q - 4) + \sigma\tau_I\, \xi_I(t).$$

Per regime, $a = 17(1 + \epsilon_1)$, $b = 10(1 + \epsilon_2)$, $c = 40(1 + \epsilon_3)$, $d = 0$, $\tau_E = 26.4\,\text{ms}(1 + \epsilon_4)$ and $\tau_I = 12\,\text{ms}(1 + \epsilon_5)$ with $\epsilon_i \sim U(-0.1,0.1)$; $P \sim -0.3 + U(-0.5,0.5)$, $Q \sim -15 + U(-0.5,0.5)$ and $\sigma \sim U(0.15,0.25)$. Integration is Euler–Maruyama at $h = 1$ ms [1]. The model omits the refractory factor and the $S(0)$ offset of the original Wilson–Cowan equations and has no inhibitory self-coupling, so we call it Wilson–Cowan-type. The project’s development records state that the update reproduces the model code released with Zaaimi et al. [2]; the engine-parity check (D0) compares the V3 engine with the project’s own V2 code, not with the original release.

The observed signal is a field-potential proxy $0.5E - 0.4I$, high-pass filtered (fourth-order Butterworth, 5 Hz) and sampled at 1 kHz. The controller convolves the sensed signal with a mean-centred 2001-tap kernel $\cos(2\pi \cdot 20\,t - \varphi)\,e^{25t}$ ($t \leq 0$, $\varphi = \pi$), outputs $3\max(\cdot -0.7,0)$ capped at 3 per step, and stops when integrated input reaches 6 model units or 5 s after enabling. The input is added to the excitatory population.

**Epileptor.** The right-hand side follows the six-variable TVB 2.10 Epileptor ($x_1, y_1, z, x_2, y_2, g$; $a = 1$, $b = 3$, $c = 1$, $d = 5$, $I_{\text{ext1}} = 3.1$, $aa = 6$, $bb = 2$, slope 0) [3,4]. Per regime, $x_0 \sim U(-1.8,-1.4)$, $r = 0.00035\,U(0.8,1.25)$, $I_{\text{ext2}} = 0.45(1 \pm 0.1)$ and $\tau_2 = 10(1 \pm 0.1)$, with additive noise on $x_1, y_1$ and on $x_2, y_2$ (intensities $\sim U(0.01,0.03)$) and none on $z$ or $g$. Integration is stochastic Heun with two sub-steps per controller sample of 0.1 time units; 1000 samples are one second-equivalent. The derivative implementation agreed with installed TVB to $1.8 \times 10^{-15}$ (development). Actuation is $I_1 = -0.1\,u(t)$. The field-potential proxy is scaled by a constant fixed in development (6.75) so that its amplitude matches the WC feature range.

**Eligibility and endpoint.** WC: eligible if $E + I \geq 0.1$ at the decision; the endpoint is the restricted time (horizon 10 s) until $E + I < 0.1$ for 251 consecutive 1 ms samples. Epileptor: eligible if $x_1 \geq -0.9$; endpoint is the time until $x_1 < -0.9$ for 251 consecutive samples. Events not meeting the criterion by the horizon are assigned the horizon (right-censoring). The confirmatory outputs do not tabulate censoring. In WC development run D1, which used the confirmatory WC configuration (never 8.09, always 7.55, average benefit 0.539 model s), 70.4% of untreated and 65.0% of treated continuations were censored, and 66.5% of paired futures had identical outcomes in both arms (`results/dev-d1/d1/D1_RESULT.json`, field `opportunity`). In the same run the cross-bank estimate of the correlation between untreated duration and benefit was −0.112 (field `true_corr_mu0_tau`), 16.2% of histories had a negative bank-C benefit estimate, and the cross-bank estimate of the between-regime variance of benefit (0.716, covariance of regime means) was at least as large as that of the total variance across histories (0.661). Nearly all of the estimated heterogeneity in benefit therefore lay between parameter regimes rather than between histories within a regime. The two estimates weight histories differently and are noisy, so this is indicative only. In the Epileptor development scan 3.2% of untreated continuations were censored (`epi_controller_scan.csv`, field `cens0`).

**Secondary outcomes.** Saved for every continuation but not named in the protocol. Burden is the trapezoidal integral over the follow-up of $\max(E + I - 0.1, 0)$ (WC) or $\max(x_1 + 0.9, 0)$ (Epileptor); active time is the time with activity above the threshold; recurrence is 1 if activity rose above the threshold after the endpoint criterion had been met. All three are reported descriptively (Table S13).

**Design sizes.** WC: 20 cohorts, each with 1024 training, 256 calibration and 256 test regimes and four histories per regime; 32 + 32 paired futures (banks P and C) per test history. Each changed population used 128 test regimes with 16 + 16 futures, plus 256 labelled calibration regimes for recertification. Epileptor: 12 cohorts per controller with the same regime counts and 16 + 16 futures. Refined-step WC (C4): 8 cohorts at sub-step 4 (0.25 ms). Training-size analyses use the first 64, 256 or 1024 training regimes.

**Changes after calibration.** All changes reuse the cohort’s random-number streams. Sensing and actuation changes alter only the stimulated arm, $Y(1)$; with the controller never enabled the sensed signal does not affect the dynamics, so $Y(0)$ is identical to the nominal subsample (8.131 model s in every sensing or actuation population). The sensing delay shifts the sensed signal at every time step (the controller and the pre-action observations both see $m_t = g_s\,\mathrm{raw}_{t-\Delta}$). Missing samples are set to missing and ignored by the features; noise is added to the observation; sensor and actuator gains multiply the sensed signal and the delivered input; $P$ and the time constants are changed in the simulator.

### Methods S2. Features and learners

The six features use the last 2 s of the proxy before the decision: log RMS; log total power; relative power in $[0.25, 0.75]f_0$ and $[0.75, 1.5]f_0$ (5–15 and 15–30 Hz at the design frequency $f_0 = 20$ Hz); spectral centroid; and autocorrelation at lag $0.4/f_0$ (20 ms), using Welch spectra. Seven controller-aware features were evaluated in development and excluded. Every regression uses the same routine: standardization, a fixed grid (ridge $\alpha \in \{0.1, 1, 10, 100\}$; histogram gradient boosting with learning rate $\in \{0.03, 0.1\}$, depth $\in \{2, 3\}$, iterations $\in \{100, 300\}$, minimum leaf 20, L2 penalty 1, 64 bins, no early stopping) and selection by regime-grouped four-fold cross-validation on regime-averaged squared error [5,6]. The S-learner fits one model of the outcome on features, assignment and their interactions and contrasts its predictions at $A = 1$ and $A = 0$. The DR-learner regresses AIPW pseudo-outcomes (below) on features. The label-matched prognosis is trained on the bank-C mean untreated outcome, which is never observed in a real experiment, and is therefore privileged. The permuted control shuffles assignment labels within the training set. The V2 specification compares a ridge S-learner with interaction terms against a random-forest prognosis (100 trees, depth 3, minimum leaf 10).

### Methods S3. Allocation, frontiers and gates

**Allocation.** For count matching at fraction $q$, the top $\lfloor qN \rfloor$ of $N$ eligible test histories are treated and evaluated with bank-P means. For input matching, histories are treated in rank order, accumulating each history’s bank-P mean delivered input under treatment, until the total reaches $q$ times the always-enable total; the boundary history is weighted by the remaining fraction. Frontiers repeat this for 101 equally spaced fractions. Random allocation is evaluated analytically as the expected outcome under random treatment of the same fraction. Privileged references rank by bank-C mean benefit, bank-C mean untreated duration, its inverse, or bank-C benefit per unit delivered input.

**AIPW pseudo-outcome.** With known propensity 0.5 and outcome models fitted on the training split, $\psi = \hat{m}_0 - \hat{m}_1 + (1 - A)(Y - \hat{m}_0)/0.5 - A(Y - \hat{m}_1)/0.5$, so that $E[\psi \mid X] = \tau(X)$ for fixed $\hat{m}$.

**Gates.** Point: treat if $\hat{\tau} > 0$. Bootstrap: treat if the 10th percentile of $\hat{\tau}$ over 200 regime-resampled refits exceeds 0. Isotonic: treat if an isotonic regression of $\psi$ on $\hat{\tau}$ in the calibration split predicts a positive value. Conformal: with $q_a$ the $\lceil 0.9(n_a + 1) \rceil$-th smallest absolute calibration residual of $\hat{m}_a$ among calibration histories with $A = a$, treat if $(\hat{m}_0 - q_0) - (\hat{m}_1 + q_1) > 0$. Each per-arm interval has marginal coverage at least 0.9, so both hold jointly with probability at least 0.8 by the union bound. This construction is more conservative than, and differs from, the weighted conformal counterfactual intervals of Lei and Candès [7]; in this study it abstained on every event. LTT: (1) partition calibration histories into five quantile slices of $\hat{\tau}$; (2) for slice $j$ from the top, compute per-regime sums of $\psi$ over histories in the slice (zero for regimes without such histories) and a one-sided $t$ test of a positive mean with $n_{\mathrm{reg}} - 1$ degrees of freedom; (3) continue while $p \leq 0.10$; (4) treat test histories with $\hat{\tau}$ at or above the lower edge of the last certified slice. This is a fixed-sequence instance of Learn-then-Test [8]; its error control is approximate because it relies on the $t$ approximation. Novelty filter: a split-conformal $p$ value for the Mahalanobis distance of each event’s six features from the calibration features; withhold stimulation from that event if $p < 0.01$. It is a per-event outlier screen, not a test for a change in the population. Recertification repeats LTT using 256 labelled regimes simulated under the changed condition with randomized assignment.

#### Methods S4. Statistical analysis

Each cohort yields one value per contrast (mean over eligible test histories). Study-level estimates are means over cohorts with $t$ intervals (99% for P1–P5, 95% elsewhere). The protocol specifies Holm’s procedure at family-wise $\alpha = 0.05$ with 99% intervals; the earlier manuscript misstated $\alpha$ as 0.01, which changes no decision because every adjusted $p$ value is below 0.01. The analysis kernel reports two-sided $t$ $p$ values with Holm adjustment over P1–P5 [9] and Monte Carlo sign-flip $p$ values (200,000 random sign assignments); the verification kernel enumerated all sign assignments exactly. Only the exact values should be quoted: the Monte Carlo value for P4 (0.00044) is below the smallest attainable exact value with 12 cohorts, $2/2^{12} \approx 0.00049$. The practical rule uses $\delta = 0.25$ model s: equivalent if the 99% interval lies in $(-\delta, \delta)$; relevant if it lies entirely below $-\delta$ (favouring the first policy); otherwise indeterminate. Clopper–Pearson intervals are used for counts of cohorts with net-harmful selected sets [10]. The reported A1 field `violation_hi` (0.168) is the 95% upper bound for 0 of 20 cohorts; the bound for 0 of the 8 cohorts that selected events (about 0.37) was computed for this revision from the Clopper–Pearson formula and is not in the saved outputs. P5 is zero-inflated: in the 12 cohorts whose LTT gate selected nothing under the 25 ms delay the cohort contrast is exactly 0, and the exact sign-flip $p$ value, $2/2^8 = 0.0078$, is the minimum attainable from the eight nonzero contrasts.

### Supplementary Results

#### Results S1. Numerical adequacy and development scan

**Table S1. WC step refinement (development run D2).** 1200 histories; means (SE). Each resolution uses its own eligible set; the differences use the 2036 history–future branches eligible at all resolutions. The benefit estimates at 0.5 and 0.25 ms differ by less than the Monte Carlo error of either. Source: `results/dev-d2/d2/D2_RESULT.json`.

| | 1 ms | 0.5 ms | 0.25 ms |
| --- | --- | --- | --- |
| Eligible fraction | 0.449 | 0.510 | 0.543 |
| Untreated duration $Y(0)$ | 7.68 (0.17) | 8.38 (0.15) | 8.69 (0.13) |
| Treated duration $Y(1)$ | 7.09 (0.19) | 7.54 (0.17) | 7.90 (0.16) |
| Average benefit | 0.592 (0.081) | 0.837 (0.089) | 0.783 (0.091) |
| $Y(0)$ minus 0.25 ms | −1.007 (0.092) | −0.306 (0.068) | – |

| | 1 ms | 0.5 ms | 0.25 ms |
|---|---|---|---|
| Benefit minus 0.25 ms | −0.191 (0.089) | +0.054 (0.092) | – |

The WC system is not converged at any tested step. The refined-step confirmatory run (C4) is therefore a second discretization rather than a converged reference, and its eligible population differs from that of the primary task.

**Table S2. Epileptor adequacy gate (confirmatory, prespecified).** Heun sub-step 2 minus sub-step 8, regime-clustered means with 95% intervals ($n = 80$ clusters recorded; the rule text specifies 100 fresh regimes, a difference the saved outputs do not explain). Rule: pass if every $|\text{mean}| < 0.05$ s-eq and eligibility agreement $\geq 0.95$. Sources: `c3_EPI_ADEQUACY_GATE.json`, `c3b_EPI_ADEQUACY_GATE.json`.

| Difference | Controller A | Controller B |
|---|---|---|
| Untreated duration | 0.016 (−0.024, 0.056) | 0.016 (−0.024, 0.056) |
| Treated duration | 0.017 (−0.033, 0.067) | 0.018 (−0.032, 0.068) |
| Benefit | −0.001 (−0.028, 0.026) | −0.002 (−0.045, 0.041) |
| Eligibility agreement | 0.97 | 0.97 |
| Decision | pass | pass |

The gate compares the solver with itself at a finer step. A development comparison with a separately coded Euler–Maruyama solver gave a median absolute per-branch duration difference of about 0.06–0.07 s-eq but differences up to 1.45 s-eq on individual branches, as expected for thresholded exit times under different noise discretizations. Engine parity (D0): the V3 WC engine reproduced the V2 seed tree on 192 histories (maximum difference $7.2 \times 10^{-15}$), and a separately coded SciPy reference reproduced durations exactly on 34 of 34 branches.

**Table S3. Epileptor controller scan (development run D2; single run, no intervals).** Privileged gains are reductions in duration relative to random allocation at $q = 0.5$ (positive is better), in s-eq. Controller A is ($\pi$, 0.1); controller B is (0, 0.1). Source: `results/dev-d2/d2/epi_controller_scan.csv`.

| Phase | Actuator scale | Average benefit | Always-enable input | Privileged benefit gain | Privileged severity gain | Prolonged pairs |
|---|---|---|---|---|---|---|
| $\pi$ | 0.05 | 0.043 | 0.52 | 0.008 | +0.018 | 0.032 |
| 0 | 0.05 | 0.190 | 0.93 | 0.117 | −0.079 | 0.106 |
| $\pi$ | 0.10 | 0.058 | 0.43 | 0.022 | +0.026 | 0.044 |
| 0 | 0.10 | 0.561 | 0.92 | 0.310 | −0.113 | 0.173 |
| $\pi$ | 0.20 | 0.077 | 0.33 | 0.032 | +0.037 | 0.061 |
| 0 | 0.20 | 1.332 | 0.88 | 0.562 | −0.006 | 0.142 |

Controller B (phase 0, scale 0.1) had the larger privileged opportunity among the two cells with controller A’s actuator scale, but the phase-0 cell at scale 0.2 had a larger opportunity (0.562). The protocol’s description of B as the largest-opportunity cell of the scan is therefore inaccurate; B’s status as development-selected is unaffected. In every phase-$\pi$ cell privileged severity ranking beat random allocation, and in every phase-0 cell it did not. This pattern was noticed in preparing this revision and is post hoc. Phase is confounded in the scan with the input delivered (0.88–0.93 at phase 0, 0.33–0.52 at phase $\pi$), with the average benefit and with the fraction of prolonged pairs, so the scan cannot attribute the sign of the association to phase itself.

### Results S2. Allocation results

**Table S4. WC rankings relative to random allocation** (nominal test population, $q = 0.5$, 20 cohorts). Reduction in mean duration relative to random allocation of the same count or delivered input, model s; positive is better; 95% $t$ intervals. Columns are training regimes. †Privileged. Source: `T2_wc_gain_vs_random.csv`.

| Ranking | $n = 64$ | $n = 256$ | $n = 1024$ |
|---|---|---|---|
| *GBM, count-matched* | | | |
| Privileged benefit | 0.246 (0.234, 0.258) | 0.246 (0.234, 0.258) | 0.246 (0.234, 0.258) |
| Privileged severity | −0.165 (−0.179, −0.150) | −0.165 (−0.179, −0.150) | −0.165 (−0.179, −0.150) |

| Ranking | $n = 64$ | $n = 256$ | $n = 1024$ |
| --- | --- | --- | --- |
| T-learner benefit | −0.014 (−0.041, 0.014) | 0.023 (0.000, 0.045) | 0.076 (0.060, 0.092) |
| S-learner benefit | 0.006 (−0.022, 0.034) | 0.033 (0.012, 0.053) | 0.079 (0.059, 0.098) |
| DR-learner benefit | 0.003 (−0.028, 0.033) | 0.032 (0.015, 0.049) | 0.080 (0.063, 0.098) |
| Prognosis ($\widehat{m}_0$) | 0.015 (−0.014, 0.044) | −0.032 (−0.058, −0.006) | −0.047 (−0.062, −0.032) |
| Treated outcome ($-\widehat{m}_1$) | −0.021 (−0.046, 0.004) | 0.053 (0.032, 0.075) | 0.084 (0.065, 0.102) |
| Label-matched prognosis[†] | −0.003 (−0.032, 0.027) | −0.042 (−0.063, −0.022) | −0.053 (−0.071, −0.036) |
| Permuted-assignment control | −0.017 (−0.041, 0.006) | −0.012 (−0.035, 0.010) | −0.009 (−0.030, 0.011) |
| *GBM, input-matched* | | | |
| Privileged benefit | 0.235 (0.223, 0.248) | 0.235 (0.223, 0.248) | 0.235 (0.223, 0.248) |
| Privileged severity | −0.195 (−0.212, −0.178) | −0.195 (−0.212, −0.178) | −0.195 (−0.212, −0.178) |
| T-learner benefit | −0.009 (−0.034, 0.015) | 0.032 (0.010, 0.053) | 0.080 (0.064, 0.096) |
| S-learner benefit | 0.000 (−0.018, 0.018) | 0.027 (−0.002, 0.055) | 0.053 (0.030, 0.077) |
| DR-learner benefit | 0.001 (−0.029, 0.031) | 0.035 (0.013, 0.057) | 0.075 (0.062, 0.088) |
| Prognosis ($\widehat{m}_0$) | −0.061 (−0.085, −0.038) | −0.095 (−0.119, −0.072) | −0.114 (−0.131, −0.098) |
| Treated outcome ($-\widehat{m}_1$) | 0.039 (0.016, 0.063) | 0.100 (0.080, 0.121) | 0.132 (0.113, 0.150) |
| Label-matched prognosis[†] | −0.079 (−0.098, −0.060) | −0.109 (−0.128, −0.090) | −0.119 (−0.139, −0.099) |
| Permuted-assignment control | −0.007 (−0.028, 0.014) | −0.015 (−0.036, 0.006) | −0.019 (−0.038, 0.001) |
| *Ridge, count-matched* | | | |
| Privileged benefit | 0.246 (0.234, 0.258) | 0.246 (0.234, 0.258) | 0.246 (0.234, 0.258) |
| Privileged severity | −0.165 (−0.179, −0.150) | −0.165 (−0.179, −0.150) | −0.165 (−0.179, −0.150) |
| T-learner benefit | −0.006 (−0.029, 0.018) | 0.008 (−0.017, 0.033) | 0.049 (0.021, 0.076) |
| S-learner benefit | −0.012 (−0.036, 0.013) | 0.026 (0.008, 0.043) | 0.052 (0.026, 0.077) |
| DR-learner benefit | −0.020 (−0.051, 0.011) | 0.015 (−0.004, 0.034) | 0.041 (0.016, 0.066) |
| Prognosis ($\widehat{m}_0$) | 0.013 (−0.018, 0.045) | −0.014 (−0.040, 0.012) | −0.025 (−0.043, −0.007) |
| Treated outcome ($-\widehat{m}_1$) | −0.004 (−0.032, 0.025) | 0.016 (−0.006, 0.038) | 0.040 (0.021, 0.059) |
| Label-matched prognosis[†] | 0.009 (−0.019, 0.037) | −0.012 (−0.037, 0.012) | −0.023 (−0.042, −0.004) |
| Permuted-assignment control | 0.008 (−0.028, 0.044) | −0.007 (−0.036, 0.022) | 0.003 (−0.021, 0.027) |
| *Ridge, input-matched* | | | |
| Privileged benefit | 0.235 (0.223, 0.248) | 0.235 (0.223, 0.248) | 0.235 (0.223, 0.248) |
| Privileged severity | −0.195 (−0.212, −0.178) | −0.195 (−0.212, −0.178) | −0.195 (−0.212, −0.178) |
| T-learner benefit | −0.011 (−0.045, 0.024) | −0.001 (−0.034, 0.033) | 0.024 (−0.016, 0.064) |
| S-learner benefit | −0.004 (−0.040, 0.032) | 0.022 (−0.005, 0.048) | 0.033 (−0.005, 0.071) |
| DR-learner benefit | −0.037 (−0.073, −0.001) | 0.010 (−0.019, 0.038) | −0.007 (−0.046, 0.032) |
| Prognosis ($\widehat{m}_0$) | −0.075 (−0.101, −0.049) | −0.090 (−0.112, −0.067) | −0.102 (−0.123, −0.081) |
| Treated outcome ($-\widehat{m}_1$) | 0.045 (0.014, 0.076) | 0.076 (0.058, 0.093) | 0.102 (0.081, 0.123) |
| Label-matched prognosis[†] | −0.077 (−0.103, −0.051) | −0.093 (−0.114, −0.072) | −0.101 (−0.122, −0.081) |
| Permuted-assignment control | −0.016 (−0.060, 0.028) | −0.013 (−0.043, 0.016) | −0.012 (−0.042, 0.018) |

**Table S5. Epileptor rankings relative to random allocation** (nominal test population, GBM, $q = 0.5$, 12 cohorts per controller), s-eq; positive is better; 95% $t$ intervals. Source: `T2_epi_gain_vs_random.csv`, `T2_epib_gain_vs_random.csv`.

| Ranking | $n = 256$ | $n = 1024$ |
| --- | --- | --- |
| *Controller A (a priori), count-matched* | | |
| Privileged benefit | 0.022 (0.021, 0.023) | 0.022 (0.021, 0.023) |
| Privileged severity | 0.027 (0.026, 0.028) | 0.027 (0.026, 0.028) |
| T-learner benefit | 0.002 (0.001, 0.003) | 0.002 (0.000, 0.003) |
| S-learner benefit | −0.000 (−0.006, 0.006) | 0.005 (0.001, 0.010) |
| DR-learner benefit | 0.003 (−0.001, 0.007) | 0.005 (0.002, 0.008) |
| Prognosis ($\widehat{m}_0$) | 0.025 (0.024, 0.026) | 0.026 (0.025, 0.027) |

| Ranking | $n = 256$ | $n = 1024$ |
| --- | --- | --- |
| Treated outcome ($-\widehat{m}_1$) | −0.025 (−0.026, −0.024) | −0.025 (−0.026, −0.024) |
| *Controller A (a priori), input-matched* | | |
| Privileged benefit | 0.004 (0.002, 0.006) | 0.004 (0.002, 0.006) |
| Privileged severity | −0.012 (−0.013, −0.011) | −0.012 (−0.013, −0.011) |
| T-learner benefit | −0.001 (−0.003, 0.001) | −0.001 (−0.002, 0.001) |
| S-learner benefit | −0.003 (−0.007, 0.002) | −0.002 (−0.004, −0.000) |
| DR-learner benefit | −0.002 (−0.005, 0.001) | −0.003 (−0.005, −0.001) |
| Prognosis ($\widehat{m}_0$) | −0.007 (−0.009, −0.006) | −0.009 (−0.010, −0.008) |
| Treated outcome ($-\widehat{m}_1$) | 0.007 (0.006, 0.009) | 0.009 (0.008, 0.010) |
| *Controller B (development-selected), count-matched* | | |
| Privileged benefit | 0.330 (0.323, 0.338) | 0.330 (0.323, 0.338) |
| Privileged severity | −0.147 (−0.161, −0.132) | −0.147 (−0.161, −0.132) |
| T-learner benefit | 0.146 (0.121, 0.172) | 0.207 (0.196, 0.218) |
| S-learner benefit | 0.224 (0.192, 0.255) | 0.266 (0.257, 0.274) |
| DR-learner benefit | 0.183 (0.150, 0.216) | 0.260 (0.250, 0.271) |
| Prognosis ($\widehat{m}_0$) | −0.172 (−0.187, −0.158) | −0.171 (−0.182, −0.160) |
| Treated outcome ($-\widehat{m}_1$) | 0.182 (0.167, 0.197) | 0.179 (0.167, 0.191) |
| *Controller B (development-selected), input-matched* | | |
| Privileged benefit | 0.362 (0.352, 0.372) | 0.362 (0.352, 0.372) |
| Privileged severity | −0.340 (−0.352, −0.329) | −0.340 (−0.352, −0.329) |
| T-learner benefit | 0.211 (0.176, 0.246) | 0.280 (0.269, 0.291) |
| S-learner benefit | 0.275 (0.248, 0.302) | 0.320 (0.310, 0.330) |
| DR-learner benefit | 0.254 (0.227, 0.281) | 0.310 (0.298, 0.322) |
| Prognosis ($\widehat{m}_0$) | −0.319 (−0.329, −0.309) | −0.326 (−0.337, −0.315) |
| Treated outcome ($-\widehat{m}_1$) | 0.315 (0.304, 0.325) | 0.328 (0.318, 0.338) |

**Table S6. WC paired contrasts** (nominal test population, $q = 0.5$, 20 cohorts). First minus second policy in mean duration, model s; negative favours the first; 95% $t$ intervals. The V2-specification row is reported in the ridge block because the V2 comparator mixes model classes. †Privileged. Source: `T3_wc_contrasts.csv`.

| Contrast | $n = 64$ | $n = 256$ | $n = 1024$ |
| --- | --- | --- | --- |
| *GBM, count-matched* | | | |
| T-benefit − prognosis | 0.029 (−0.006, 0.064) | −0.055 (−0.086, −0.024) | −0.123 (−0.143, −0.103) |
| S-benefit − prognosis | 0.009 (−0.028, 0.047) | −0.065 (−0.101, −0.029) | −0.126 (−0.147, −0.104) |
| DR-benefit − prognosis | 0.012 (−0.025, 0.049) | −0.064 (−0.092, −0.036) | −0.127 (−0.150, −0.105) |
| T-benefit − label-matched prognosis† | 0.011 (−0.025, 0.047) | −0.065 (−0.097, −0.033) | −0.129 (−0.155, −0.104) |
| Treated outcome − T-benefit | 0.007 (−0.021, 0.035) | −0.030 (−0.052, −0.009) | −0.008 (−0.023, 0.007) |
| Treated outcome − prognosis | 0.036 (−0.012, 0.084) | −0.085 (−0.126, −0.044) | −0.131 (−0.159, −0.102) |
| Permuted control − random | 0.017 (−0.006, 0.041) | 0.012 (−0.010, 0.035) | 0.009 (−0.011, 0.030) |
| T-benefit per input − T-benefit | 0.006 (−0.004, 0.015) | 0.005 (−0.002, 0.013) | 0.015 (0.006, 0.023) |
| *GBM, input-matched* | | | |
| T-benefit − prognosis | −0.052 (−0.079, −0.025) | −0.127 (−0.155, −0.099) | −0.195 (−0.220, −0.169) |
| S-benefit − prognosis | −0.061 (−0.088, −0.034) | −0.122 (−0.155, −0.089) | −0.168 (−0.197, −0.139) |
| DR-benefit − prognosis | −0.062 (−0.096, −0.028) | −0.130 (−0.155, −0.106) | −0.189 (−0.214, −0.164) |
| T-benefit − label-matched prognosis† | −0.070 (−0.099, −0.041) | −0.141 (−0.169, −0.112) | −0.199 (−0.227, −0.170) |
| Treated outcome − T-benefit | −0.049 (−0.070, −0.027) | −0.069 (−0.091, −0.046) | −0.052 (−0.068, −0.035) |
| Treated outcome − prognosis | −0.101 (−0.137, −0.064) | −0.196 (−0.235, −0.156) | −0.246 (−0.279, −0.213) |
| Permuted control − random | 0.007 (−0.014, 0.028) | 0.015 (−0.006, 0.036) | 0.019 (−0.001, 0.038) |
| T-benefit per input − T-benefit | −0.002 (−0.012, 0.009) | −0.004 (−0.012, 0.003) | −0.007 (−0.012, −0.002) |
| *Ridge, count-matched* | | | |
| T-benefit − prognosis | 0.019 (−0.015, 0.053) | −0.022 (−0.054, 0.011) | −0.073 (−0.102, −0.045) |

| Contrast | $n = 64$ | $n = 256$ | $n = 1024$ |
| --- | --- | --- | --- |
| S-benefit − prognosis | 0.025 (−0.013, 0.062) | −0.039 (−0.070, −0.009) | −0.076 (−0.104, −0.048) |
| DR-benefit − prognosis | 0.033 (−0.006, 0.073) | −0.029 (−0.062, 0.005) | −0.066 (−0.094, −0.037) |
| T-benefit − label-matched prognosis[†] | 0.015 (−0.024, 0.055) | −0.020 (−0.052, 0.011) | −0.072 (−0.104, −0.040) |
| Treated outcome − T-benefit | −0.002 (−0.033, 0.029) | −0.008 (−0.040, 0.023) | 0.009 (−0.024, 0.042) |
| Treated outcome − prognosis | 0.017 (−0.035, 0.069) | −0.030 (−0.075, 0.015) | −0.064 (−0.100, −0.028) |
| Permuted control − random | −0.008 (−0.044, 0.028) | 0.007 (−0.022, 0.036) | −0.003 (−0.027, 0.021) |
| V2 specification (Ridge S-benefit − forest prognosis) | 0.038 (0.004, 0.072) | −0.063 (−0.094, −0.033) | −0.096 (−0.126, −0.067) |
| T-benefit per input − T-benefit | 0.016 (0.004, 0.027) | 0.019 (0.005, 0.033) | 0.035 (0.010, 0.060) |
| *Ridge, input-matched* | | | |
| T-benefit − prognosis | −0.064 (−0.102, −0.027) | −0.089 (−0.123, −0.055) | −0.126 (−0.164, −0.088) |
| S-benefit − prognosis | −0.071 (−0.115, −0.027) | −0.111 (−0.143, −0.079) | −0.135 (−0.173, −0.098) |
| DR-benefit − prognosis | −0.038 (−0.077, −0.000) | −0.099 (−0.137, −0.061) | −0.095 (−0.133, −0.056) |
| T-benefit − label-matched prognosis[†] | −0.066 (−0.107, −0.026) | −0.092 (−0.124, −0.061) | −0.125 (−0.164, −0.087) |
| Treated outcome − T-benefit | −0.056 (−0.095, −0.017) | −0.076 (−0.114, −0.039) | −0.078 (−0.129, −0.027) |
| Treated outcome − prognosis | −0.120 (−0.170, −0.070) | −0.165 (−0.203, −0.128) | −0.204 (−0.245, −0.163) |
| Permuted control − random | 0.016 (−0.028, 0.060) | 0.013 (−0.016, 0.043) | 0.012 (−0.018, 0.042) |
| V2 specification (Ridge S-benefit − forest prognosis) | −0.066 (−0.110, −0.022) | −0.113 (−0.145, −0.081) | −0.133 (−0.168, −0.097) |
| T-benefit per input − T-benefit | −0.009 (−0.021, 0.003) | −0.017 (−0.032, −0.003) | −0.026 (−0.047, −0.005) |

**Table S7. Calibration of predicted benefit** (GBM, nominal test population). Slope and intercept of the regression of bank-C benefit on predicted benefit, averaged over cohorts (SEM in parentheses); a slope of 1 indicates calibrated scale. Source: `T8_*_calibration.csv`.

| Configuration | $n$ | Slope (SEM) | Intercept | Mean predicted | Mean reference |
| --- | --- | --- | --- | --- | --- |
| Wilson–Cowan | 64 | −0.017 (0.023) | 0.542 | 0.565 | 0.535 |
| Wilson–Cowan | 256 | 0.074 (0.018) | 0.500 | 0.552 | 0.535 |
| Wilson–Cowan | 1024 | 0.177 (0.017) | 0.435 | 0.580 | 0.535 |
| Epileptor A | 64 | −0.002 (0.004) | 0.074 | 0.310 | 0.074 |
| Epileptor A | 256 | 0.005 (0.002) | 0.073 | 0.161 | 0.074 |
| Epileptor A | 1024 | 0.006 (0.003) | 0.073 | 0.113 | 0.074 |
| Epileptor B | 64 | 0.139 (0.031) | 0.489 | 0.820 | 0.576 |
| Epileptor B | 256 | 0.245 (0.027) | 0.422 | 0.671 | 0.576 |
| Epileptor B | 1024 | 0.461 (0.015) | 0.290 | 0.621 | 0.576 |

**Table S8. Eligible histories summed over cohorts**, and numerical failures. Source: `T10_*_cohort_counts.csv`.

| Configuration (cohorts) | Training | Calibration | Test | Failures |
| --- | --- | --- | --- | --- |
| Wilson–Cowan (20) | 36,749 | 9,274 | 9,066 | 0 |
| Epileptor A (12) | 26,914 | 6,762 | 6,753 | 0 |
| Epileptor B (12) | 26,914 | 6,762 | 6,753 | 0 |

**Table S9. Zero-shot transfer of WC-trained rankings to the Epileptor** (GBM, 256 training regimes, count-matched, $q = 0.5$). Reduction relative to random, s-eq; positive is better; 95% $t$ intervals. Source: `T11_*_zero_shot_transfer.csv`.

| Epileptor | WC-trained ranking | Reduction vs random (95% CI) |
| --- | --- | --- |
| Controller A | T-learner benefit | −0.002 (−0.011, 0.007) |
| Controller A | Prognosis ($\widehat{m}_0$) | 0.006 (−0.001, 0.013) |
| Controller A | Treated outcome ($-\widehat{m}_1$) | −0.007 (−0.011, −0.003) |
| Controller B | T-learner benefit | 0.020 (−0.031, 0.070) |
| Controller B | Prognosis ($\widehat{m}_0$) | −0.037 (−0.086, 0.012) |

| Epileptor | WC-trained ranking | Reduction vs random (95% CI) |
|---|---|---|
| Controller B | Treated outcome ($-\widehat{m}_1$) | 0.057 (0.034, 0.080) |

**Table S10. Refined-step WC replication (C4; 0.25 ms; 8 cohorts).** Here contrasts against random are policy minus random in duration, so *negative* is better (opposite to Tables S4 and S5). The saved intervals are 95%; the main-text classification against ±0.25 is therefore informal (Note S1). Average benefit is never minus always. 95% $t$ intervals. Source: `T12_wc_refined_step_sensitivity.csv`.

| Quantity | Cohorts | Mean (95% CI) |
|---|---|---|
| Benefit − severity ranking, count-matched | 8 | −0.147 (−0.205, −0.088) |
| Benefit ranking − random, count-matched | 8 | −0.107 (−0.137, −0.076) |
| Severity ranking − random, count-matched | 8 | 0.040 (0.003, 0.077) |
| Privileged benefit[†] − random, count-matched | 8 | −0.353 (−0.378, −0.328) |
| Benefit − severity ranking, input-matched | 8 | −0.271 (−0.305, −0.237) |
| Benefit ranking − random, input-matched | 8 | −0.116 (−0.139, −0.094) |
| Severity ranking − random, input-matched | 8 | 0.155 (0.123, 0.187) |
| Privileged benefit[†] − random, input-matched | 8 | −0.352 (−0.378, −0.326) |
| Average benefit (never − always) | 8 | 0.845 (0.790, 0.901) |
| Mean duration, never stimulated | 8 | 8.527 (8.376, 8.678) |

### Results S3. Populations, gates and changes after calibration

**Table S11. Population summaries.** Mean restricted duration never and always stimulating, average benefit (never minus always) and mean delivered model input under always-enable. WC rows in model s; Epileptor rows in s-eq (nominal test population). The size-matched nominal subsample is the reference for the changed populations. Source: `T4_*_population.csv`.

| Population | Never | Always | Average benefit (95% CI) | Always-enable input |
|---|---|---|---|---|
| Nominal (full test set) | 8.109 | 7.574 | 0.535 (0.503, 0.566) | 1.14 |
| Nominal (size-matched subsample) | 8.131 | 7.606 | 0.525 (0.472, 0.577) | 1.14 |
| Observation noise SD 0.05 | 8.131 | 7.708 | 0.423 (0.373, 0.473) | 1.19 |
| 10% missing samples | 8.131 | 7.619 | 0.512 (0.461, 0.563) | 1.14 |
| Sensor gain 0.75 | 8.131 | 7.666 | 0.464 (0.420, 0.508) | 0.74 |
| Sensor gain 1.25 | 8.131 | 7.954 | 0.176 (0.130, 0.223) | 1.57 |
| Actuator gain 0.75 | 8.131 | 7.731 | 0.400 (0.352, 0.448) | 1.30 |
| $P$ + 0.2 | 8.643 | 8.262 | 0.381 (0.345, 0.417) | 1.22 |
| Time constants ×1.1 | 7.942 | 7.326 | 0.616 (0.566, 0.665) | 0.92 |
| Sensing delay 10 ms | 8.131 | 8.775 | −0.644 (−0.707, −0.582) | 1.25 |
| Sensing delay 25 ms | 8.131 | 9.308 | −1.177 (−1.272, −1.082) | 3.88 |
| Epileptor A (s-eq) | 5.083 | 5.009 | 0.074 (0.070, 0.077) | 0.49 |
| Epileptor B (s-eq) | 5.083 | 4.507 | 0.576 (0.555, 0.598) | 1.04 |

**Table S12. Gates in nominal and selected changed WC populations** (GBM, 256 training regimes, 20 cohorts). Coverage is the fraction of eligible events treated. Duration change is gate minus never-enable, model s, with 95% $t$ intervals; positive means longer events. Net-harmful/selecting counts cohorts whose selected set had negative mean bank-P benefit over cohorts that selected any event. Flagged is the fraction of histories flagged by the novelty filter. Source: `T5_wc_gates.csv`, `T6_wc_gate_duration_contrasts.csv`.

| Gate | Coverage | Duration − never (95% CI) | Net-harmful/selecting | Flagged |
|---|---|---|---|---|
| *Nominal (full test set)* | | | | |
| Always | 1.000 | −0.535 (−0.566, −0.503) | 0/20 | – |
| Point | 0.678 | −0.376 (−0.412, −0.341) | 0/20 | – |
| Point + novelty | 0.672 | −0.375 (−0.410, −0.340) | 0/20 | 0.009 |
| Isotonic | 0.774 | −0.427 (−0.503, −0.352) | 0/20 | – |

| Gate | Coverage | Duration − never (95% CI) | Net-harmful/selecting | Flagged |
| --- | --- | --- | --- | --- |
| Bootstrap q10 | 0.184 | −0.129 (−0.164, −0.094) | 0/20 | – |
| Conformal ITE | 0.000 | 0.000 (0.000, 0.000) | 0/0 | – |
| LTT | 0.109 | −0.082 (−0.135, −0.028) | 0/8 | – |
| LTT + novelty | 0.108 | −0.082 (−0.135, −0.028) | 0/8 | 0.009 |
| *Sensing delay 10 ms* | | | | |
| Always | 1.000 | 0.644 (0.582, 0.707) | 20/20 | – |
| Point | 0.667 | 0.440 (0.370, 0.511) | 20/20 | – |
| Point + novelty | 0.663 | 0.438 (0.367, 0.509) | 20/20 | 0.007 |
| Isotonic | 0.771 | 0.496 (0.394, 0.597) | 20/20 | – |
| Bootstrap q10 | 0.179 | 0.130 (0.091, 0.170) | 20/20 | – |
| Conformal ITE | 0.000 | 0.000 (0.000, 0.000) | 0/0 | – |
| LTT | 0.107 | 0.089 (0.032, 0.145) | 8/8 | – |
| LTT + novelty | 0.107 | 0.088 (0.032, 0.145) | 8/8 | 0.007 |
| LTT recertified | 0.000 | 0.000 (0.000, 0.000) | 0/0 | – |
| *Sensing delay 25 ms* | | | | |
| Always | 1.000 | 1.177 (1.082, 1.272) | 20/20 | – |
| Point | 0.664 | 0.778 (0.656, 0.901) | 20/20 | – |
| Point + novelty | 0.661 | 0.769 (0.647, 0.891) | 20/20 | 0.007 |
| Isotonic | 0.771 | 0.904 (0.715, 1.093) | 20/20 | – |
| Bootstrap q10 | 0.180 | 0.215 (0.156, 0.274) | 20/20 | – |
| Conformal ITE | 0.000 | 0.000 (0.000, 0.000) | 0/0 | – |
| LTT | 0.104 | 0.152 (0.055, 0.250) | 8/8 | – |
| LTT + novelty | 0.104 | 0.152 (0.054, 0.249) | 8/8 | 0.007 |
| LTT recertified | 0.000 | 0.000 (0.000, 0.000) | 0/0 | – |
| *Sensor gain 1.25* | | | | |
| Always | 1.000 | −0.176 (−0.223, −0.130) | 1/20 | – |
| Point | 0.621 | −0.115 (−0.167, −0.063) | 3/20 | – |
| Point + novelty | 0.614 | −0.117 (−0.169, −0.066) | 3/20 | 0.010 |
| Isotonic | 0.754 | −0.138 (−0.193, −0.083) | 3/20 | – |
| Bootstrap q10 | 0.113 | −0.026 (−0.052, −0.001) | 9/18 | – |
| Conformal ITE | 0.000 | 0.000 (0.000, 0.000) | 0/0 | – |
| LTT | 0.076 | −0.014 (−0.042, 0.015) | 3/7 | – |
| LTT + novelty | 0.074 | −0.014 (−0.042, 0.015) | 3/7 | 0.010 |
| LTT recertified | 0.047 | −0.014 (−0.041, 0.012) | 0/3 | – |
| *Observation noise SD 0.05* | | | | |
| Always | 1.000 | −0.423 (−0.473, −0.373) | 0/20 | – |
| Point | 0.518 | −0.231 (−0.312, −0.150) | 0/19 | – |
| Point + novelty | 0.000 | 0.000 (0.000, 0.000) | 0/0 | 1.000 |
| Isotonic | 0.755 | −0.342 (−0.432, −0.252) | 0/19 | – |
| Bootstrap q10 | 0.055 | −0.030 (−0.067, 0.006) | 1/8 | – |
| Conformal ITE | 0.000 | 0.000 (0.000, 0.000) | 0/0 | – |
| LTT | 0.089 | −0.040 (−0.098, 0.019) | 0/5 | – |
| LTT + novelty | 0.000 | 0.000 (0.000, 0.000) | 0/0 | 1.000 |
| LTT recertified | 0.043 | −0.016 (−0.038, 0.006) | 1/4 | – |
| *10% missing samples* | | | | |
| Always | 1.000 | −0.512 (−0.563, −0.461) | 0/20 | – |
| Point | 0.602 | −0.318 (−0.425, −0.210) | 2/20 | – |
| Point + novelty | 0.390 | −0.243 (−0.323, −0.163) | 2/20 | 0.299 |
| Isotonic | 0.734 | −0.387 (−0.494, −0.280) | 1/20 | – |
| Bootstrap q10 | 0.076 | −0.048 (−0.110, 0.014) | 2/11 | – |
| Conformal ITE | 0.000 | 0.000 (0.000, 0.000) | 0/0 | – |
| LTT | 0.123 | −0.082 (−0.173, 0.009) | 1/8 | – |
| LTT + novelty | 0.077 | −0.060 (−0.127, 0.006) | 1/8 | 0.299 |

| Gate | Coverage | Duration − never (95% CI) | Net-harmful/selecting | Flagged |
| --- | --- | --- | --- | --- |
| LTT recertified | 0.048 | −0.023 (−0.046, −0.001) | 0/4 | – |

**Table S13. Secondary outcomes** (saved but not named in the protocol; descriptive). GBM, 256 training regimes; means over cohorts (20 WC, 12 per Epileptor controller), with SEM across cohorts for burden and recurrence. Duration is the restricted duration (primary endpoint). Burden is the integrated excess of activity over the eligibility threshold; active time is time above the threshold; recurrence is the fraction of continuations in which activity returned after the endpoint criterion was met. Prolonged pairs is the fraction of paired futures of treated events in which stimulation lengthened the outcome by more than 0.25 (model s or s-eq). Units: model s (WC), s-eq (Epileptor). The 25 ms-delay rows use the 128-regime changed population; its never-stimulate row equals the size-matched nominal subsample. Source: `T5_wc_gates.csv`, `T5_epi_gates.csv`, `T5_epib_gates.csv`.

| Gate | Duration | Burden (SEM) | Active time | Recurrence (SEM) | Prolonged pairs |
| --- | --- | --- | --- | --- | --- |
| *Wilson–Cowan, nominal test* | | | | | |
| Never | 8.109 | 7.688 (0.078) | 8.717 | 0.278 (0.006) | – |
| Always | 7.574 | 8.320 (0.096) | 8.359 | 0.333 (0.006) | 0.094 |
| Point | 7.733 | 8.084 (0.088) | 8.466 | 0.317 (0.006) | 0.093 |
| LTT | 8.027 | 7.721 (0.074) | 8.662 | 0.286 (0.007) | 0.116 |
| *Wilson–Cowan, 25 ms sensing delay* | | | | | |
| Never | 8.131 | 7.648 (0.141) | 8.728 | 0.274 (0.009) | – |
| Always | 9.308 | 8.902 (0.129) | 9.435 | 0.182 (0.007) | 0.211 |
| Point | 8.909 | 8.468 (0.128) | 9.193 | 0.212 (0.007) | 0.207 |
| LTT | 8.283 | 7.785 (0.144) | 8.824 | 0.262 (0.010) | 0.267 |
| *Epileptor A, nominal test* | | | | | |
| Never | 5.083 | 5.574 (0.044) | 4.945 | 0.100 (0.004) | – |
| Always | 5.009 | 5.561 (0.044) | 4.871 | 0.101 (0.004) | 0.045 |
| Point | 5.040 | 5.566 (0.044) | 4.901 | 0.100 (0.004) | 0.045 |
| LTT | 5.083 | 5.574 (0.044) | 4.945 | 0.100 (0.004) | – |
| *Epileptor B, nominal test* | | | | | |
| Never | 5.083 | 5.574 (0.044) | 4.945 | 0.100 (0.004) | – |
| Always | 4.507 | 4.984 (0.044) | 4.563 | 0.233 (0.004) | 0.178 |
| Point | 4.544 | 5.072 (0.046) | 4.588 | 0.225 (0.004) | 0.143 |
| LTT | 4.629 | 5.153 (0.066) | 4.644 | 0.204 (0.011) | 0.132 |

### Supplementary Notes

#### Note S1. Provenance, protocol and deviations

**Development history.** V1 and V2 were earlier, unpublished versions of the benchmark. V2 reported a 0.062 model s advantage of benefit ranking over prognosis ranking, but its benefit and prognosis policies used different learners, its matching was on count only, its abstention gate had no stated guarantee, and its second-model check had failed for numerical reasons. V3 development runs were D0 (engine parity), D1 (WC development), D2 (step refinement, Epileptor derivatives and controller scan) and E0 (Epileptor exploration). Development runs used separate seed stages from the confirmatory runs. All development results informed the design and are not confirmatory.

**Protocol.** The project records date the freeze of protocol OPTO-V3-EXT-20261116 to 17 November 2026. Its SHA-256 digest,

`b34d282935ee5534664b2b51c448542ffca5d9c1dcbe585a062b8129c3d88fc9` is recorded in `protocol/PROTOCOL_SHA256.txt`, a file under the authors’ control; the run registry does not record it. The protocol was not deposited in a public registry. The public code repository was created on 3 December 2026, after all confirmatory runs; its copy of the protocol hashes to

`4253894b0c3d065e586a452ce5229887feb48a8343ee20a7a0e11dca2dc4fdf7`.

**Deviations and implementation notes** (from `protocol/DEVIATIONS.md`, summarized). (1) The first analysis run crashed in a ledger-writing loop after printing the primary table to its log; only that loop was changed, and version 2 produced all reported values. (2) A binomial field that is uninformative with zero violations is replaced by the Clopper–Pearson bound. (3) The LTT field `ltt_certified` counts certified slices. (4) The aggregate verification script and the claim check were written after the confirmatory results were seen; the history-level verification script was written before. (5) Confirmatory, analysis, figure, verification and rendering kernels ran under a second private Kaggle account (`farazsha`); development kernels ran under `mrimperium`. (6) One kernel slug was renamed by Kaggle. (7) Original figures went through layout-only render iterations. In addition, this revision identified: the description of controller B’s selection (Results S1); the Epileptor adequacy record’s 80 clusters versus 100 regimes in the rule text (Table S2); and that the post hoc analyses listed below were not prespecified.

**Departures from the protocol’s reporting rules introduced in this revision.** (a) Contrasts whose 99% interval is neither inside ±0.25 nor entirely below −0.25 are labelled indeterminate; the protocol defines only the equivalent and relevant classes. (b) The classification of P4 is computed but not interpreted, because the 0.25 scale was defined in WC model seconds. (c) The refined-step replication (C4) is classified from its saved 95% intervals rather than the protocol’s 99%; for the input-matched contrast the 95% interval already spans −0.25, so the 99% interval does too and the classification is unchanged.

**Corrections to the previous manuscript found in this revision.** The previous manuscript called the protocol pre-registered and the verification independent; both statements were withdrawn. The family-wise $\alpha$ was stated as 0.01 (protocol: 0.05); the digest was said to be recorded in the run registry (it is in `PROTOCOL_SHA256.txt`); and the statement that among the non-delay changes only a sensor gain of 1.25 produced net-harmful selections was wrong: net-harmful selected sets also occurred with 10% missing samples, added observation noise and a sensor gain of 0.75 (Table S12). No reported value changed.

**Local rendering.** The project rule is that all numerical work runs in Kaggle. The figures, the SI tables and the claims check of this revision were produced on a local computer from the saved Kaggle outputs. These steps only read, round and plot saved values; no simulation, fitting or statistical estimation was done locally. The Clopper–Pearson bound for 0 of 8 is the one value computed rather than looked up.

**Post hoc analyses in this revision.** (i) The framing around the association between untreated severity and benefit; (ii) use of the privileged-severity gain as an index of that association; (iii) the comparison of treated-outcome ranking with benefit ranking; (iv) the phase interpretation of the delay and controller-scan results; (v) the Clopper–Pearson bound for 0 of 8; (vi) the secondary outcomes (burden, active time, recurrence, prolonged pairs) and the development censoring figures. All use prespecified, saved outputs; none involved new simulation.

**Runs.** Confirmatory kernels (one run each in the registry): `opto-v3-c1-wc-{a,b,c,d,e}-a01` (WC, 4 cohorts each), `opto-v3-c3-epi-ctla-a01`, `opto-v3-c3-epi-ctlb-a01` (Epileptor A and B) and `opto-v3-c4-wc-refined-a01` (C4). Analysis: `opto-v3-a1-analysis-a01` (version 2). Verification: `opto-v3-v1-verify-a01`, `opto-v3-v2-verify-aggregate-a01`. Development: `opto-v3-d0-engine-parity-a01`, `opto-v3-d1-wc-dev-a01`, `opto-v3-d2-refine-epi-dev-a01`, `opto-v3-e0-epileptor-explore-a01`. Package and script hashes are listed in `results/RUN_REGISTRY.csv`.

#### Note S2. Computational verification

Two verification scripts were run in separate Kaggle kernels and do not import the analysis package. The first recomputed P1–P3 from saved history-level GBM predictions and bank-P outcomes using separately written ranking, count- and input-matching and interval code (21 of 21 checks passed; maximum absolute discrepancy below $10^{-15}$). The second recomputed P1–P5, the Holm adjustment and exact sign-flip $p$ values from per-cohort rows, the gate net-harm counts and coverage for four gates in four populations, the C4 contrasts and the Epileptor adequacy decisions (80 checks in total, all passed). Exact sign-flip $p$ values were 0.00115 (P1), $1.9×10^{-6}$ (P2, P3), $4.9×10^{-4}$ (P4) and 0.0078 (P5). The sign-flip comparison used an absolute tolerance of 0.005, which cannot distinguish small $p$ values from each other.

What was not verified: forward simulations and learner fits were not re-executed by a second implementation in the confirmatory phase; secondary tables beyond those listed come from the same code path as the primaries; and the scripts were produced within the same AI-assisted project, so they check computation, not design choices. They are internal checks, not independent replication.

All 131 printed values in the original manuscript’s claim table match the results ledger at printed precision; this revision re-checked them with a lookup-only script (`reproducibility/scripts/check_claims.py`) and mapped each substantive claim to its source (`audit/claim_evidence_matrix.csv`). Every checkable number in the revised main text is listed with its source file and row in `reproducibility/revision_claims.csv`, and `check_revision_claims.py` compares each with the saved output at printed precision (`audit/revision_claims_check.csv`).

**Table S14. Figure source data.** Figures 1–5 are rendered by `make_figures.py` from the listed saved tables; Figures 6–8 (exploratory extension) were rendered inside Kaggle by `opto-v4-f1-figures-r03` from the extension’s analysis outputs. The plotted rows are written to each figure’s `_source.csv`.

| Figure | Content | Source tables |
| --- | --- | --- |
| 1 | Conceptual schematic | none (no data) |
| 2 | Primary contrasts | `T1_primary_family.csv` |
| 3 | Rankings vs random; controller scan | `T2_{wc,epi,epib}_gain_vs_random.csv`; `dev-d2/d2/epi_controller_scan.csv` |
| 4 | Frontiers; learning curves | `T9_wc_frontier_mean.csv`; `T4_wc_population.csv`; `T2_wc_gain_vs_random.csv` |
| 5 | Gates and changes | `T5_wc_gates.csv`; `T6_wc_gate_duration_contrasts.csv`; `T4_wc_population.csv` |
| 6 | Extension: horizon, within/between | `V4_RESULTS.json` (kernel `opto-v4-f1-figures-r03`) |
| 7 | Extension: phase, gain, delay | `x5_cell_stats.csv`, `x6_cell_stats.csv` (A2 outputs) |
| 8 | Extension: convergence, monitors | `V4_RESULTS.json` (`x3.*`, `x4.*`, `x5.monitor.*`) |

### Exploratory extension

#### Note S3. Extension protocol, runs, deviations and checks

**Status.** The experiments X1–X9 were designed after the confirmatory results and an external critique of an earlier manuscript were known. They are exploratory relative to the confirmatory protocol, do not re-test P1–P5 and are reported separately. Everything in this note and in Tables S15–S20 and Fig. S1 comes from the extension’s Kaggle outputs, not from the confirmatory kernels.

**Protocol.** Protocol `OPTO-V4-EXT-20261210` fixed experiments, sizes, seeds (stages 100–370; pilot stages offset by 900), estimands, the five key tests and their Holm family, and decision rules before any production run. Its SHA-256 digest,

`55e2cbea83a9395863c32db25749af1f0670532e9810542ed7ea4598fd894f61`

was computed inside the private Kaggle kernel `opto-v4-x0-register-r01`, which embedded the file and recorded the run time 2026-12-09 21:39:28 UTC; the local file still has this digest. The kernel is private, so this is not a public registration. Two pilot runs on separate random-number stages preceded production; the protocol lists the code changes made between pilot and production (larger pilot sizes, round-trip CSV parsing, a guard for Hotelling’s $T^2$ with too few cohorts) and states that no design, size, estimand or decision rule changed.

**Runs.** Production: `opto-v4-x1-hz-{a,b}`, `x2-fr-{a,b}`, `x3-lad-{a,b}`, `x4-lad-{a,b}`, `x5-cell-{a,b}`, `x6-cell-{a,b}`, `x7-ltt-{wc,epi}`, `x9-chk` (all `-r01`, one run each, no reruns and no cohort changes), analysis `opto-v4-a2-analysis-r01`, verification `opto-v4-v1-verify-r01`, figure renders `opto-v4-f1-figures-r01` to `r03` and `opto-v4-f2-derived-r01`. Every kernel embeds the unchanged confirmatory package (SHA-256 `edbd90f1…d583`, checked at build time) and the extension package (`1ed01c94…a52c`). Package, script and input hashes are in `v4_extension/RUN_REGISTRY_V4.csv`. All kernels read earlier outputs only from Kaggle’s read-only input mount.

**Deviations** (from `v4_extension/protocol/DEVIATIONS_V4.md`). (1) Kaggle’s limit of five concurrent sessions forced the production kernels to be launched in waves; source, seeds and sizes were unchanged. (2) The analysis kernel omitted the horizon contrast $\rho_{40} - \rho_{10}$ required by the protocol; it was computed as defined by `opto-v4-f2-derived-r01` from the saved per-cohort table, after the other results had been seen. (3) The analysis kernel did not output eligibility agreement between ladder levels; it is not reported. (4) The protocol stated the comparison value for the delay–phase slope as $-2\pi \cdot 20$ Hz. With the phase convention used, a sensing delay makes stimulation land later in the cycle, so the expected sign is positive. The estimated slope was +0.094 rad/ms (equivalent to 14.9 Hz), but the relation was strongly non-linear: delivered phase moved 3.58 rad over the first 15 ms of delay and 1.51 rad over the next 35 ms (`delay_phase_unwrapped.csv`). We report the per-delay phases rather than a slope test. (5) Publication figures were re-rendered from the analysis outputs; the renders changed layout only, and their derived tables were identical across renders. (6) The verification kernel was not listed in the protocol’s kernel table.

**Reproduction and implementation checks.** Regenerated X1 cohorts matched the saved confirmatory values for all 9,066 test histories in both banks’ untreated and treated means, delivered input and six features (maximum absolute difference 0), and refitted GBMs reproduced all 27,198 saved predictions of each arm model. In X9 the extended simulator matched the confirmatory one bit for bit in every WC and Epileptor branch checked (checks A, B and D). The recursive evaluation of the controller filter gave identical branch durations at target phase 0 with gain 6, but changed 2.3% of stimulated-cell branch durations at the confirmatory phase and gain (maximum 7.1 model s) and 10.0% with four Euler sub-steps. The re-implementation from the specification matched 97.5% of branch durations at the confirmatory phase and gain (mean absolute difference 0.056 model s, maximum 6.2), 99.6% with a 25 ms delay and 100% at target phase 0 with gain 6. These differences arise from rounding in a long filter feeding a threshold, which can switch a single stimulated trajectory between terminating and not. On the X3 ladder the direct and recursive filters at 1 ms gave the same policy contrasts within 0.003 model s (`x3_1d_minus_1r.csv`).

**Verification.** `opto-v4-v1-verify-r01` recomputed K1–K5 and their $p$ values from the saved per-history and per-cell tables with code that does not import the analysis module. All 10 checks agreed with the analysis kernel to a relative tolerance of $10^{-9}$.

**Not attempted.** External validation against recordings or a data-fitted model was not attempted. No dataset with randomized closed-loop stimulation and event-level outcomes was available to the project, and earlier archive requests had failed. Reproduction by people outside the project was not attempted.

### Results S4. Extension tables and dynamics

Tables S15–S20 are generated by `reproducibility/scripts/make_v4_si_tables.py`, which only looks up and rounds values in `V4_RESULTS.json` and `V4_DERIVED.json`. Per-cell values of the phase, gain and delay sweeps are in `figV4_2_wc_cells_source.csv` and `figV4_2_epi_cells_source.csv`.

**Table S15. Exploratory extension: step convergence (X3, X4).** Means over cohorts (WC 12, Epileptor 10) of C1 average benefit, C2 learned benefit − learned severity ranking, C3 privileged benefit − random, C4 privileged severity − random (count 50%), C5 slope $\beta$, C6 mean untreated duration, and the untreated censoring fraction; last column: C1 difference from the finest level (95% $t$ interval). The convergence criterion (95% interval of the difference within ±0.05 model s for WC, ±0.01 s-eq for the Epileptor) and the coarsest converged level for every contrast are given in `convergence_summary.csv`. Source: `V4_RESULTS.json` (`x3.*`, `x4.*`).

| Model | Step | C1 | C2 | C3 | C4 | C5 | C6 | Cens. | C1 − finest |
|---|---|---|---|---|---|---|---|---|---|
| WC | 1 ms (direct) | 0.508 | −0.054 | −0.191 | 0.151 | −0.065 | 8.305 | 0.731 | −0.127 (−0.185, −0.070) |
| | 1 ms | 0.511 | −0.057 | −0.190 | 0.151 | −0.065 | 8.305 | 0.731 | −0.124 (−0.179, −0.070) |
| | 1/2 ms | 0.673 | −0.122 | −0.248 | 0.225 | −0.123 | 8.868 | 0.815 | 0.038 (−0.006, 0.082) |
| | 1/4 ms | 0.673 | −0.119 | −0.258 | 0.216 | −0.143 | 9.134 | 0.856 | 0.038 (0.008, 0.067) |
| | 1/8 ms | 0.666 | −0.124 | −0.263 | 0.212 | −0.155 | 9.249 | 0.875 | 0.031 (0.008, 0.053) |
| | 1/16 ms | 0.636 | −0.136 | −0.250 | 0.193 | −0.157 | 9.307 | 0.885 | reference |
| Epi A | sub 2 | 0.079 | 0.025 | −0.021 | −0.028 | 0.020 | 5.194 | 0.050 | 0.004 (0.001, 0.007) |
| | sub 4 | 0.077 | 0.023 | −0.021 | −0.028 | 0.020 | 5.176 | 0.050 | 0.002 (−0.001, 0.004) |
| | sub 8 | 0.075 | 0.024 | −0.021 | −0.027 | 0.020 | 5.174 | 0.050 | 0.000 (−0.002, 0.003) |
| | sub 16 | 0.075 | 0.023 | −0.021 | −0.027 | 0.020 | 5.170 | 0.050 | reference |
| Epi B | sub 2 | 0.568 | −0.321 | −0.321 | 0.154 | −0.110 | 5.194 | 0.050 | 0.001 (−0.005, 0.007) |
| | sub 4 | 0.570 | −0.310 | −0.322 | 0.153 | −0.109 | 5.176 | 0.050 | 0.003 (−0.002, 0.008) |
| | sub 8 | 0.566 | −0.301 | −0.321 | 0.154 | −0.109 | 5.174 | 0.050 | −0.000 (−0.005, 0.005) |
| | sub 16 | 0.566 | −0.302 | −0.322 | 0.155 | −0.109 | 5.170 | 0.050 | reference |

**Table S16. Exploratory extension: audit of the Learn-then-Test certification rule (X7).** 200 independent calibration sets per setting; errors are draws in which some certified slice had a true mean benefit $\leq 0$ in the reference population (8192 histories). Clopper–Pearson 95% interval in percent; nominal level $\delta = 0.10$. Calibration and deployment are exchangeable in every setting. Source: `V4_RESULTS.json` (`x7.*`), `x7_ltt_draws.csv`.

| Setting | Ref. benefit | Variant | Errors | CP 95% (%) | Any certified (%) | Mean slices | Selected-set errors |
|---|---|---|---|---|---|---|---|
| WC nominal | 0.551 | As used | 0/200 | 0.0–1.8 | 35.5 | 0.500 | 0 |
| | | History-level $t$ | 0/200 | 0.0–1.8 | 34.5 | 0.470 | 0 |
| | | Regime sign-flip | 0/200 | 0.0–1.8 | 35.5 | 0.495 | 0 |
| | | Training-score edges | 0/200 | 0.0–1.8 | 35.5 | 0.505 | 0 |
| WC, 25 ms delay throughout | −1.178 | As used | 2/200 | 0.1–3.6 | 1.0 | 0.010 | 2 |
| | | History-level $t$ | 2/200 | 0.1–3.6 | 1.0 | 0.010 | 2 |
| | | Regime sign-flip | 1/200 | 0.0–2.8 | 0.5 | 0.005 | 1 |
| | | Training-score edges | 1/200 | 0.0–2.8 | 0.5 | 0.005 | 1 |
| Epileptor A | 0.071 | As used | 0/200 | 0.0–1.8 | 14.5 | 0.170 | 0 |
| | | History-level $t$ | 0/200 | 0.0–1.8 | 14.0 | 0.165 | 0 |

| Setting | Ref. benefit | Variant | Errors | CP 95% (%) | Any certified (%) | Mean slices | Selected-set errors |
|---|---|---|---|---|---|---|---|
| | | Regime sign-flip | 0/200 | 0.0–1.8 | 14.5 | 0.170 | 0 |
| | | Training-score edges | 0/200 | 0.0–1.8 | 13.5 | 0.165 | 0 |

**Table S17. Exploratory extension: endpoint trade-offs (X1, 20 cohorts, count 50%).** Each ranking minus count-matched random allocation on each endpoint (lower is better for duration, burden and recurrence; input is delivered model input), mean (95% $t$ interval). Burden is integrated supra-threshold activity and includes activity driven by the excitatory input. Source: `V4_RESULTS.json` (`x1.mo_*`, `x1.always_minus_never_*`).

| Horizon | Ranking | Duration | Burden | Recurrence | Input |
|---|---|---|---|---|---|
| 10 s | Privileged duration | −0.246 (−0.258, −0.234) | −0.364 (−0.399, −0.330) | 0.026 (0.024, 0.027) | 0.051 (0.035, 0.066) |
| 10 s | Privileged burden | −0.198 (−0.211, −0.185) | −0.458 (−0.497, −0.419) | 0.019 (0.018, 0.021) | −0.126 (−0.141, −0.110) |
| 10 s | Privileged recurrence | 0.223 (0.212, 0.234) | 0.334 (0.298, 0.371) | −0.025 (−0.026, −0.024) | −0.078 (−0.091, −0.065) |
| 10 s | Learned duration | −0.076 (−0.092, −0.060) | −0.112 (−0.163, −0.062) | 0.008 (0.006, 0.010) | −0.004 (−0.020, 0.013) |
| 10 s | Learned burden | −0.079 (−0.092, −0.067) | −0.268 (−0.307, −0.229) | 0.008 (0.007, 0.010) | −0.014 (−0.031, 0.003) |
| 10 s | Learned recurrence | 0.064 (0.047, 0.081) | 0.081 (0.036, 0.126) | −0.007 (−0.009, −0.005) | −0.017 (−0.038, 0.003) |
| 10 s | Learned composite | −0.066 (−0.080, −0.051) | −0.217 (−0.249, −0.184) | 0.007 (0.006, 0.009) | −0.023 (−0.040, −0.006) |
| 10 s | Always − never | −0.535 (−0.566, −0.503) | 0.631 (0.543, 0.720) | 0.055 (0.051, 0.059) | – |
| 40 s | Privileged duration | −0.751 (−0.792, −0.711) | −0.902 (−1.037, −0.768) | 0.013 (0.011, 0.014) | 0.078 (0.065, 0.091) |
| 40 s | Privileged burden | −0.551 (−0.602, −0.499) | −1.030 (−1.175, −0.885) | 0.008 (0.007, 0.010) | −0.118 (−0.133, −0.103) |
| 40 s | Privileged recurrence | 0.535 (0.499, 0.571) | 0.621 (0.493, 0.749) | −0.012 (−0.013, −0.011) | −0.079 (−0.088, −0.070) |
| 40 s | Learned duration | −0.148 (−0.200, −0.096) | −0.138 (−0.236, −0.039) | 0.002 (0.001, 0.003) | 0.011 (−0.004, 0.025) |
| 40 s | Learned burden | −0.207 (−0.256, −0.157) | −0.498 (−0.627, −0.370) | 0.004 (0.003, 0.005) | 0.001 (−0.016, 0.017) |
| 40 s | Learned recurrence | 0.081 (0.015, 0.147) | 0.066 (−0.058, 0.190) | −0.001 (−0.003, −0.000) | −0.018 (−0.034, −0.001) |
| 40 s | Learned composite | −0.201 (−0.248, −0.155) | −0.431 (−0.528, −0.334) | 0.004 (0.003, 0.005) | 0.000 (−0.017, 0.018) |
| 40 s | Always − never | −1.389 (−1.512, −1.266) | 1.321 (1.030, 1.612) | 0.016 (0.014, 0.019) | – |

**Table S18. Exploratory extension: prospective input budget (X1 20 cohorts, X2 12 cohorts).** Threshold rules set on calibration data so that predicted input stays within a budget $b$ times the mean observed input among treated calibration events. Duration of each rule minus budget-matched random treatment at 10 and 40 s (negative favours the rule), realized test input as a ratio to the budget, and coverage. Source: `V4_RESULTS.json` (`x*.prospective.*`).

| Set | $b$ | Score | vs random, 10 s | vs random, 40 s | Input / budget | Coverage |
|---|---|---|---|---|---|---|
| X1 | 0.25 | Benefit per input | −0.064 (−0.079, −0.048) | −0.114 (−0.167, −0.060) | 0.998 (0.904, 1.092) | 0.321 |
| | | Benefit | −0.063 (−0.078, −0.047) | −0.163 (−0.219, −0.107) | 0.972 (0.874, 1.069) | 0.259 |
| | | Severity | 0.079 (0.068, 0.090) | 0.146 (0.109, 0.182) | 1.136 (1.016, 1.256) | 0.199 |
| | | Per input − benefit | −0.001 (−0.008, 0.006) | 0.049 (0.026, 0.073) | | |
| | 0.5 | Benefit per input | −0.073 (−0.089, −0.057) | −0.170 (−0.229, −0.110) | 0.956 (0.905, 1.006) | 0.519 |

| Set | $b$ | Score | vs random, 10 s | vs random, 40 s | Input / budget | Coverage |
|---|---|---|---|---|---|---|
| | | Benefit | −0.067 (−0.084, −0.051) | −0.185 (−0.238, −0.132) | 0.974 (0.915, 1.033) | 0.488 |
| | | Severity | 0.099 (0.081, 0.116) | 0.154 (0.100, 0.208) | 1.072 (0.994, 1.150) | 0.425 |
| | | Per input − benefit | −0.006 (−0.013, 0.001) | 0.015 (−0.014, 0.044) | | |
| X2 | 0.25 | Benefit per input | −0.084 (−0.112, −0.056) | −0.198 (−0.284, −0.112) | 0.940 (0.840, 1.041) | 0.304 |
| | | Benefit | −0.073 (−0.101, −0.046) | −0.217 (−0.305, −0.128) | 0.919 (0.791, 1.047) | 0.240 |
| | | Severity | 0.079 (0.058, 0.101) | 0.106 (0.029, 0.184) | 1.014 (0.657, 1.371) | 0.182 |
| | | Per input − benefit | −0.010 (−0.026, 0.005) | 0.019 (−0.027, 0.065) | | |
| | 0.5 | Benefit per input | −0.088 (−0.120, −0.056) | −0.262 (−0.372, −0.153) | 0.940 (0.884, 0.996) | 0.503 |
| | | Benefit | −0.077 (−0.107, −0.048) | −0.273 (−0.376, −0.169) | 0.936 (0.883, 0.990) | 0.461 |
| | | Severity | 0.096 (0.058, 0.135) | 0.060 (−0.044, 0.165) | 1.023 (0.832, 1.214) | 0.411 |
| | | Per input − benefit | −0.010 (−0.018, −0.003) | 0.011 (−0.022, 0.043) | | |

**Table S19. Exploratory extension: alarm rates of delay monitors (X5, 10 cohorts).** Fraction of 500 deployment batches raising an alarm, with limits set from 500 nominal batches at a 5% false-alarm rate; mean (95% $t$ interval). All delays are in `x5_monitor_power.csv`. Source: `V4_RESULTS.json` (`x5.monitor.*`).

| Monitor | B25, 5 ms | B25, 10 ms | B25, 25 ms | B25, 50 ms | B100, 5 ms | B100, 10 ms | B100, 25 ms | B100, 50 ms |
|---|---|---|---|---|---|---|---|---|
| Novelty filter | 0.01 (−0.00, 0.03) | 0.01 (−0.00, 0.02) | 0.01 (0.00, 0.02) | 0.02 (−0.00, 0.04) | 0.02 (−0.00, 0.04) | 0.02 (0.00, 0.03) | 0.02 (0.00, 0.03) | 0.06 (−0.03, 0.15) |
| Feature energy distance | 0.06 (0.05, 0.06) | 0.05 (0.04, 0.06) | 0.05 (0.04, 0.06) | 0.05 (0.04, 0.06) | 0.05 (0.04, 0.07) | 0.05 (0.03, 0.06) | 0.05 (0.04, 0.06) | 0.05 (0.04, 0.07) |
| Input, first 250 ms | 0.10 (0.06, 0.15) | 0.05 (0.03, 0.07) | 1.00 (1.00, 1.00) | 0.85 (0.82, 0.89) | 0.19 (0.10, 0.28) | 0.10 (0.03, 0.17) | 1.00 (1.00, 1.00) | 1.00 (1.00, 1.00) |
| Input, first 500 ms | 0.11 (0.08, 0.14) | 0.04 (0.02, 0.06) | 1.00 (1.00, 1.00) | 0.93 (0.91, 0.95) | 0.23 (0.18, 0.28) | 0.08 (0.03, 0.13) | 1.00 (1.00, 1.00) | 1.00 (1.00, 1.00) |
| Treated-outcome residual | 0.12 (0.09, 0.14) | 0.27 (0.21, 0.34) | 0.49 (0.36, 0.62) | 0.34 (0.24, 0.45) | 0.36 (0.23, 0.49) | 0.79 (0.67, 0.92) | 0.98 (0.96, 1.00) | 0.90 (0.83, 0.98) |
| AIPW effect | 0.09 (0.07, 0.11) | 0.17 (0.12, 0.22) | 0.27 (0.21, 0.33) | 0.21 (0.14, 0.27) | 0.21 (0.15, 0.28) | 0.54 (0.40, 0.67) | 0.81 (0.72, 0.90) | 0.66 (0.53, 0.79) |

**Table S20. Exploratory extension: severity–benefit association by horizon and its within-regime part (X1 20 cohorts, X2 12 cohorts).** Disattenuated correlation $\rho$, errors-in-variables slope $\beta$, total and within-regime cross-bank covariance of untreated duration and benefit, within-regime share of benefit variance (ratio of cohort means, %), untreated censoring fraction, and $\rho_h - \rho_{10}$, mean (95% $t$ interval). Source: `V4_RESULTS.json`; $\rho_h - \rho_{10}$ from `V4_DERIVED.json` (kernel `opto-v4-f2-derived-r01`).

| Set | Horizon | $\rho$ | $\beta$ | cov total | cov within | Within var. (%) | Cens. | $\rho_h - \rho_{10}$ |
|---|---|---|---|---|---|---|---|---|
| X1 | 10 s | −0.127 (−0.162, −0.093) | −0.039 (−0.050, −0.028) | −0.250 (−0.315, −0.184) | 0.027 (0.019, 0.035) | 3.0 | 0.706 | – |
| | 20 s | −0.109 (−0.138, −0.080) | −0.027 (−0.034, −0.020) | −1.002 (−1.259, −0.744) | 0.099 (0.066, 0.132) | 3.3 | 0.619 | 0.018 (0.004, 0.032) |
| | 40 s | −0.079 (−0.104, −0.054) | −0.015 (−0.020, −0.010) | −2.900 (−3.788, −2.012) | 0.351 (0.199, 0.502) | 3.9 | 0.536 | 0.048 (0.020, 0.077) |
| X2 | 10 s | −0.128 (−0.220, −0.036) | −0.042 (−0.073, −0.011) | −0.262 (−0.450, −0.073) | 0.052 (0.023, 0.081) | 4.2 | 0.702 | – |
| | 20 s | −0.107 (−0.195, −0.020) | −0.024 (−0.047, −0.002) | −0.955 (−1.810, −0.099) | 0.233 (0.093, 0.373) | 5.9 | 0.618 | 0.020 (−0.014, 0.055) |
| | 40 s | −0.070 (−0.155, 0.015) | −0.009 (−0.026, 0.008) | −1.831 (−5.110, 1.448) | 0.949 (0.283, 1.616) | 7.9 | 0.539 | 0.058 (0.002, 0.113) |

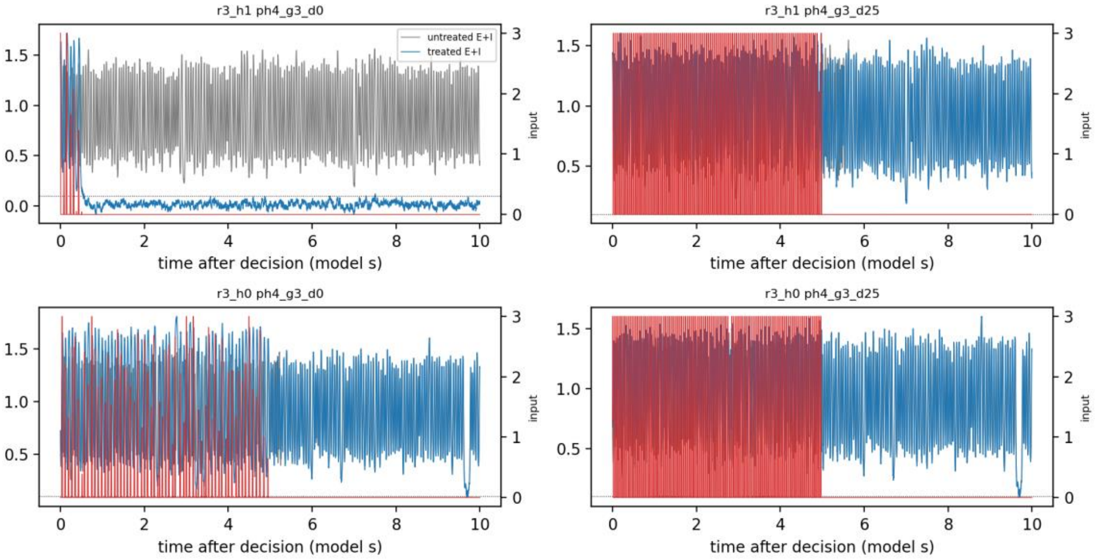


**Figure S1. Example dynamics under the confirmatory controller without delay (left) and with a 25 ms sensing delay (right)** (Wilson–Cowan model, X5 cohort 0, regime 3; histories with the largest (top) and smallest (bottom) benefit among eight traced histories in the nominal cell). Grey: untreated $E + I$; blue: treated $E + I$; red: delivered input (right axis); dotted line: activity threshold. Without delay, stimulation ends the top event within about 0.5 model s; with the delay, input pulses at its cap through the whole stimulation window and the event continues. In the bottom history stimulation did not end the event even without delay. Rendered by the analysis kernel `opto-v4-a2-analysis-r01`.

### Material moved from the main text

#### Results S5. Detailed results from the earlier 10 December version

The paragraphs below were in the main text of the earlier 10 December version. They are reproduced with cross-references updated. Headings that stated conclusions were replaced by neutral headings, one sentence on the development scan was extended to point to the second extension’s fixed-input result, and two sentences were softened (“accounted for” became “predicted”; a sentence stating that the harm’s recovery was predicted by a phase mechanism now states the result only). Labels: confirmatory secondary analyses unless marked as first extension.

**Horizon truncation in development data.** The 10 s horizon truncates many events. The confirmatory outputs do not tabulate how many, but in development run D1, which used the same WC configuration, 70.4% of untreated and 65.0% of treated continuations had not returned to low activity by the horizon, and the two arms had identical outcomes in 66.5% of paired futures (Note S1). In that model the endpoint therefore largely records whether an event ends within 10 s, and the measurable benefit is capped for events that would last much longer.

Stimulation shortened the restricted duration without reducing every measure of activity (Table S13). In the WC test population, always-on stimulation reduced active time from 8.717 to 8.359 model s but increased activity burden from 7.688 to 8.320 and the fraction of continuations with recurrence from 0.278 to 0.333; burden rose with always-on stimulation in every WC population. Epileptor controller A left burden and recurrence almost unchanged (burden 5.574 and 5.561; recurrence 0.100 and 0.101), whereas controller B reduced burden to 4.984 and raised recurrence to 0.233. The excitatory WC controller therefore ends episodes sooner while adding activity, a trade-off the primary endpoint does not register. Even always-on stimulation lengthened some events: 9.4% of WC and 17.8% of Epileptor B paired futures were longer with stimulation by more than 0.25 time units.

Both Epileptor configurations passed the prespecified adequacy gate comparing Heun sub-steps 2 and 8. Mean differences were 0.016 s-eq for untreated duration, 0.017 (controller A) and 0.018 (B) for treated duration, and −0.001 and −0.002 for benefit, with eligibility agreement 0.97 (Results S1). The gate tests point estimates against 0.05 s-eq; the corresponding 95% intervals extend to about ±0.07. The gate is therefore coarser than the P4 contrast (0.023 s-eq), and passing it does not show that P4 is robust to the step size. The WC model is not step-converged. In development run D2, halving the step twice (1 to 0.25 ms) raised the eligible fraction from 0.449 to 0.543 and mean untreated duration from 7.68 to 8.69 model s, and changed average benefit from 0.592 to 0.837 and then 0.783. The WC results therefore describe the 1 ms discrete-time system; a refined-step replication is reported below.

To understand the primary contrasts we compared each ranking with random allocation of the same number of events (Fig. S2; Tables S4 and S5). A privileged ranking by estimated untreated duration indicates how untreated severity is associated with benefit in each configuration. In the WC model this ranking was worse than random by 0.165 model s (95% CI 0.150 to 0.179), so, within the 10 s horizon, events that would last longest tended to respond least. This association is specific to the restricted endpoint and may partly reflect truncation (Methods). The same pattern held for Epileptor controller B (−0.147 s-eq). For controller A the association was positive: privileged severity ranking improved on random allocation by 0.027 s-eq, more than the privileged benefit ranking (0.022 s-eq). The privileged benefit ranking is therefore not an upper bound. Its bank-C estimates are noisy, and in controller A benefit varied little between events and was strongly correlated with untreated duration in development data.

A post hoc look at the development scan used to choose controller B is consistent with controller phase influencing the sign of this association (Fig. S2d), although in the scan phase also changed the input delivered and the recurrence rate. With input fixed by design, the second extension found that in the WC model phase changed the size but not the sign of the effect (main text). At target phase $\pi$, privileged severity ranking beat random at all three actuator scales (+0.018 to +0.037 s-eq); at phase 0 it did worse than random (down to −0.113 s-eq) or about the same (−0.006 at the largest scale). These are development data without cohort replication. Learned rankings followed the privileged ones: learned severity ranking was worse than random in WC (−0.032, 95% CI −0.058 to −0.006) and Epileptor B (−0.172), and better than random in Epileptor A (+0.025). In Epileptor A, ranking by the predicted treated outcome was worse than random by the same margin (−0.025), consistent with the positive association there: events predicted to end soon with stimulation tended to end soon without it. Whether outcome prediction can stand in for effect estimation depends on such structure [11]. Epileptor A had the smallest average effect relative to untreated duration (0.074 of 5.08 s-eq), and its benefit predictions carried almost no information (benefit ranking 0.002 s-eq better than random; calibration slope 0.005). P4 therefore shows mainly that benefit could not be learned at this level of heterogeneity.

Gains from learned rankings were small relative to the effect of stimulation (Fig. S3). In the WC model with count matching, benefit ranking improved on random allocation by 0.023 model s (95% CI 0.0005 to 0.045) at 256 training regimes and 0.076 model s at 1024, against an average stimulation effect of 0.535 model s and a privileged benefit reference of 0.246 model s. Severity ranking was worse than random at both sizes (−0.032 and −0.047) and more so under input matching (−0.095 and −0.114), because events predicted to last longest also received more input. A severity model trained on the untreated outcome of every training history, which a real experiment could not observe, did no better (−0.042 at 256 regimes), so the deficit does not come from the arm model seeing only half of the data. Averaged over the 101 input fractions of the outcome–input frontier, the benefit-ranking curve lay below the severity-ranking curve by 0.078 model s (0.063 to 0.094) at 256 and 0.118 (0.101 to 0.135) at 1024 training regimes. With 64 training regimes the two rankings were indistinguishable under count matching (difference +0.029, 95% CI −0.006 to 0.064), although input matching still favoured benefit ranking (−0.052, −0.079 to −0.025). At 256 training regimes the permuted-assignment control was close to random (−0.012, −0.035 to 0.010). Predicted benefit was poorly calibrated, with mean calibration slopes of 0.07 and 0.18 at 256 and 1024 regimes (Table S7). Ridge learners showed the same direction with smaller differences (−0.022, 95% CI −0.054 to 0.011, at 256 regimes; −0.073 at 1024).

Ranking by the predicted treated outcome alone ($-\widehat{m}_1$), which uses no more fitted models than severity ranking, did at least as well as the benefit difference in the WC model (0.053 versus 0.023 at 256 regimes; 0.084 versus 0.076 at 1024). In Epileptor B it did better at 256 regimes (0.182 versus 0.146) but not at 1024 (0.179 versus 0.207), where the S- and DR-learners did best (0.266 and 0.260). This comparison was not prespecified, and it does not generalize across configurations: in Epileptor A the treated-outcome ranking was worse than random (the main text). Under input matching it also gains from implicit cost-awareness, because events predicted to end soon under stimulation use less input. Where it did well, the result is consistent with the argument that ranking by a predicted outcome can beat ranking by a noisy estimated effect [11]. In Epileptor B, benefit ranking beat severity ranking by 0.319 s-eq (95% CI 0.288 to 0.349) at 256 regimes, 0.530 with input matching and 0.378 at 1024 regimes; they are in second-equivalents, to which the 0.25 scale does not apply. With controller A, input matching reversed the primary result in favour of benefit ranking (−0.006, 95% CI −0.009 to −0.004). Rankings trained on WC data did not transfer to the Epileptor (controller B: benefit ranking 0.020 s-eq over random, 95% CI −0.031 to 0.070; Table S9), although the treated-outcome ranking retained a small gain (0.057, 0.034 to 0.080).

In the refined-step WC replication (0.25 ms, 8 cohorts), benefit ranking beat severity ranking by 0.147 model s (95% CI 0.088 to 0.205) with count matching and 0.271 (0.237 to 0.305) with input matching, and the average stimulation effect rose to 0.845. The direction held, but the input-matched interval spans the 0.25 scale, so its classification under the protocol rule is indeterminate (Table S10).

In the nominal WC test population, the LTT gate certified on average 0.55 of five slices (main-text Fig. 5a; main-text Table 2). Only 8 of 20 cohorts treated any events, and overall coverage was 10.9%. None of the eight selecting cohorts had a selected set with net-harmful mean benefit. The LTT guarantee is unconditional over cohorts, and a cohort that certifies nothing cannot err, so the matching check is 0 of 20 (two-sided 95% Clopper–Pearson upper bound 0.168 [10]); conditional on selecting, the bound for 0 of 8 is about 0.37, a rate LTT does not control. The check has little power: at a true error rate of exactly 0.10, 0 of 20 would be observed with probability about 0.12. It also uses estimated test-set means rather than the calibration slice means to which the guarantee refers. Nor does it show that individual events benefited: within selected sets, 11.6% of paired future realizations were prolonged by more than 0.25 model s, slightly more than the 9.4% under always-on stimulation. These fractions depend on the common-random-number coupling and could not be identified in an experiment. The gates gave up most of the benefit of stimulation. Relative to never stimulating, durations fell by 0.535 model s with always-on stimulation, 0.376 with the point gate, 0.129 with the bootstrap gate and 0.082 with LTT, so LTT left events 0.453 model s (0.411 to 0.495) longer than always stimulating. The conformal gate abstained on every event. With Epileptor controller A the LTT gate certified no slice in any cohort and never stimulated. In Epileptor B it treated 60% of events, again without net-harmful selections in the 11 selecting cohorts; 13.2% of paired futures in the selected sets were prolonged by more than 0.25 s-eq, against 17.8% under always-on stimulation, and events were 0.122 s-eq (0.017 to 0.227) longer than with always-on stimulation. When the average effect is positive, as in these nominal populations, abstention mainly gives up benefit.

A sensing delay made stimulation harmful on average. Average benefit fell from +0.535 model s to −0.644 at 10 ms and −1.177 at 25 ms, and the input delivered by always-on stimulation rose from 1.14 to 3.88 model units at 25 ms but only to 1.25 at 10 ms, where the effect had already reversed (main-text Fig. 5c; Table S11). The gates, calibrated on nominal data, kept treating their highest-ranked events. LTT coverage barely changed (0.104 at 25 ms), but the mean input it delivered per eligible history rose from 0.106 model units in the nominal subsample to 0.134 at 10 ms and 0.402 at 25 ms. Every LTT cohort that selected events had a net-harmful selected set (8 of 8 at both delays), giving the P5 increase of 0.152 model s; the point and bootstrap gates had net-harmful selections in all 20 cohorts (main-text Table 2). Benefit ranking also became worse than severity ranking under delay (+0.202 model s, 95% CI 0.158 to 0.246, at 10 ms; +0.337, 0.267 to 0.406, at 25 ms).

Net-harmful selections also occurred under changes that left average benefit positive, usually in a minority of cohorts (Table S12). A 25% increase in sensor gain produced them most often (LTT 3 of 7 selecting cohorts, bootstrap 9 of 18, point and isotonic gates 3 of 20 each, always-on 1 of 20). With

10% missing samples they occurred in 1 of 8 LTT, 2 of 11 bootstrap, 2 of 20 point and 1 of 20 isotonic cohorts; with added observation noise in 1 of 8 bootstrap and 1 of 4 recertified-LTT cohorts; and with sensor gain 0.75 in 2 of 20 bootstrap cohorts.

The delay changed the treatment actually delivered, and therefore $Y(1)$, while $Y(0)$ and the pre-action features were essentially unchanged. Under the 25 ms delay, always-on stimulation raised burden to 8.902 (7.648 untreated) and active time to 9.435 model s (8.728), while recurrence fell to 0.182 (0.274), presumably because fewer events reached the low state from which recurrence is counted. The extensions examined the delay effect further (main text). At the controller’s 20 Hz design frequency, 25 ms is half a cycle, so the delayed controller would target the opposite phase; 10 ms is 0.4 of a cycle. Earlier modelling has shown that feedback delay can turn suppression into amplification [12]. The target phase is also nominal: the high-pass filter and the broad matched filter shift the phase actually stimulated by amounts that depend on each event’s frequency. The Epileptor scan is not a direct parallel, because the two models differ in their recorded signal and in the polarity of actuation.

**Amplitude controller: phase, gain and delay (first extension).** Across 24 combinations of target phase and gain in the WC model, stimulation shortened events in only five, all with target phase $3\pi/4$ or $\pi$. It lengthened them in 18, by up to 1.096 model s; the remaining cell’s interval included zero (Fig. S6a). The severity–benefit slope varied with phase from −0.073 to +0.532. It was negative or near zero in the beneficial cells and positive in the harmful ones (Fig. S6b). Delivered input also varied with phase, so we tested phase with log delivered input held in the model. The two delivered-phase coefficients remained jointly significant (K3; mean cosine coefficient 0.226, sine −0.011). Delivered phase also predicted the effect of delay. A 25 ms delay moved the delivered phase from 2.55 to 0.46 rad and the average benefit from +0.539 to −1.078 model s; delivered input rose from 1.18 to 3.89 model units (Fig. S6c). Average benefit in each delay cell was predicted from the phase cells at its delivered phase with a mean absolute error of 0.098 model s, against 1.427 for a constant prediction. The harm partly recovered from 25 to 50 ms delay (K4: +0.204 model s), as the delivered phase moved further to 1.36 rad. The relation between delay and delivered phase was not linear. The phase changed by 3.58 rad over the first 15 ms and by 1.51 rad over the next 35 ms. A single slope (0.094 rad/ms) therefore summarizes it poorly (Note S3). In the Epileptor, average benefit and the slope $\beta$ also varied with delivered phase (Fig. S6d,e). The a priori controller A sat at a phase where benefit was small and the association positive, and controller B near the most negative association, where benefit was large. This sweep was not part of the key family and is descriptive.

**Batch monitors (first extension).** In batches of 100 events, the novelty filter and the feature energy distance raised alarms at about their 5% false-alarm rate under every delay (25 ms: 1.7% and 5.1%; Fig. S7c; Table S19). Delivered input in the first 250 or 500 ms detected delays of 15 ms or more almost always (25 ms: 100%). It barely detected a 10 ms delay (9.8% and 7.7%), at which stimulation was already harmful. The treated-outcome residual detected the 10 ms delay in 79% of batches (66.8 to 91.7%) and the 25 ms delay in 98%. The AIPW effect estimate detected them in 54% and 81%. With batches of 25 events, the outcome residual detected the 10 ms delay in only 27% of batches. Detecting a harmful change through outcomes therefore takes on the order of a hundred randomized events. An input monitor is faster, but only when the change alters the input delivered.

**Numerical convergence (first extension).** In the WC model, none of the five quantities met the convergence criterion at the confirmatory 1 ms step (Fig. S7a). Relative to 1/16 ms, the 1 ms system had a lower average benefit (0.508 versus 0.636 model s; difference −0.127, −0.185 to −0.070) and a shorter untreated duration (8.31 versus 9.31 model s). Its learned-benefit advantage over severity ranking was smaller (−0.054 versus −0.136), and its severity–benefit slope weaker (−0.065 versus −0.157). The privileged benefit contrast met the criterion from 1/2 ms, and the privileged severity contrast from 1/4 ms. The average benefit, the learned ranking contrast and the untreated duration did not meet it at any level tested. Every contrast had the same sign at every step size, and the differences ran in the direction of the confirmatory conclusions: at finer steps benefit ranking gained more over severity ranking, and the association was more negative. The direct and recursive evaluations of the controller filter at 1 ms gave the same policy contrasts (largest mean difference 0.003 model s). In the

Epileptor, the average benefit and the privileged contrasts met the criterion at the confirmatory two sub-steps for both controllers, as did the learned ranking contrast for controller A. For controller B the learned ranking contrast did not meet the criterion at any level (Fig. S7b). Its differences were small (−0.019 s-eq at two sub-steps, −0.041 to 0.003), but their intervals exceeded the ±0.01 tolerance. The mean untreated duration did not converge within ±0.01 s-eq in either Epileptor configuration (difference 0.024 at two sub-steps).

**Endpoints and a prospective budget (first extension).** Always-on stimulation shortened events (by 0.535 model s at 10 s) but increased activity burden (by 0.631) and the probability of recurrence after termination (by 0.055; X1). The protocol defines burden as integrated supra-threshold activity, which includes activity driven by the excitatory input. Rankings that optimized duration or recurrence worsened the other (Table S17). A privileged ranking by duration benefit at count 50% shortened events by 0.246 model s relative to random but raised recurrence by 0.026. A ranking by recurrence benefit lowered recurrence by 0.025 but lengthened events by 0.223 model s. An equal-weight composite of learned benefits improved duration (−0.066) and burden (−0.217) relative to random, and still increased recurrence slightly (+0.007). Under a prospective input budget, set using only training and calibration data, the benefit-per-input threshold rule beat budget-matched random treatment (K5: −0.073 model s; X2 −0.088, −0.120 to −0.056). Its realized input was 0.96 (0.91 to 1.01) times the budget. It did not beat a threshold on benefit alone (difference −0.006, −0.013 to 0.001), and at the 25% budget it was worse at 40 s (+0.049, 0.026 to 0.073). A threshold on predicted severity was worse than random (by 0.099 model s) and overspent the 25% budget (input ratio 1.14, 1.02 to 1.26; Table S18).

**Implementation checks (first extension).** The extended simulator reproduced the confirmatory branch outputs bit for bit in all checked settings (472 WC branches per setting; 144 Epileptor branches per controller). A second implementation written from the specification gave identical durations in all branches at target phase 0 and gain 6, in 99.6% of branches with a 25 ms delay and in 97.5% at the confirmatory phase and gain. In the remaining branches, rounding-level differences in the controller’s filter changed single stimulated trajectories by up to 6.2 model s (mean absolute difference 0.056). Individual stimulated trajectories are therefore sensitive to rounding, while history means and policy contrasts are not appreciably affected.

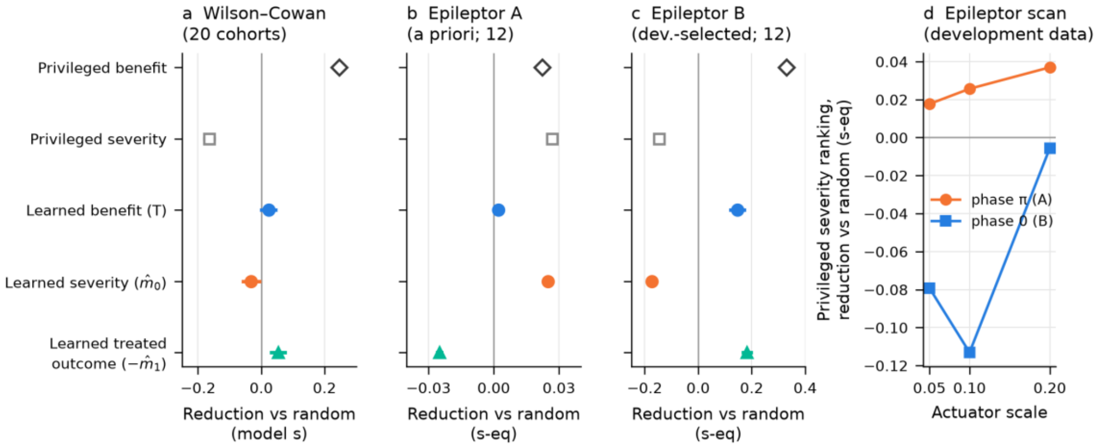


**Figure S2. Severity ranking helps or hurts depending on the system and controller (confirmatory secondary analyses; main-text Fig. 3 of the earlier 10 December version).** (a–c) Reduction in mean restricted duration relative to random allocation of the same number of events (count matching, half of eligible events, GBM learners, 256 training regimes); positive is better. Open markers are privileged references; filled markers are learned rankings. Bars are 95% $t$ intervals across cohorts. Units are model seconds in (a) and second-equivalents in (b, c). Controller B in (c) was selected using development data. (d) Privileged severity ranking relative to random in the six-cell Epileptor development scan (single development run, no intervals), by actuator scale and controller target phase; development data, post hoc interpretation. Source data: `fig3_severity_benefit_source.csv`.

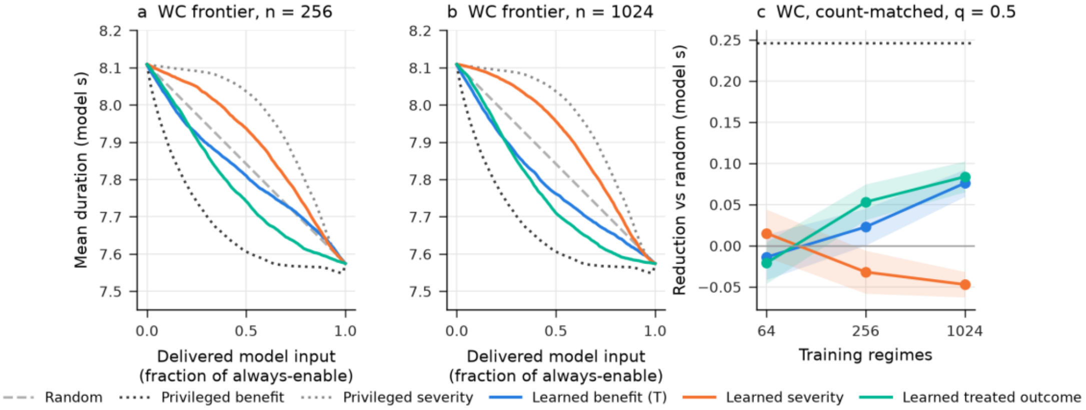


**Figure S3. Outcome–input frontiers and learning curves in the Wilson–Cowan model (confirmatory secondary analyses).** (a, b) Mean restricted duration as events are treated in rank order until a given fraction of the always-enable delivered model input is reached, for 256 (a) and 1024 (b) training regimes (GBM; means over 20 cohorts). Lower is better. Random allocation is the straight dashed line. Dotted curves are privileged references. The input axis uses realized delivered input and is a retrospective construction, not a deployable budget. (c) Reduction in duration relative to random allocation with count matching, by training size; shading shows 95% $t$ intervals; the dotted line is the privileged benefit reference. Source data: `fig4_frontiers_training_source.csv`.

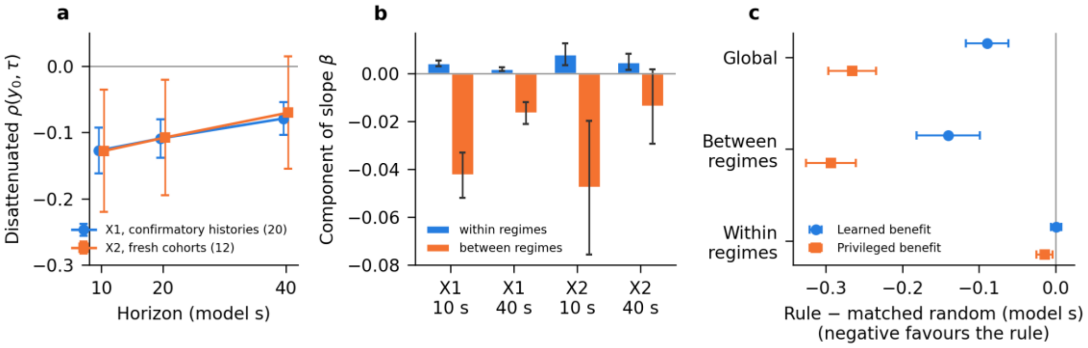


**Figure S4. First extension: horizon and the within/between-regime structure of the severity–benefit association** (Wilson–Cowan model; main-text Fig. 6 of the earlier 10 December version). (a) Disattenuated correlation between untreated duration and benefit at 10, 20 and 40 s (X1, 20 cohorts; X2, 12). (b) Within-regime and between-regime components of the cross-bank covariance of untreated duration and benefit, each divided by the mean untreated-duration variance. (c) Duration under three allocation rules at count 50% minus matched random allocation, at 10 s in X2. Bars are 95% $t$ intervals across cohorts. Source data: `figV4_1_association_source.csv` (kernel `opto-v4-f1-figures-r03`).

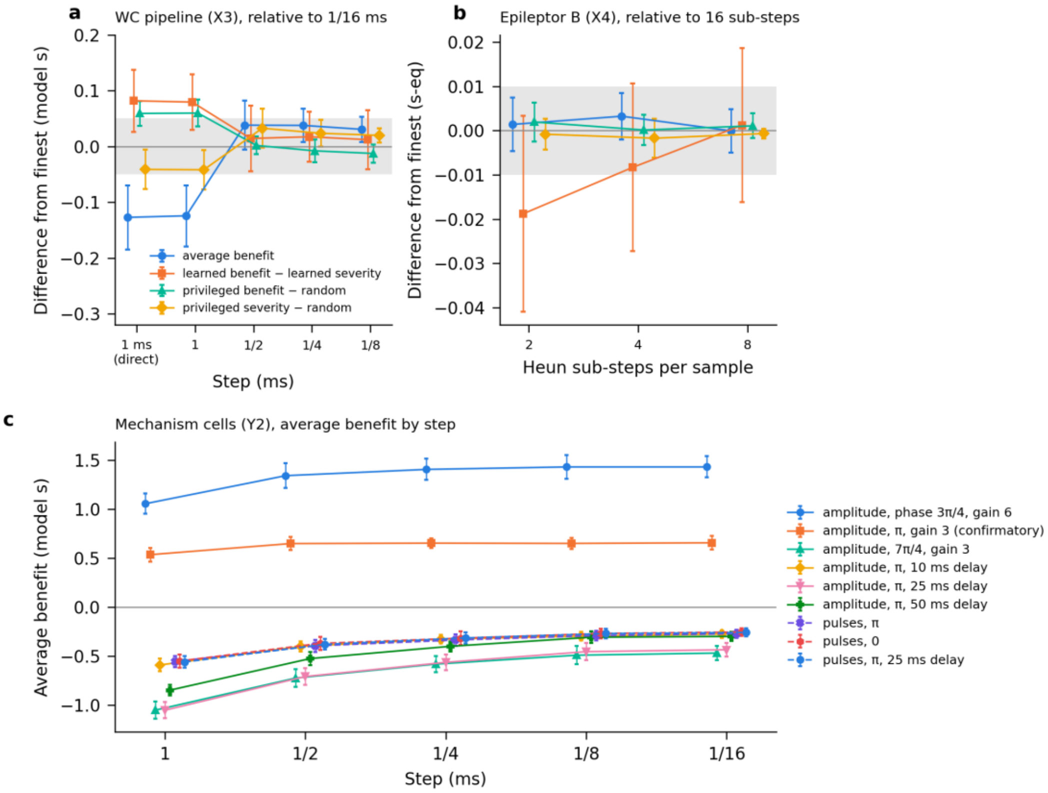


**Figure S5. Numerical robustness (first and second extensions).** (a) Wilson–Cowan pipeline on the X3 ladder (12 cohorts): difference of each quantity from its value at 1/16 ms; “1 ms (direct)” is the confirmatory evaluation; grey band, ±0.05 model s tolerance. (b) Epileptor controller B on the X4 ladder (10 cohorts), relative to 16 Heun sub-steps; grey band, ±0.01 s-eq. (c) Average benefit of the nine Y2 mechanism cells by step (12 cohorts); dashed lines are pulse-controller cells. Bars are 95% $t$ intervals across cohorts. Agreement with the finest level does not show that the finest level is converged. Source data: `fig7_robustness_source.csv` (kernel `opto-v5-f3-figures-r03`).

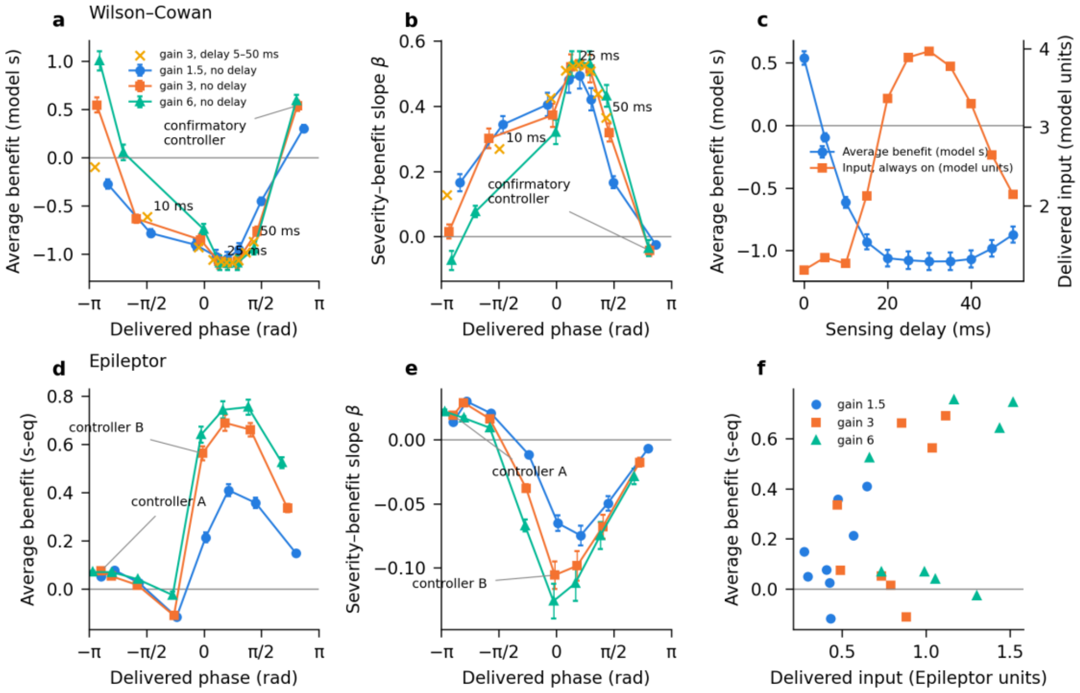


**Figure S6. First extension: delivered phase, gain and sensing delay for the amplitude controller** (main-text Fig. 7 of the earlier 10 December version). (a, b) WC average benefit and severity–benefit slope $\beta$ against delivered phase for eight target phases at three gains (lines) and sensing delays of 5–50 ms (crosses). (c) Average benefit and delivered input of always-on stimulation against sensing delay. (d, e) The same as (a, b) for the Epileptor, with controllers A and B marked. (f) Epileptor average benefit against delivered input. Points are means over 10 cohorts with 95% $t$ intervals. Delivered input varies between cells; with input fixed by design (main-text Fig. 4d,e) phase changed the size but not the sign of the effect. Source data: `figV4_2_wc_cells_source.csv`, `figV4_2_epi_cells_source.csv`.

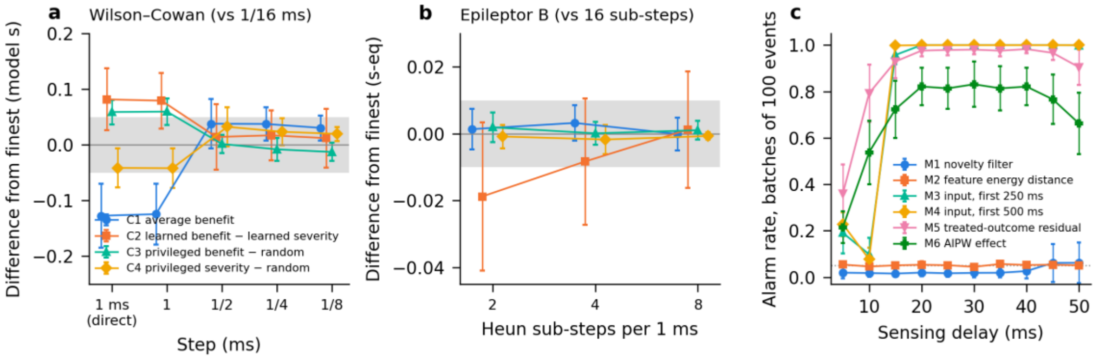


**Figure S7. First extension: numerical convergence and batch delay monitors** (main-text Fig. 8 of the earlier 10 December version). (a) WC: difference of each quantity from 1/16 ms (12 cohorts); grey band, ±0.05 model s. (b) Epileptor controller B relative to 16 Heun sub-steps (10 cohorts; ±0.01 s-eq). (c) Alarm rate of six monitors in batches of 100 randomized events against sensing delay, limits at a 5% false-alarm rate (dotted line). Bars are 95% $t$ intervals across cohorts. Source data: `x3_levels.csv`, `x4_levels.csv`, `figV4_3_monitors_source.csv`.

### Second exploratory extension

#### Note S4. Second-extension protocol, runs, deviations and checks

**Status.** Experiments Y1–Y5 were designed after the confirmatory and first-extension results, and after a further external critique, were known. They are exploratory relative to both, do not re-test P1–P5 or K1–K5, and are reported separately. Two design choices used first-extension results: the Y2 mechanism cells were chosen from a summary of the saved X5 and X6 cell statistics (the most beneficial and one of the most harmful amplitude-controller cells), and the equivalence margin for L5 (±0.05 model s) was chosen knowing the K1 interval. Y5 used fresh seeds, so L5 tests new data against a margin fixed before those data existed.

**Protocol.** Protocol `OPTO-V5-EXT-20261210` fixed experiments, sizes, seeds (stages 400–450; smoke runs on stages offset by 900), estimands, the five key tests L1–L5 and their Holm family, and decision rules. Its SHA-256 digest,

`c68196dcf6a18c6cb8b73147697e6dc01f1cf2cce00452966e327ac3fedc4f1a`

was computed inside the private Kaggle kernel `opto-v5-z0-register-r02`, which embedded the file and recorded the run time 2026-12-10 11:39:15 UTC; the local file still has this digest. A first registration kernel (r01) stopped at its digest check because the local file had Windows line endings after a local edit; the text was identical after line-ending normalization, and no production kernel was pushed before r02 completed. The kernel is private, so this is not a public registration. One smoke run on separate seed stages preceded the freeze; it was read only for errors, run time and the number of delivered pulses, and one guard against a missing interval was added afterwards.

**Designs.** Y1 (pulse controller): 10 cohorts, 128 test regimes × 4 histories, banks P16 + C16; eight assigned phases × 20 or 40 pulses without delay, 40 pulses at phase $\pi$ with 10, 25 and 50 ms delay, and the confirmatory amplitude controller on the same histories and futures. Y2 (step ladder): 12 cohorts, 128 regimes × 4 histories, P16 + C16, steps 1, 1/2, 1/4, 1/8 and 1/16 ms on one Brownian path, nine cells. Y3 (sequential monitors): 10 cohorts; training data 256 regimes × 4 histories with randomized assignment; a calibration pool of 256 regimes × 4 at no delay and a test pool of 1024 regimes × 4 at delays of 0, 5, 10, 15, 20 and 25 ms; GBM arm models refitted per cohort; 500 streams per cohort and scenario. Y4: within/between decomposition of the saved X5 and X6 outputs. Y5: 12 WC cohorts (training 1024 regimes × 4; test 64 regimes × 16 histories, P32 + C32) and 12 Epileptor cohorts per controller (P16 + C16), 10 s horizon.

**Runs.** Production: `opto-v5-y1-pulse`, `y2-lad-{a,b}`, `y3-mon`, `y5-wc`, `y5-epi-{a,b}` (all `-r01`), analysis `opto-v5-b2-analysis-r01`, verification `opto-v5-w1-verify-r01`, figure renders `opto-v5-f3-figures-r01` to `r03`. Every kernel embeds the unchanged confirmatory package (`edbd90f1…d583`), the first-extension package (`1ed01c94…a52c`) and the second-extension package (`292ee238…6db5`). Hashes and inputs are in `v5_extension/RUN_REGISTRY_V5.csv`.

**Deviations** (from `v5_extension/protocol/DEVIATIONS_V5.md`). (1) The cohort summary of saved X5 and X6 cell statistics used to choose the Y2 cells was computed on a local machine, against the project rule that all numerical analysis runs in Kaggle; no reported number comes from it. (2) Registration r01 failed as described above. (3) Two production kernels (`y3-mon`, `y5-wc`) were pushed twice with identical source and seeds because a push queue was started twice; no output of the first version was read, the analysis used the second, and the two versions’ outputs could not be compared because the Kaggle command-line interface returns only the latest. (4) The figure kernel was re-rendered twice (r02, r03) with layout changes only; the manuscript uses r03.

**Verification.** `opto-v5-w1-verify-r01` recomputed L1–L5 and their $p$ values from the saved per-history and per-cell outputs with code that does not import the analysis module; for L4 it refitted the GBM arm models with the confirmatory learner and the same seeds and reproduced the monitor streams. All 10 checks agreed with the analysis kernel to a relative tolerance of $10^{-9}$.

**Idealizations and not attempted.** The phase-error monitor S5 assumes that the undelayed field can be time-stamped against the stimulation command; a deployable latency test (for example loopback timing of a stimulus artefact) was not simulated. Pulse controllers and step refinement were not run in the Epileptor. External validation against recordings and reproduction outside the project were not attempted.

### Results S6. Second-extension tables

Tables S21–S25 are generated by `reproducibility/scripts/make_v5_si_tables.py`, which only looks up and rounds values in `V5_RESULTS.json`.

**Table S21. Second extension: heterogeneity within and between regimes and within-regime allocation (Y5).** 12 cohorts per population, 64 test regimes × 16 histories, banks P32 + C32 (WC) or P16 + C16 (Epileptor), 10 s horizon. Covariances are cross-bank (Methods); rule contrasts are duration under the rule minus matched random allocation (negative is better) at $q = 0.25$ and $q = 0.5$; 95% $t$ intervals across cohorts unless stated. The WC TOST is key test L5; the Epileptor TOSTs are descriptive. Source: `V5_RESULTS.json` (`y5.*`).

| Quantity | $q = 0.25$ or value | $q = 0.5$ |
| --- | --- | --- |
| *WC (model s); average benefit 0.550 (0.479, 0.621); within-regime share of benefit variance 6.6%* | | |
| Covariance $(y_0, \tau)$: total | −0.195 (−0.288, −0.102) | |
| within regimes | 0.055 (0.029, 0.081) | |
| between regimes | −0.250 (−0.342, −0.158) | |
| Covariance (learned score, $\tau$): total | 0.165 (0.120, 0.211) | |
| within regimes | −0.005 (−0.019, 0.008) | |
| Within, learned benefit − random | 0.003 (−0.003, 0.009) | 0.004 (−0.006, 0.014) |
| Within, learned severity − random | −0.001 (−0.007, 0.006) | −0.002 (−0.011, 0.007) |
| Within, privileged benefit − random | −0.010 (−0.016, −0.004) | −0.014 (−0.021, −0.007) |
| Between, learned benefit − random | −0.086 (−0.127, −0.045) | −0.114 (−0.147, −0.081) |
| Global, learned benefit − random | −0.052 (−0.071, −0.033) | −0.077 (−0.097, −0.057) |
| TOST, within learned − random, $q = 0.5$ (margin ±0.05) | 90% CI −0.0042, 0.0119 | $p_{\text{TOST}} = 2.8e - 07$ |
| *Epileptor A (s-eq); average benefit 0.075 (0.072, 0.077); within-regime share of benefit variance 84.5%* | | |
| Covariance $(y_0, \tau)$: total | 0.147 (0.142, 0.153) | |
| within regimes | 0.129 (0.126, 0.133) | |
| between regimes | 0.018 (0.014, 0.021) | |
| Covariance (learned score, $\tau$): total | 0.004 (0.002, 0.007) | |
| within regimes | 0.004 (0.001, 0.006) | |
| Within, learned benefit − random | −0.005 (−0.006, −0.004) | −0.003 (−0.005, −0.002) |
| Within, learned severity − random | −0.013 (−0.014, −0.013) | −0.021 (−0.022, −0.020) |
| Within, privileged benefit − random | −0.016 (−0.016, −0.015) | −0.021 (−0.022, −0.020) |
| Between, learned benefit − random | −0.001 (−0.002, 0.000) | −0.001 (−0.002, 0.001) |
| Global, learned benefit − random | −0.005 (−0.007, −0.004) | −0.003 (−0.004, −0.001) |
| TOST, within learned − random, $q = 0.5$ (margin ±0.01) | 90% CI −0.0047, −0.0019 | $p_{\text{TOST}} = 1.7e - 06$ |
| *Epileptor B (s-eq); average benefit 0.562 (0.535, 0.588); within-regime share of benefit variance 81.9%* | | |
| Covariance $(y_0, \tau)$: total | −0.850 (−0.929, −0.772) | |
| within regimes | −0.755 (−0.821, −0.689) | |
| between regimes | −0.095 (−0.122, −0.068) | |
| Covariance (learned score, $\tau$): total | 0.355 (0.337, 0.373) | |
| within regimes | 0.298 (0.279, 0.317) | |

| Quantity | $q = 0.25$ or value | $q = 0.5$ |
|---|---|---|
| Within, learned benefit − random | −0.101 (−0.110, −0.092) | −0.154 (−0.166, −0.142) |
| Within, learned severity − random | 0.135 (0.126, 0.144) | 0.152 (0.141, 0.163) |
| Within, privileged benefit − random | −0.168 (−0.175, −0.162) | −0.253 (−0.264, −0.241) |
| Between, learned benefit − random | −0.055 (−0.064, −0.045) | −0.069 (−0.083, −0.056) |
| Global, learned benefit − random | −0.131 (−0.143, −0.118) | −0.188 (−0.196, −0.180) |
| TOST, within learned − random, $q = 0.5$ (margin ±0.01) | 90% CI −0.1639, −0.1441 | $p_{\mathrm{TOST}} = 1$ |

**Table S22. Second extension: within-regime share (%) of the variance of benefit in each cell of the first extension’s phase, gain and delay sweeps (Y4; descriptive).** Ratio of cohort means of $W(\tau,\tau)$ and $T(\tau,\tau)$; ph$j$ is assigned phase $j\pi/4$, g the gain, d the sensing delay (ms). Four histories per regime, so the shares are biased low by up to a quarter. Source: `V5_RESULTS.json` (`y4.*`), computed from the saved X5 and X6 outputs.

| Model | Cell | % | Cell | % | Cell | % |
|---|---|---|---|---|---|---|
| WC (X5) | ph0 g1.5 d0 | 1.9 | ph0 g3 d0 | 2.1 | ph0 g6 d0 | 2.3 |
| | ph1 g1.5 d0 | 2.6 | ph1 g3 d0 | 1.7 | ph1 g6 d0 | 1.7 |
| | ph2 g1.5 d0 | 2.5 | ph2 g3 d0 | 2.0 | ph2 g6 d0 | 2.5 |
| | ph3 g1.5 d0 | 1.2 | ph3 g3 d0 | 0.3 | ph3 g6 d0 | 0.7 |
| | ph4 g1.5 d0 | 3.8 | ph4 g3 d0 | 3.9 | ph4 g3 d10 | 2.6 |
| | ph4 g3 d15 | 1.6 | ph4 g3 d20 | 2.1 | ph4 g3 d25 | 2.5 |
| | ph4 g3 d30 | 2.6 | ph4 g3 d35 | 2.6 | ph4 g3 d40 | 2.5 |
| | ph4 g3 d45 | 2.2 | ph4 g3 d5 | 1.4 | ph4 g3 d50 | 2.0 |
| | ph4 g6 d0 | 0.4 | ph5 g1.5 d0 | 3.7 | ph5 g3 d0 | 2.0 |
| | ph5 g6 d0 | 2.5 | ph6 g1.5 d0 | 2.1 | ph6 g3 d0 | 2.3 |
| | ph6 g6 d0 | 2.5 | ph7 g1.5 d0 | 2.1 | ph7 g3 d0 | 2.3 |
| | ph7 g6 d0 | 2.4 | | | | |
| Epileptor (X6) | ph0 g1.5 | 48.8 | ph0 g3 | 50.7 | ph0 g6 | 51.9 |
| | ph1 g1.5 | 39.8 | ph1 g3 | 48.9 | ph1 g6 | 51.2 |
| | ph2 g1.5 | 48.2 | ph2 g3 | 47.3 | ph2 g6 | 43.1 |
| | ph3 g1.5 | 49.3 | ph3 g3 | 48.0 | ph3 g6 | 52.3 |
| | ph4 g1.5 | 51.7 | ph4 g3 | 51.0 | ph4 g6 | 49.2 |
| | ph5 g1.5 | 39.0 | ph5 g3 | 42.6 | ph5 g6 | 45.3 |
| | ph6 g1.5 | 46.2 | ph6 g3 | 49.0 | ph6 g6 | 50.0 |
| | ph7 g1.5 | 48.4 | ph7 g3 | 50.9 | ph7 g6 | 51.8 |

**Table S23. Second extension: controller with delivered input fixed by design (Y1).** 10 cohorts, 128 test regimes × 4 histories, P16 + C16, WC model, 1 ms step. Input is delivered model input per stimulated history; average benefit is never minus always stimulating (positive means shorter events); $\beta$ and $\rho$ are the cross-bank severity–benefit slope and disattenuated correlation; $\varphi$ is the delivered phase (circular mean over cohorts, rad) and $R$ its concentration. Means over cohorts with 95% $t$ intervals. The harmonic tests L1 and L2 are in Table 3. Source: `V5_RESULTS.json` (`y1.*`).

| Cell | Input | Average benefit | $\beta$ | $\rho$ | $\varphi$ | $R$ |
|---|---|---|---|---|---|---|
| Pulses, 40, phase $0\pi/4$ | 1.200 | −0.620 (−0.656, −0.585) | 0.294 (0.281, 0.307) | 0.953 | 0.59 | 0.804 |
| Pulses, 40, phase $1\pi/4$ | 1.200 | −0.576 (−0.609, −0.542) | 0.274 (0.261, 0.287) | 0.949 | 0.30 | 0.800 |
| Pulses, 40, phase $2\pi/4$ | 1.200 | −0.512 (−0.540, −0.485) | 0.244 (0.229, 0.259) | 0.938 | −0.03 | 0.752 |

| Cell | Input | Average benefit | $\beta$ | $\rho$ | $\varphi$ | $R$ |
|---|---|---|---|---|---|---|
| Pulses, 40, phase $3\pi/4$ | 1.200 | −0.482 (−0.518, −0.446) | 0.232 (0.217, 0.247) | 0.908 | −1.08 | 0.259 |
| Pulses, 40, phase $4\pi/4$ | 1.200 | −0.630 (−0.669, −0.592) | 0.300 (0.285, 0.315) | 0.934 | −2.94 | 0.460 |
| Pulses, 40, phase $5\pi/4$ | 1.200 | −0.664 (−0.700, −0.628) | 0.313 (0.300, 0.326) | 0.927 | 1.93 | 0.556 |
| Pulses, 40, phase $6\pi/4$ | 1.200 | −0.718 (−0.766, −0.671) | 0.346 (0.334, 0.359) | 0.960 | 1.30 | 0.789 |
| Pulses, 40, phase $7\pi/4$ | 1.200 | −0.673 (−0.708, −0.638) | 0.324 (0.309, 0.339) | 0.962 | 0.93 | 0.810 |
| Pulses, 20, phase $0\pi/4$ | 0.600 | −0.325 (−0.350, −0.300) | 0.162 (0.146, 0.179) | 0.884 | 0.59 | 0.804 |
| Pulses, 20, phase $1\pi/4$ | 0.600 | −0.301 (−0.328, −0.274) | 0.151 (0.136, 0.166) | 0.873 | 0.30 | 0.799 |
| Pulses, 20, phase $2\pi/4$ | 0.600 | −0.280 (−0.300, −0.261) | 0.141 (0.127, 0.155) | 0.876 | −0.04 | 0.738 |
| Pulses, 20, phase $3\pi/4$ | 0.600 | −0.273 (−0.299, −0.247) | 0.137 (0.123, 0.152) | 0.805 | −1.20 | 0.256 |
| Pulses, 20, phase $4\pi/4$ | 0.600 | −0.331 (−0.359, −0.302) | 0.166 (0.152, 0.181) | 0.876 | −2.94 | 0.464 |
| Pulses, 20, phase $5\pi/4$ | 0.600 | −0.353 (−0.382, −0.325) | 0.174 (0.160, 0.187) | 0.833 | 1.94 | 0.562 |
| Pulses, 20, phase $6\pi/4$ | 0.600 | −0.371 (−0.399, −0.344) | 0.186 (0.172, 0.200) | 0.900 | 1.30 | 0.790 |
| Pulses, 20, phase $7\pi/4$ | 0.600 | −0.350 (−0.375, −0.325) | 0.174 (0.161, 0.186) | 0.887 | 0.93 | 0.812 |
| Pulses, 40, phase $4\pi/4$, delay 10 ms | 1.200 | −0.518 (−0.549, −0.488) | 0.247 (0.234, 0.261) | 0.922 | 0.02 | 0.727 |
| Pulses, 40, phase $4\pi/4$, delay 25 ms | 1.200 | −0.625 (−0.664, −0.586) | 0.302 (0.287, 0.316) | 0.947 | 0.65 | 0.743 |
| Pulses, 40, phase $4\pi/4$, delay 50 ms | 1.200 | −0.581 (−0.614, −0.548) | 0.273 (0.258, 0.288) | 0.925 | 0.89 | 0.387 |
| Amplitude controller (confirmatory) | 1.167 | 0.552 (0.492, 0.613) | −0.042 (−0.071, −0.013) | −0.143 | 2.57 | 0.836 |
| Range over 8 phases, 40 pulses | | 0.236 (0.216, 0.257) | 0.115 (0.107, 0.123) | | | |
| Range over 8 phases, 20 pulses | | 0.107 (0.095, 0.120) | 0.053 (0.049, 0.058) | | | |
| Pulses, 10 ms delay − none | | 0.112 (0.095, 0.129) | | | | |
| Pulses, 25 ms delay − none | | 0.005 (−0.004, 0.015) | | | | |
| Pulses, 50 ms delay − none | | 0.049 (0.035, 0.063) | | | | |
| Delay cells predicted from phase cells: MAE | | 0.034 (0.028, 0.041) | | | | |
| Constant prediction: MAE | | 0.058 (0.047, 0.069) | | | | |

**Table S24. Second extension: sequential CUSUM monitors after a sensing delay (Y3; WC, 10 cohorts, 500 streams per cohort and scenario).** FA: fraction of nominal streams with an alarm within 1000 events (target 0.05). Lost: benefit forgone per nominal stream if stimulation were suspended at a false alarm (model s). Detection: fraction of streams alarming within 500 events after the change / median delay in events among streams detected within 2000. Harm: cumulative excess duration over 2000 post-change events without monitoring → with all stimulation suspended at the alarm (model s per stream). Means over cohorts; 95% intervals are in `y3_sequential.csv` and `V5_RESULTS.json`. S5 assumes the undelayed field can be time-stamped. Source: `V5_RESULTS.json` (`y3.*`).

| Monitor | FA | Lost | Abrupt 10 ms | Abrupt 25 ms | Gradual | Harm, 10 ms | Harm, 25 ms |
|---|---|---|---|---|---|---|---|
| *Treated fraction $q = 0.25$: benefit per nominal stream 188.6 model s* | | | | | | | |
| S1 novelty | 0.246 | 25.7 | 0.12 / 895 | 0.12 / 789 | 0.12 / 809 | 443 → 334 | 727 → 550 |
| S2 feature distance | 0.241 | 25.2 | 0.12 / 806 | 0.11 / 866 | 0.11 / 843 | 443 → 332 | 727 → 557 |
| S3 input 250 ms | 0.160 | 15.1 | 0.09 / 856 | 0.97 / 12 | 0.64 / 490 | 443 → 381 | 727 → 5 |
| S4 treated residual | 0.185 | 18.1 | 0.31 / 682 | 0.74 / 328 | 0.29 / 700 | 443 → 234 | 727 → 131 |
| S5 phase error (idealized) | 0.169 | 17.2 | 0.96 / 7 | 0.97 / 6 | 0.97 / 22 | 443 → 2 | 727 → 3 |
| *Treated fraction $q = 0.5$: benefit per nominal stream 339.6 model s* | | | | | | | |
| S1 novelty | 0.246 | 43.7 | 0.12 / 895 | 0.12 / 789 | 0.12 / 809 | 735 → 563 | 1279 → 973 |
| S2 feature distance | 0.241 | 42.8 | 0.12 / 806 | 0.11 / 866 | 0.11 / 843 | 735 → 557 | 1279 → 983 |
| S3 input 250 ms | 0.114 | 17.9 | 0.03 / 952 | 0.98 / 6 | 0.80 / 453 | 735 → 688 | 1279 → 5 |
| S4 treated residual | 0.073 | 12.9 | 0.34 / 687 | 0.74 / 327 | 0.36 / 708 | 735 → 405 | 1279 → 267 |
| S5 phase error (idealized) | 0.121 | 21.8 | 0.97 / 4 | 0.97 / 3 | 0.97 / 12 | 735 → 2 | 1279 → 3 |
| *Treated fraction $q = 1$: benefit per nominal stream 558.3 model s* | | | | | | | |
| S1 novelty | 0.246 | 78.4 | 0.12 / 895 | 0.12 / 789 | 0.12 / 809 | 1338 → 1011 | 2450 → 1841 |
| S2 feature distance | 0.241 | 75.7 | 0.12 / 806 | 0.11 / 866 | 0.11 / 843 | 1338 → 1014 | 2450 → 1868 |
| S3 input 250 ms | 0.100 | 28.7 | 0.03 / 918 | 0.99 / 3 | 0.92 / 430 | 1338 → 1241 | 2450 → 6 |

| Monitor | FA | Lost | Abrupt 10 ms | Abrupt 25 ms | Gradual | Harm, 10 ms | Harm, 25 ms |
|---|---|---|---|---|---|---|---|
| S4 treated residual | 0.045 | 11.5 | 0.31 / 682 | 0.91 / 155 | 0.38 / 605 | 1338 → 793 | 2450 → 255 |
| S5 phase error (idealized) | 0.137 | 41.3 | 0.97 / 2 | 0.96 / 1 | 0.97 / 6 | 1338 → 2 | 2450 → 3 |

**Table S25. Second extension: average benefit of the mechanism cells on a coupled step ladder (Y2; WC, 12 cohorts, 128 regimes × 4 histories, P16 + C16).** Columns give the step in ms (1 to 1/16); means over cohorts. Last columns: 1 ms minus 1/16 ms (95% $t$ interval) and the coarsest step whose 95% interval of the difference from 1/16 ms lies within ±0.05 model s (1/16 means only the finest level). Agreement with 1/16 ms does not show that 1/16 ms is converged. Eligibility agreed across levels for 81.8% of histories. Source: `V5_RESULTS.json` (`y2.*`).

| Cell | 1 | 1/2 | 1/4 | 1/8 | 1/16 | 1 − 1/16 | Converged |
|---|---|---|---|---|---|---|---|
| Amplitude, phase $3\pi/4$, gain 6 | 1.055 | 1.341 | 1.405 | 1.430 | 1.431 | −0.376 (−0.446, −0.306) | 1/8 |
| Amplitude, confirmatory | 0.535 | 0.649 | 0.653 | 0.651 | 0.657 | −0.122 (−0.183, −0.060) | 1/4 |
| Amplitude, phase $7\pi/4$ | −1.050 | −0.723 | −0.580 | −0.490 | −0.468 | −0.583 (−0.640, −0.525) | 1/16 |
| Amplitude, delay 10 ms | −0.589 | −0.400 | −0.326 | −0.295 | −0.274 | −0.315 (−0.382, −0.247) | 1/8 |
| Amplitude, delay 25 ms | −1.051 | −0.707 | −0.562 | −0.453 | −0.434 | −0.617 (−0.672, −0.562) | 1/16 |
| Amplitude, delay 50 ms | −0.846 | −0.524 | −0.399 | −0.306 | −0.298 | −0.549 (−0.600, −0.497) | 1/8 |
| Pulses, phase $\pi$ | −0.553 | −0.394 | −0.334 | −0.290 | −0.270 | −0.284 (−0.326, −0.241) | 1/8 |
| Pulses, phase 0 | −0.549 | −0.369 | −0.316 | −0.268 | −0.253 | −0.296 (−0.355, −0.237) | 1/16 |
| Pulses, $\pi$, delay 25 ms | −0.559 | −0.379 | −0.313 | −0.269 | −0.258 | −0.301 (−0.345, −0.257) | 1/8 |
| Untreated duration (all cells) | 8.308 | 8.866 | 9.048 | 9.184 | 9.215 | −0.907 (−0.970, −0.843) | 1/16 |
| Amplitude, 25 ms delay − none | −1.586 | −1.356 | −1.215 | −1.104 | −1.091 | | |
| Amplitude, 50 − 25 ms delay | 0.204 | 0.183 | 0.163 | 0.147 | 0.136 | | |
| Amplitude, $3\pi/4$ g6 − $7\pi/4$ g3 | 2.105 | 2.064 | 1.985 | 1.920 | 1.899 | | |
| Pulses, $\pi$ − 0 | −0.005 | −0.025 | −0.019 | −0.022 | −0.017 | | |
| Pulses, 25 ms delay − none | −0.005 | 0.016 | 0.021 | 0.021 | 0.012 | | |
